# CellProtocolBench: Benchmarking Language Models for Cell Culture Protocol Understanding, Generation, and Faithful Parsing

**DOI:** 10.64898/2026.11.28.769931

**Authors:** Jiangbin Zheng, Xinyan Xu, Haiming Tang, Xunan Li, Chong Wu, Zhangyang Gao, Shuo Huang, Lehan He, Hongbin Liu, Dong Yi

**Affiliations:** Center for Artificial Intelligence and Robotics, Hong Kong Institute of Science and Innovation, Chinese Academy of Sciences, Hong Kong, China; Zhejiang University, Hangzhou, China; City University of Hong Kong, Hong Kong, China; Shanghai Artificial Intelligence Laboratory, Shanghai, China

## Abstract

Laboratory protocol evaluation must distinguish task performance from faithful conversion of a complete procedure into structured instructions. We introduce CellProtocolBench, an expert-reviewed benchmark linking 74 adherent-cell standard operating procedures (SOPs) to 1,406 understanding and generation tasks and whole-protocol parsing references. Two tracks share source identities but preserve distinct information conditions: Track U evaluates protocol understanding and generation, whereas Track P evaluates source-conditioned structural fidelity. We compare nine model configurations from seven families under no retrieval, internal retrieval from 61 development SOPs, and external retrieval from 9,954 biological protocol records. On the 13-source held-out cohort, retrieval effects depend on the model, task and metric: internal context increases generation step recall for several configurations, while external context can improve error detection without improving procedural coverage. Random-context and source-provided controls distinguish reference relevance from information availability. Parsing results reveal a substantial gap between source interpretation and reliable canonical mapping. Complementary source-only and structural evaluations reveal discrepancies that interface validity alone cannot capture. Bounded recovery studies measure repairability separately from fixed-budget model performance. CellProtocolBench provides source-linked data, reproducible comparisons and diagnostic analyses for evaluating procedural language models. *Code:* https://github.com/CAIR-HKISI/CellProtocolBench.

## 1 Introduction

Cell culture depends on procedures that coordinate materials, actions and observations across time. A single SOP may specify thawing, medium preparation, routine observation, passaging, counting and cryopreservation, together with conditional triggers and quantities. Much of this knowledge is expressed in human-readable text. Clear procedural records are an important component of reproducible research [1, 2]. Language models offer a flexible way to query those records and translate them into structured workflows; assessing that capability requires measurements of both task performance and source fidelity.

Two distinct failures motivate this benchmark. A model can recognize a reagent or restore a local step order while failing to generate a complete workflow from a goal. Conversely, a model given the complete workflow can produce valid JSON that omits an operation, changes a quantity, or attaches a condition to the wrong action. Short factual questions and exact structured-output checks therefore measure complementary aspects of procedural competence.

We organize CellProtocolBench around a shared source corpus and two evaluation tracks (Figure 1). **Track U, protocol understanding and generation**, measures what a model can infer or reconstruct from task-visible information. Its tasks are Protocol Question Answering (**PQA**), Step Ordering (**ORD**), Error Detection (**ERR**), Protocol Generation (**GEN**), explanation-conditioned Error Detection (**REA-ERR**) and explanation-conditioned Protocol Generation (**REA-GEN**). **REA** denotes the explanation-conditioned setting. **Track P, faithful protocol parsing**, measures preservation of a full, visible SOP during structured conversion. In Track U, GEN hides the complete target SOP; in Track P, the source SOP is an input. Shared source identities connect the tracks without conflating these information conditions.

**Figure 1:**
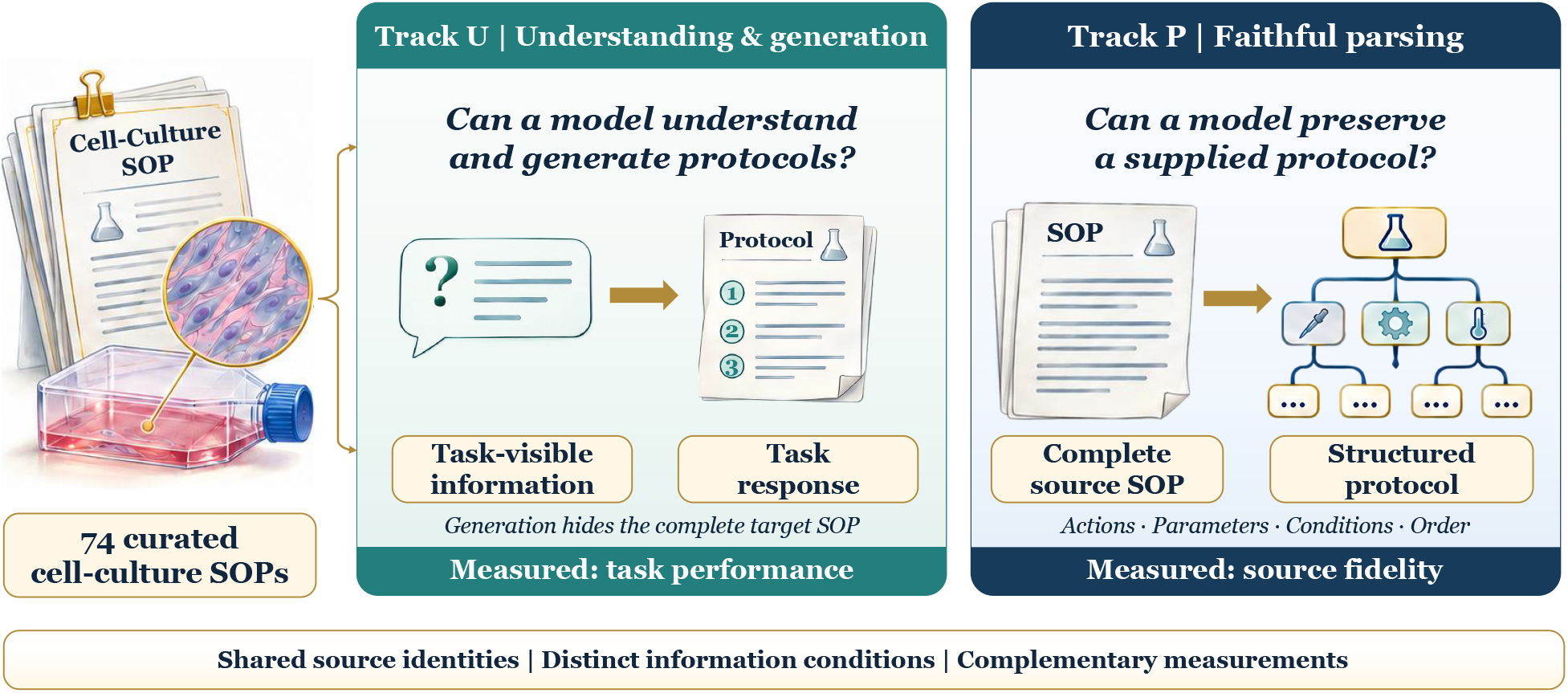
Research questions and evaluation targets. Track U measures task performance from task-visible inputs, whereas Track P measures preservation of a supplied SOP. The shared corpus links the evaluations; it is not an inference input to goal-conditioned GEN. Dataset construction, retrieval internals and parser stages are detailed separately in Figures 2, 3 and 4.

Retrieval adds a practical question: which procedural references help? Closely related internal SOPs provide domain-specific patterns, while a broader external library supplies more diverse material. A retrieved operation, concentration or timing can nevertheless be inappropriate for the target protocol. Corpus size and retrieval similarity must therefore be evaluated against task outcomes. We compare internal, external and no-retrieval conditions and use context controls to examine how reference availability changes performance.

Our design builds on BioProBench’s protocol tasks [3] and ProtoAct’s staged parsing framework [4]. It connects curated source records, derived task instances, expert-reviewed structured references and evaluation outputs. The modular parser makes semantic interpretation, source-grounded revision and canonical mapping separately observable. Explicit failure accounting further distinguishes fixed-budget performance from subsequent repairability.

Our contributions are threefold. **First**, we provide an expert-reviewed, source-linked benchmark of 74 adherent-cell SOPs, 1,406 derived tasks and whole-protocol structural references. **Second**, we establish complementary evaluation tracks with explicit input conditions, multiple fidelity dimensions and a common nine-configuration model panel. **Third**, we provide internal/external retrieval comparisons, information-availability controls and bounded recovery analyses that distinguish procedural competence from context access and interface compliance.

## 2 Related Work and Positioning

### Protocol understanding and generation

BioProBench supplies the PQA, ORD, ERR, GEN and REA task framing and motivates evaluating multiple aspects of protocol competence [3]. CellProtocolBench adopts this task taxonomy for a curated cell-culture corpus, preserves source-level lineage across tasks, and reports explanation-conditioned settings separately.

### Protocol parsing and checking

ProtoAct motivates staged protocol interpretation, checking and mapping into an action schema [4]. Our parsing baseline uses these ideas to isolate source retention, revision effects and mapping validity. We retain the distinction between monitoring conditions and actions and evaluate canonical mapping as a separate representational interface.

### Retrieval and evaluation

Retrieval-augmented generation introduces references at inference time [5]. Our retrieval baseline combines semantic and lexical ranking with deterministic task routing. Lexical generation metrics and semantic similarity measures provide complementary diagnostics, but their scores are not certificates of biological correctness [6, 7, 8, 9, 10]. Model-based judges offer another view of source fidelity, with bias and calibration limitations that require disclosure [11]. Dataset documentation and behavioral evaluation motivate our separation of annotation provenance, task information and outcome definitions [12, 13].

### Biological planning and scientific assistants

BioPlanner evaluates reconstruction of protocol pseudocode from high-level descriptions and admissible functions, while LAB-Bench covers practical biology research capabilities beyond protocol execution [14, 15]. Our two-track design distinguishes goal-conditioned generation from preserving a fully visible SOP. These tasks share a domain but impose different information requirements. Coscientist and ChemCrow demonstrate tool-augmented chemical research in different experimental settings [16, 17]. These studies complement our focus on evaluating procedural language models.

### Retrieval, attribution and self-revision

Dense passage retrieval, sentence embeddings and heterogeneous retrieval evaluation provide complementary precedents for selecting external evidence [18, 19, 20]. RAGAs separates evaluation concerns within retrieval-augmented systems, and ALCE studies generation with citations [21, 22]. These studies motivate distinguishing reference retrieval from faithful use of retrieved evidence. Self-RAG makes retrieval and reflection adaptive, whereas our controlled comparisons use a fixed retrieval policy [23]. Self-Refine and Reflexion study feedback-driven improvement; our parser revision is a bounded, source-conditioned baseline rather than a new general self-correction algorithm [24, 25].

## 3 Dataset and Reference-Library Construction

### 3.1 Source records and curation

CellProtocolBench comprises 74 curated adherent-cell SOPs organized as source records. Each record contains cell identity, provenance and procedural content across the applicable workflow phases. The benchmark sources, derived task labels and structured reference annotations were reviewed by domain experts. LLM-assisted drafting and cross-model checking support construction; expert review establishes the released reference annotations.

Figure 2 summarizes the construction process. Appendix H reproduces the HEK-293 source record, including culture conditions, recovery, observation, medium changes, passaging, counting and freezing. The record preserves source-specific qualifications and unspecified fields, illustrating how the representation retains both procedural content and its boundaries.

**Figure 2:**
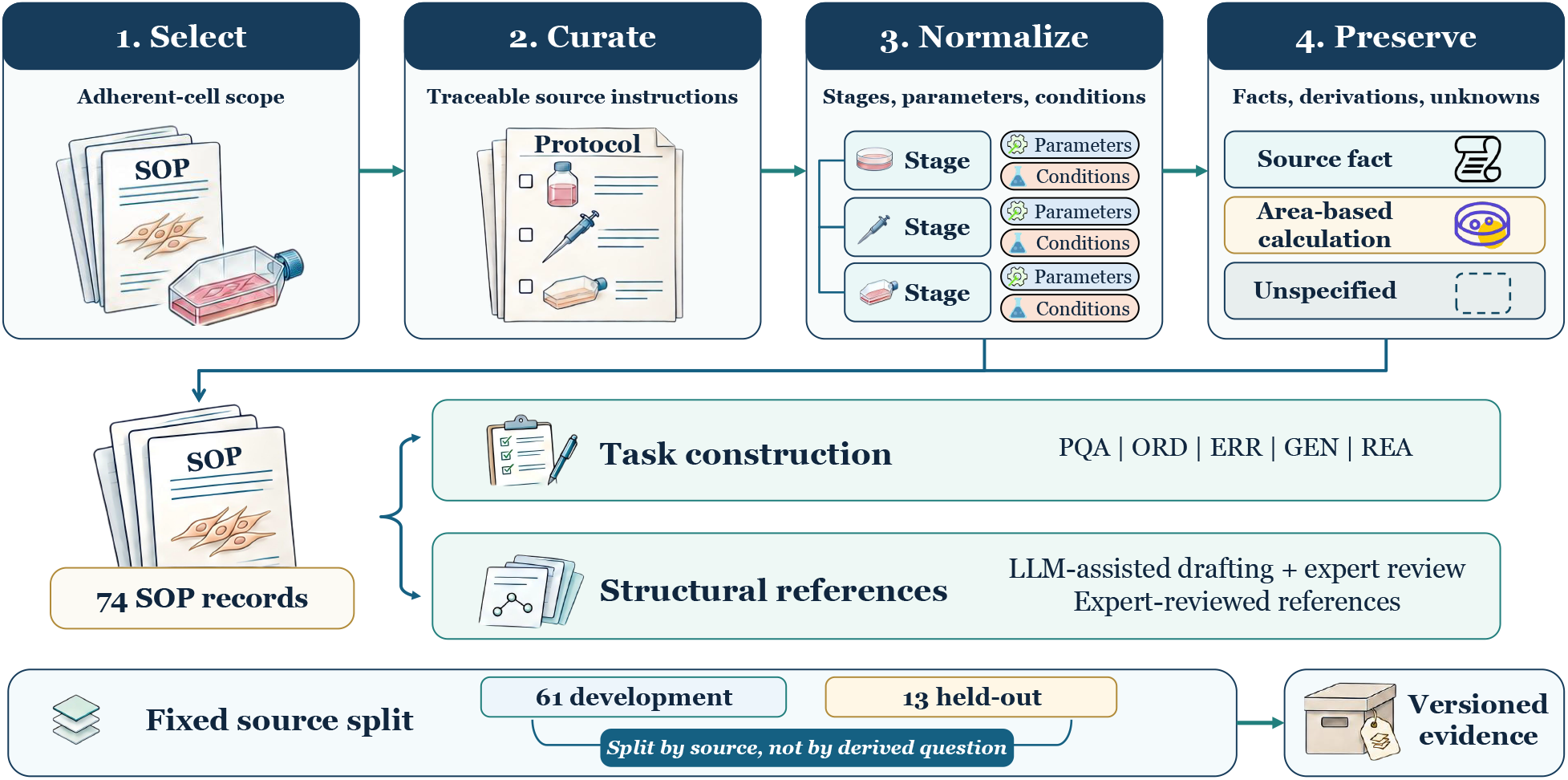
Dataset construction and provenance. Traceable sources and normalization precede task and structural-reference construction. Direct facts, calculated quantities and unspecified fields retain distinct status. The benchmark data and references undergo expert review.

#### 3.1.1 Construction principles for adherent-cell SOPs

The collection prioritizes procedural quality, traceability and representative culture requirements. Adherent cells provide a coherent domain: culture maintenance, medium exchange, dissociation and reseeding share a recognizable workflow while retaining cell-specific conditions. The retained set contains 74 SOPs; selection covers different tissue origins and culture requirements without imposing a balanced biological taxonomy.

Source collection prioritizes supplier and repository instructions, including ATCC, DSMZ, ECACC, JCRB, PromoCell and Lonza. Source links and source-specific medium, serum, temperature, carbon dioxide, dissociation, timing, density and centrifugation information are retained. Laboratory conventions are distinguished from source facts. Missing quantities remain unspecified, and intervals or conditional instructions remain intervals or conditions rather than being replaced with invented fixed values.

Procedural content is organized into applicable stages: recovery, routine culture and observation, medium exchange, passaging and dissociation, counting and reseeding, and cryopreservation. Each stage records the available reagents, quantities, durations, conditions, endpoints and triggers. When an area-normalized quantity is converted to a T75 equivalent, the derived quantity is explicitly distinguished from a direct source statement. This preserves the difference among stated facts, transparent calculations and unresolved omissions.

Stable identities, source links and derivation records make the collection auditable and reusable, following established data-documentation principles [26, 27]. Source curation and annotation review establish the benchmark’s reference content.

### 3.2 Source-linked representations

Each SOP has a stable source identifier and identified text blocks. Derived task items retain source and family identifiers. Parsing outputs connect their statements to source blocks and quotations. This lineage supports audits of which source supplied a task, which evidence supports a parsed operation and which records belong to the same resampling unit.

We distinguish three objects: **TextSOP**, the human-readable source; a **semantic parse**, containing ordered subtasks and monitoring conditions with source references; and **JsonSOP**, the canonical structured representation used for scoring. Generated subtasks are intermediate interpretations, not independent evidence. Evidence comes from the linked source text. Canonical action names define the evaluation vocabulary.

### 3.3 Split and task construction

The fixed source-family split contains 61 development SOPs and 13 held-out SOPs. Development sources supply the internal retrieval pool; no model fine-tuning is performed. The held-out parsing cohort contains 12 detected source families. Tasks, explanation variants and initial/refined outputs derived from one SOP remain linked to that source for analysis.

Following the task organization of BioProBench [3], source-anchored construction produces 1,406 records: 1,159 development and 247 held-out instances. The held-out set contains 39 PQA, 26 ORD, 78 ERR, 13 GEN, 78 REA-ERR and 13 REA-GEN instances. LLM-assisted construction, cross-model review, deterministic structural checks and expert review establish the task references. Section 5.1 and Figure 6 define their inputs and scored targets.

Identifier, URL and lexical near-duplicate screening exclude identifiable target/reference overlap, addressing a known evaluation-quality concern [28]. The original source split is retained across all derived experiments. Appendix A describes data provenance and experimental reproducibility; Appendix E reports source-length statistics and per-source diagnostics.

### 3.4 Internal and external reference collections

The internal collection comprises the 61 development SOPs. The external library contains 9,954 screened records from BioProBench-related protocol material [3]: 9,029 upstream hierarchical protocol texts and 925 independent protocol-body records. These records span biological domains and procedural granularities. They supply broader procedural context rather than 9,954 complete cell-culture workflows. Internal and external references are evaluated as separate conditions.

## 4 Methods: Source-Linked Inference Baselines

The two evaluation tracks share retrieval infrastructure but expose different source information to the generator. The following baselines make query construction, source interpretation, revision and canonicalization separately observable.

### 4.1 Shared retrieval mechanism and query construction

Both tracks use a local hybrid retriever combining semantic and lexical rankings. The semantic encoder, sentence-transformers/all-mpnet-base-v2, maps text to normalized 768-dimensional embeddings [19, 29, 30]. It is a retrieval encoder, distinct from the generative LLM being evaluated. The implementation retains the checkpoint’s default maximum of 384 wordpieces; longer encoder inputs are truncated [30]. Thus, supplying a complete SOP to the query constructor does not imply that every token enters its dense representation. Lexical ranking supplies a complementary text-matching signal.

Weighted reciprocal-rank fusion combines the two rankings [31]. For a candidate excerpt d, the score is 0.7/(60 + r*_dense_*(d)) + 0.3/(60 + r*_lexical_*(d)), where each rank is one-based. Figure 3 shows the query paths. Track U constructs queries only from task-visible fields, excluding hidden answers and the complete GEN target. Track P constructs queries from the title and complete SOP, which are valid parser inputs.

**Figure 3:**
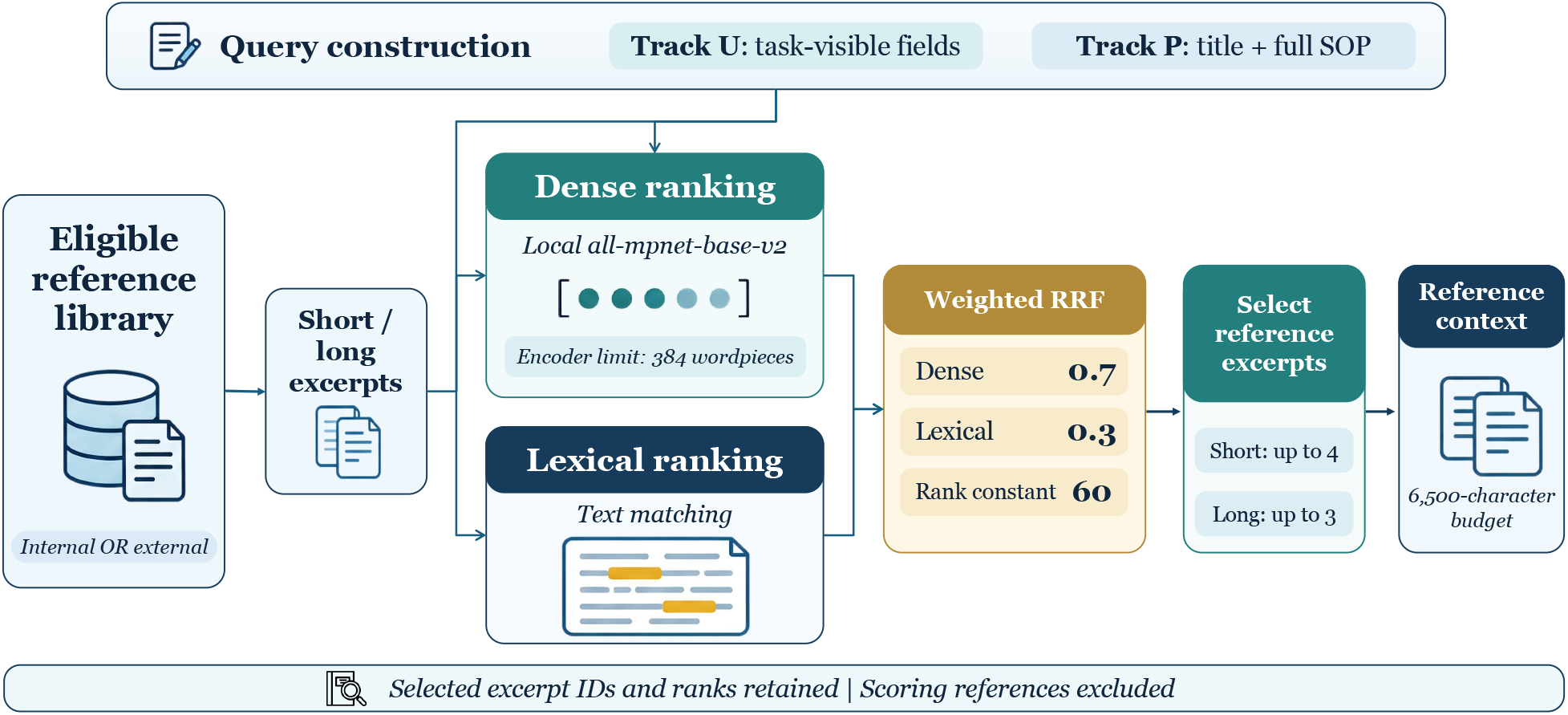
Shared retrieval mechanism. Eligible excerpts receive dense and lexical rankings before weighted reciprocal-rank fusion. Task-specific top-k selection and the reference-text budget bound the supplied context. Track-specific queries and scoring references remain distinct.

Routing is fixed by task type: PQA, ERR and REA-ERR use the short strategy with up to four excerpts; ORD, GEN, REA-GEN and parsing use the long strategy with up to three excerpts. The configured reference-text budget is 6,500 characters. Selected hit identities, ranks and provenance are retained. Appendix A describes the experimental records supporting reproducibility.

The comparisons use the same retrieval mechanism and context budgets. Changing the collection changes domain, provenance, style and scale together; the experiment measures collection choice rather than isolated corpus size. Evidence that models use context unevenly [32] motivates the context controls in Section 6.4.1.

### 4.2 Track U: task-conditioned retrieval and generation

Track U instantiates the shared retrieval mechanism in Figure 3 with task-visible queries. For a task input x, fixed routing chooses a short or long retrieval strategy. A hybrid retriever selects context from the internal or external collection; the generator then answers using x and the selected excerpts. The no-retrieval condition uses the same task input and output contract with the reference context omitted. This design adapts the retrieval-supported protocol reasoning motivation of ProAgent [3] into a controlled routing–retrieval–generation baseline.

The information boundary depends on the task. Local questions and error-detection instances expose only their supplied procedural context. Ordering exposes the supplied shuffled steps. GEN and REA-GEN expose a goal and scope while withholding the target SOP. Retrieved text can support terminology and procedural patterns, but it does not become a target answer or a scoring reference. The deterministic router is a reproducible configuration choice, not an additional trained component.

### 4.3 Track P: source-linked interpretation, checking and canonical mapping

Figure 4 decomposes whole-SOP parsing into three observable stages. We adapt ProtoAct’s checking and canonical action-schema conventions [4] to source-linked benchmark evaluation. The factual target is the visible SOP. Each candidate retains source-block identities and quotations, allowing its interpretation to be inspected independently of its canonical representation.

**Figure 4:**
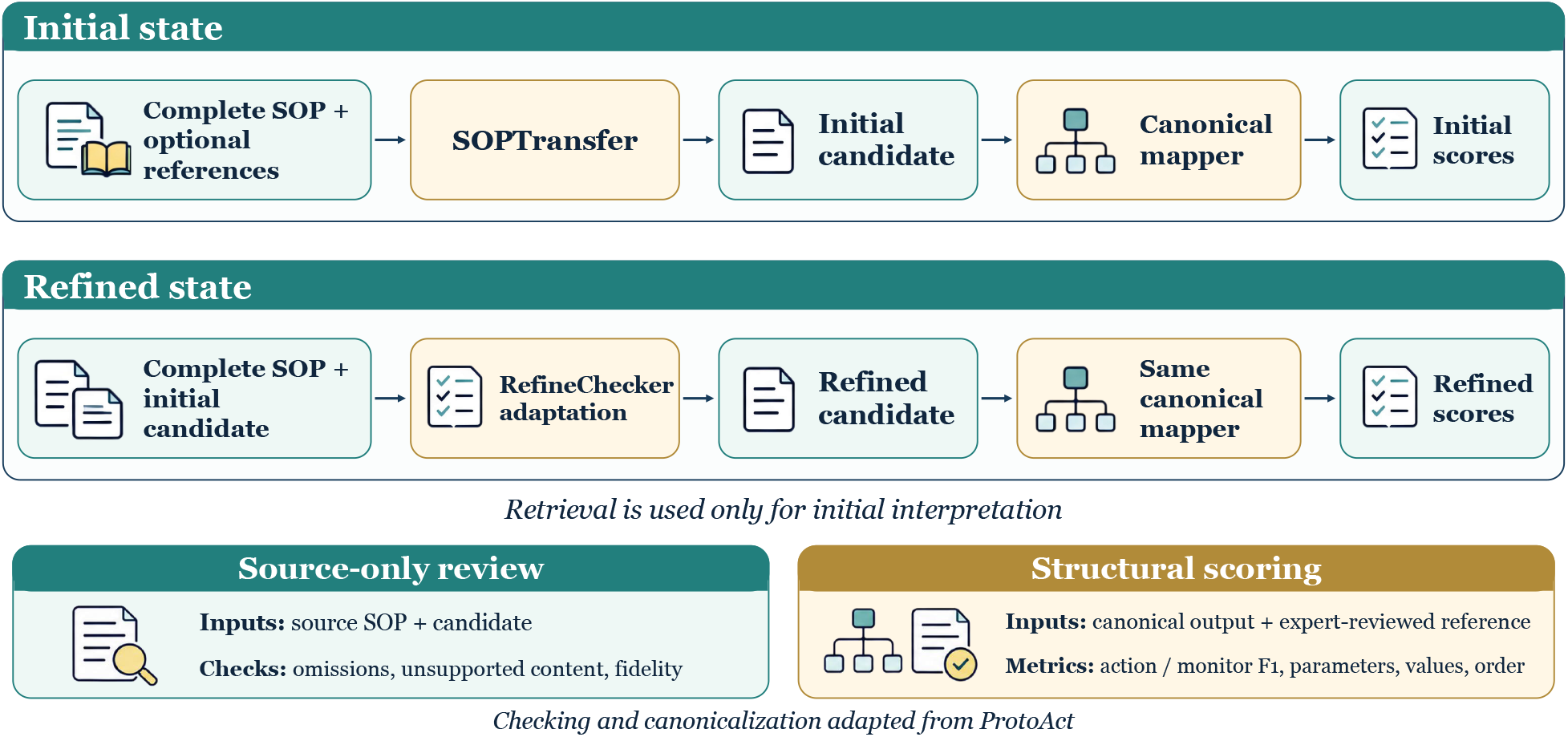
Faithful parsing and complementary evaluation. Checking and schema conventions adapt ProtoAct [4]. Initial and refined candidates independently enter mapping and evaluation. Source-only review and structural scoring use different evidence inputs.

#### 4.3.1 SOPTransfer: semantic interpretation

The interpreter receives the complete TextSOP and, in retrieval conditions, reference excerpts. It emits an initial semantic candidate containing ordered subtasks and monitoring conditions, together with source evidence. The instruction preserves stated actions, parameter values, ranges and conditions. Reference excerpts support interpretation and organization; target-specific assertions remain grounded in the source SOP.

#### 4.3.2 RefineChecker adaptation: source-grounded revision

Following RefineChecker [4], a bounded revision step receives the original SOP and initial candidate and checks action omissions, parameters, ordering and granularity. It returns a complete refined candidate. Retrieval is confined to initial interpretation; revision does not receive a fresh retrieval call. The benchmark retains both candidate states and measures the effect of revision rather than assuming a gain.

#### 4.3.3 ActSchema adaptation: canonical mapping

Following ActSchema [4], the mapper converts each semantic candidate into a canonical JsonSOP with fixed action and monitoring labels and parameter-field conventions. Validation checks operation identities, order, exact source-linked parameter values and multiplicities. Initial and refined candidates are mapped independently and retain separate scores and denominators. Canonical labels define a device-neutral vocabulary for structured protocol evaluation.

The failure-conditioned constrained mapper in Section 6.4.4 is evaluated separately. It changes how parameter values are transferred into the canonical representation and therefore does not replace the fixed-budget mapping baseline.

#### 4.3.4 Worked source-to-structure example

Figure 5 illustrates an A549 parsing example from source block b2 to its semantic subtask and canonical mapping. The source specifies pre-equilibration in an incubator for at least 15 min. The semantic candidate retains time: atleast15min and location:incubator; mapping assigns put_into_incubator while preserving those values and the supporting quote. This example illustrates source-linked conversion using an actual model prediction.

**Figure 5:**
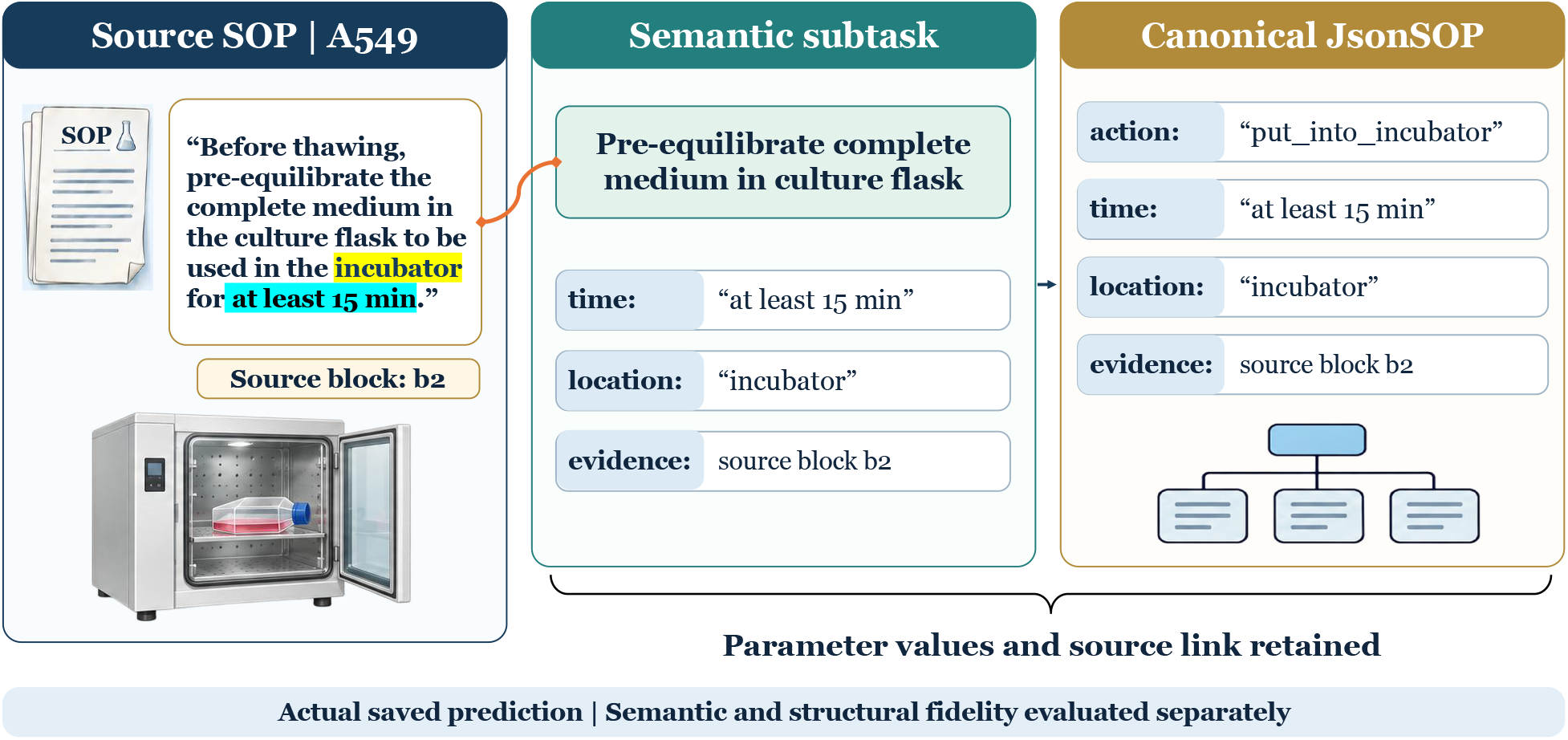
A source-linked parsing example. An actual A549 model prediction retains source evidence (block b2) and time and location values through interpretation and mapping.

**Figure 6:**
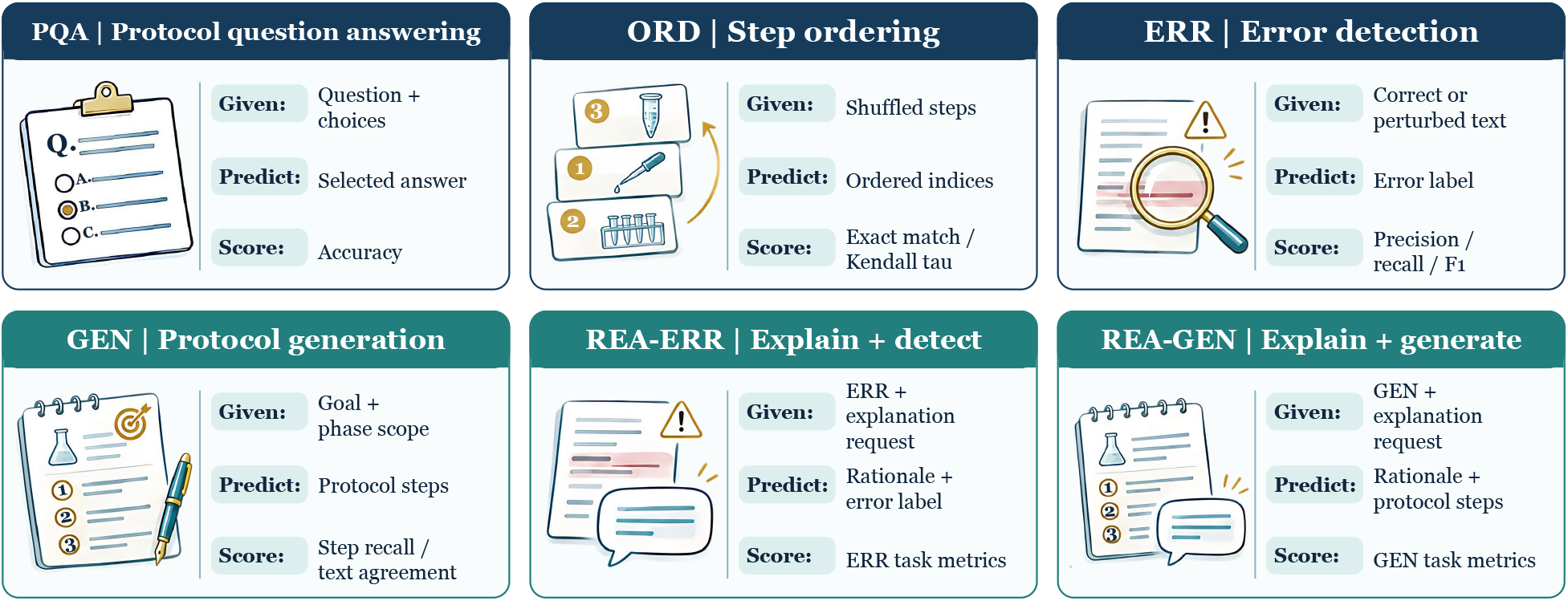
Six understanding and generation task settings. Each card specifies the visible input, predicted output and measured target. REA-ERR and REA-GEN add explanation prompting while retaining the underlying task metrics. Task families are adapted from BioProBench [3].

## 5 Evaluation Framework

### 5.1 Track U: task definitions and information conditions

Following the task taxonomy of BioProBench [3], PQA measures selection of a source-derived factual answer. ORD evaluates recovery of a supplied shuffled sequence. ERR measures detection of deliberately altered versus correct procedural content. GEN requests a protocol or phase from a goal and scope while hiding the complete reference SOP. REA-ERR and REA-GEN add an explanation requirement to the respective tasks; they are not interventions on provider-internal reasoning budgets.

Figure 6 relates each task to its visible input and scored target. These tasks operate at different granularities. PQA and many ERR instances concern local facts or actions; ORD concerns relationships among supplied steps; GEN concerns coverage of a requested procedural scope. Their combination is broader than local question answering, but does not establish a complete measure of global biological reasoning. The benchmark reports these outcomes separately rather than collapsing them into a single leaderboard number.

Explanation-conditioned variants are related to the broader practice of prompting models for intermediate reasoning [33]. We score the resulting task outputs rather than treating an explanation as evidence of faithful internal reasoning or adopting the original chain-of-thought experimental protocol.

Track U reports all-item accuracy for PQA and ordering, valid-parse error-class precision/recall/F1 for ERR, and generation metrics including text overlap, keyword overlap and step coverage. Main generation tables use all-item step recall, assigning invalid answers zero. Explanation-conditioned detection F1 measures detection under that prompt, not explanation consistency. Full metric tables and denominators accompany the primary results.

Metric definitions and denominator conventions are given in Appendix C; complete numerical companions appear in Appendix J.

### 5.2 Track P: complementary fidelity measurements

Track P uses two evaluations. A source-only judge compares the candidate against the source without access to the structural reference. Structural scoring compares canonical outputs against an expert-reviewed reference, separately measuring action and monitor labels, parameter fields, matched values and order. For matched labels, F1 is 2TP/(2TP+FP+FN). Parameter-field agreement is not value correctness, and matched-value BLEU is not validation of an experimental setting.

All-item action F1 includes a zero for an unavailable mapping. Parameter, order and judge means use valid outputs with explicit denominators. This difference matters when comparing fixed-budget and recovered results. It also prevents a high valid-only score on a small successful subset from being mistaken for reliable end-to-end performance.

Reference overlap and factual faithfulness are different measurement targets, as documented in abstractive summarization [34]. The analogy motivates reporting parameter and unsupported-content limitations rather than interpreting a lexical score as laboratory correctness. G-Eval and LLM-as-a-judge research further motivate explicit evaluator prompts and calibration checks [35, 11]. They do not validate the present judge automatically.

### 5.3 Statistical units, controls and budget accounting

Paired family-cluster resampling accounts for shared source families. The primary Parsing contrast is initial external-minus-baseline all-item action F1, with 2,000 bootstrap replicates and seed 42. For ERR, bootstrap intervals are computed for item accuracy rather than F1. Supplemental comparisons are descriptive and not multiplicity-adjusted.

Three controls probe the interpretation of retrieval gains. Random external references approximately match the excerpt lengths and counts of retrieved references. Category-purged internal retrieval removes the target’s source category and related families from the original development pool while keeping the original 13 test SOPs. Source-provided generation exposes the complete target SOP, changing the task to reconstruction. None is a substitute for a full leave-category-out evaluation.

Finally, an error-informed recovery study reopens only failed mapping/judge outputs under the same validators. It uses additional feedback and an unequal request budget, while leaving parser generations and previously successful outputs unchanged. Its purpose is to measure repairability and restore score coverage, not to produce an unbiased first-attempt model ranking.

Paired resampling and appropriate significance tests require attention to the evaluation unit and the statistic being compared [36, 37]. Our source-family resampling reflects dependence among derived tasks; confidence intervals for accuracy are not reused as intervals for F1. Diagnostic perturbations also follow the broader principle of behavioral testing beyond aggregate accuracy [38]. The implemented perturbation results remain narrower than a complete behavioral validation suite.

## 6 Experiments: Main Results, Ablations and Diagnostic Analyses

The experiments address four connected questions: how performance varies across understanding/generation tasks; whether a complete visible SOP is preserved in structured form; how retrieval and checking change these outcomes; and which interface failures can be recovered without regenerating the interpreted procedure. The two held-out main comparisons precede all diagnostic interventions. Full-collection coverage is reported last because it includes development sources.

### 6.1 Shared experimental setup and model panel

#### 6.1.1 Model panel, reference conditions and evaluator roles

The model panel comprises nine configurations from seven families: Qwen Max and Flash, DeepSeek Flash and Pro, GLM-5.2, Kimi K2.6, GPT-5.6-sol, Claude Sonnet-5 and Grok-4.5. All configurations use the same task definitions, source cohorts and three information conditions. Results are reported by configuration with metric-specific denominators. Appendix I summarizes additional experiments conducted under earlier evaluation settings.

For parsing, the original Qwen Max/DeepSeek Flash cohort uses opposite-backbone source-only reviewers; the supplemental configurations use a common DeepSeek reviewer. The canonical mapper is DeepSeek. Source-only judge comparisons therefore retain their reviewer regime, while mapping availability and structural scores retain their planned denominators. Appendix A further describes evaluator roles and the experimental records.

#### 6.1.2 Cohorts, budgets and scoring roles

The complete nine-configuration design contains 6,669 planned held-out task answers (9 × 3 × 247) and 702 parsing candidate slots (9 × 3 × 2 × 13). Baseline/external full-collection coverage contains 25,308 overlapping answer slots (9 × 2 × 1,406), including the matching held-out answers. These are design counts; output validity is reported separately.

The shared held-out cohort is the primary model comparison. The 74-source baseline/external comparison is reported separately as full-collection coverage, reusing its matched held-out answers. Endpoint and decoding settings are retained in the experimental metadata.

References were drafted from source and cross-model checked before expert review. The shared canonical mapper and the source-only reviewer regimes remain fixed for the reported comparisons. Additional-budget recovery is analyzed on its actual participating cohorts rather than pooled into fixed-budget scores.

Model configurations, intended use and evaluator roles are documented following established model-reporting practice [39].

### 6.2 Main results: understanding and generation

#### 6.2.1 Task-dependent capability profiles

The main Track U comparison applies the same 247 tasks and three reference conditions to all nine configurations. Figure 7 reports each task separately, preserving its metric and denominator. This tests whether performance on local procedural facts tracks ordering, error detection and protocol generation.

**Figure 7:**
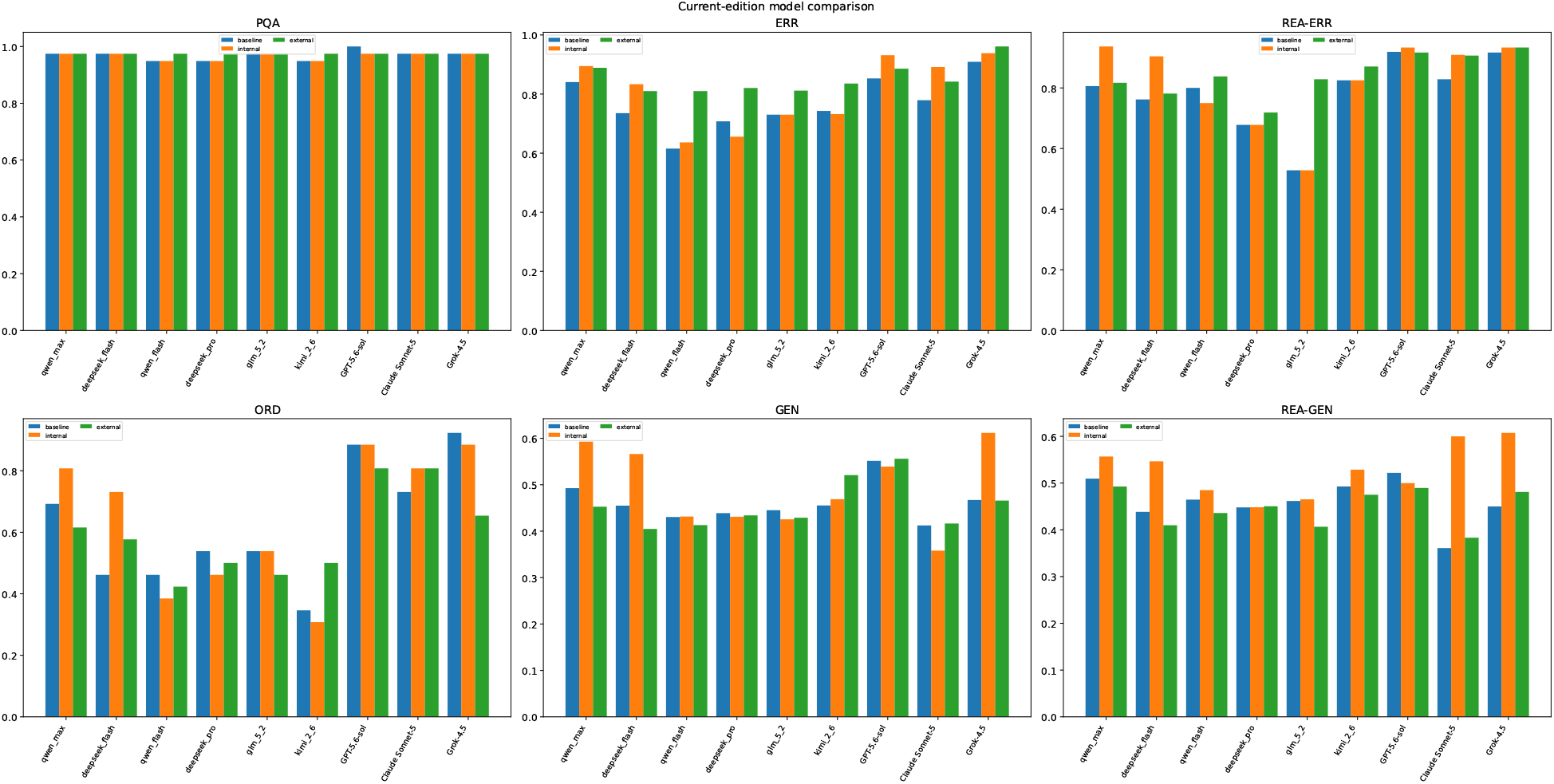
Held-out task profiles. Nine configurations are compared on the same 13 source SOPs under no retrieval, internal retrieval and external retrieval. Exact values and denominators: Table J3.

Baseline PQA accuracy ranges from 0.9487 to 1.0000 across the nine configurations. Baseline ORD exact match spans 0.3462–0.9231, ERR F1 spans 0.6154–0.9091, and GEN step recall spans 0.4123–0.5515. These are task-specific performance profiles, not directly interchangeable scales. High factual-choice accuracy therefore does not establish complete procedural generation.

#### 6.2.2 Reference effects and metric disagreement

On GEN, internal references increase step recall for five of the nine configurations; external references increase it for three. The signed effects are retained for every configuration in Appendix E. Internal-context gains include Qwen

Max (+0.1002), DeepSeek Flash (+0.1112) and Grok (+0.1446). External-context gains include Kimi (+0.0654), while several other configurations lose coverage. These descriptive contrasts establish model-dependent reference effects rather than a universal RAG benefit.

Figure 8 compares generation coverage with keyword agreement under the same information conditions. For GPT, internal GEN step recall changes from 0.5515 to 0.5391; for Claude, it changes from 0.4123 to 0.3581, even as keyword F1 rises. Claude REA-GEN recall instead increases from 0.3609 to 0.5998. Thus, the same reference condition can change topical agreement and procedural coverage differently, and explanation-conditioned prompting changes the task response rather than revealing a calibrated reasoning score.

**Figure 8:**
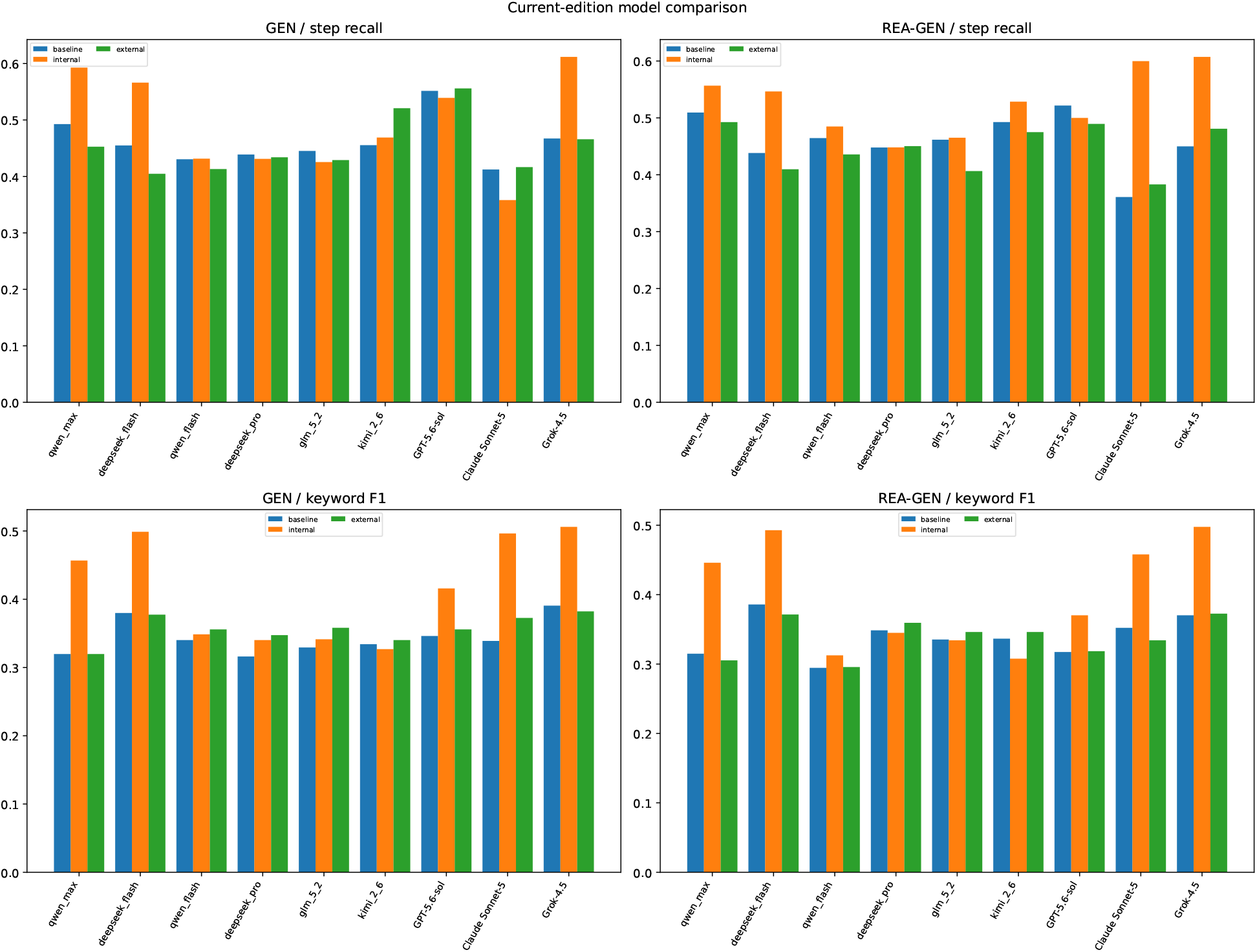
Generation coverage and keyword agreement. GEN and REA-GEN use the same 13 planned items per condition; invalid outputs contribute zero to all-item summaries. Exact values: Table J8.

Reference effects also differ across task families. For example, Grok’s external-context ORD accuracy decreases from 0.9231 to 0.6538 while ERR F1 increases from 0.9091 to 0.9610. In the Qwen Max and DeepSeek Flash configurations, external references increase ERR F1 while reducing GEN recall. Reference relevance is therefore evaluated against the specific target task. The controlled context comparisons in Section 6.4.1 examine this observation further.

### 6.3 Main results: faithful whole-SOP parsing

#### 6.3.1 Interface availability before semantic interpretation of scores

Track P uses the same 13 visible source SOPs, three reference conditions and two candidate states for all nine configurations. Figure 9 first reports mapping availability, because a structural score requires a valid canonical output. Across the complete 702 planned slots, 240 canonical mappings validate. The 54 model/context/state cells range from 1/13 to 10/13 valid mappings. Planned, generated, mapped and judge-scored counts therefore have different meanings.

**Figure 9:**
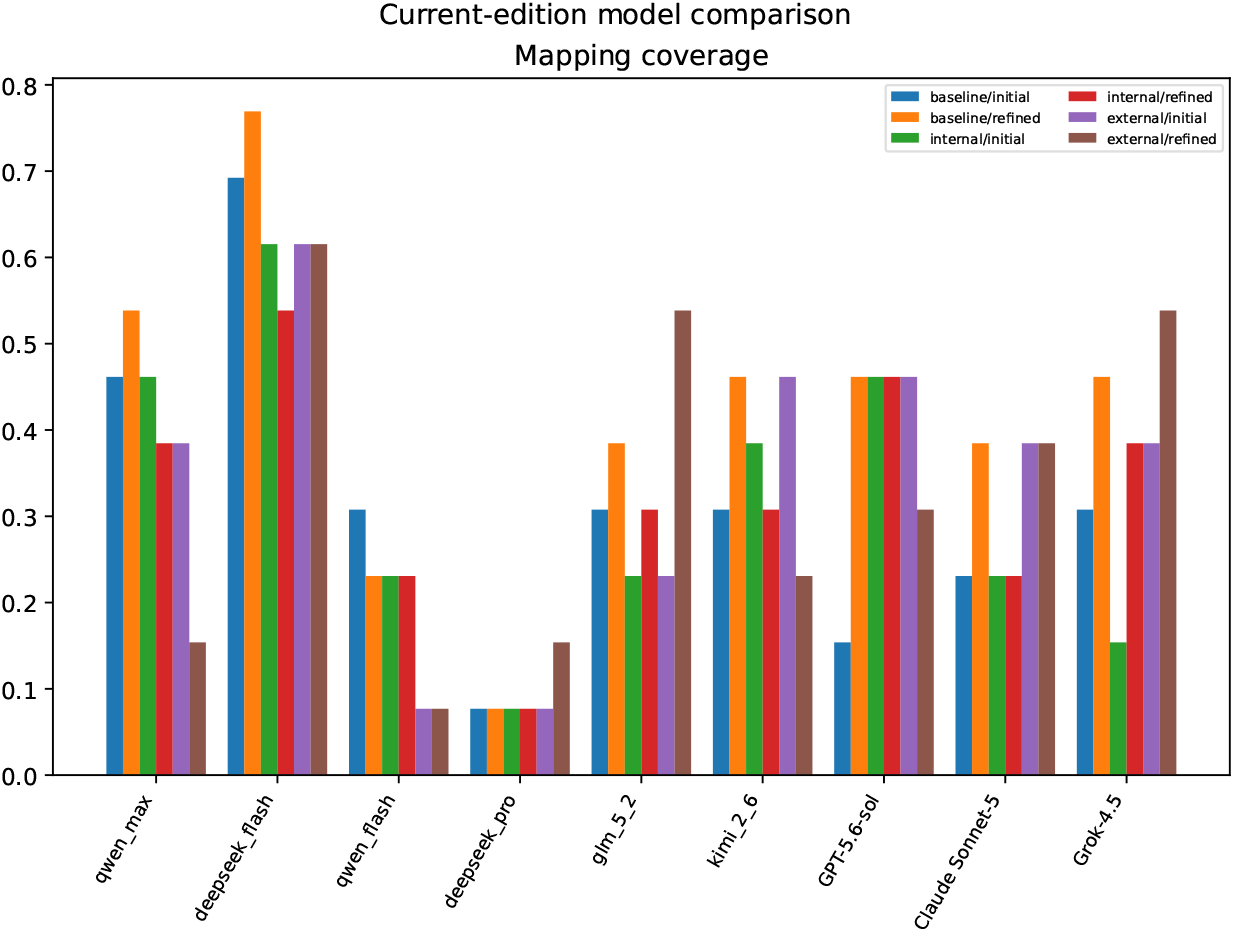
Canonical mapping availability. Valid outputs are counted against 13 planned sources per model, context and output state. All nine configurations are shown. Exact values: Table J9.

The common mapper makes the canonical interface explicit, but an invalid mapping can reflect representation or value-preservation failure in addition to source interpretation. All-slot action F1 retains such failures with zero contribution. Available-case metrics describe only the successfully mapped subset. Their joint presentation separates practical output availability from conditional agreement.

#### 6.3.2 Structural fidelity and source-only review

Figure 10 reports action and monitor agreement, parameters, matched values, order and source-only judgments. These outcomes address different aspects of source preservation. In particular, agreement on action labels is compatible with changed parameters, and a high source-only rating does not guarantee agreement with a canonical reference. Appendix C defines the metrics and Appendix D explains their measurement scope.

**Figure 10:**
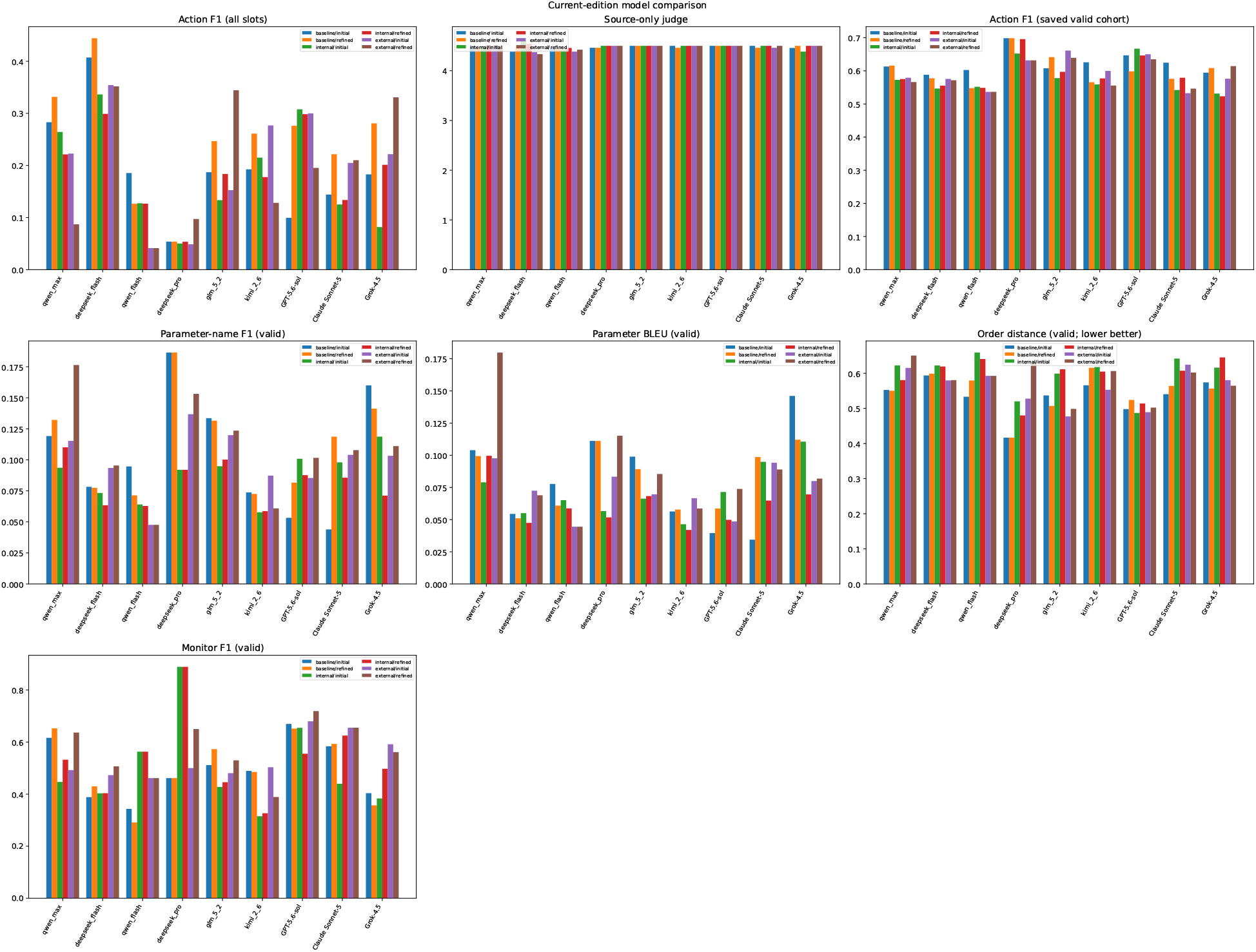
Complementary whole-source fidelity measurements. All-slot action F1, valid-only structural agreement and source-only judgments retain their distinct denominators and reviewer regimes. Exact values: Table J4.

Source-only group means are frequently concentrated at 4.5 in the common-reviewer cohorts, while mapping availability and canonical agreement vary. This concentration motivates sensitivity analysis of the judge rather than treating its score as a substitute for structural evidence. Reviewer identities also differ between the original opposite-backbone cohort and the common-DeepSeek cohorts; raw judge means are interpreted within those regimes.

Grok illustrates the denominator distinction: 29/78 canonical mappings validate, with 10/26 in baseline, 7/26 under internal context and 12/26 under external context. Its baseline source-only scores contain 12 observations per state rather than 13. These are recorded outcomes, not imputed scores. Detailed supplemental action, monitor, parameter and order metrics are reported in Appendix F. Initial–refined differences are analyzed separately in Section 6.4.2.

### 6.4 Ablations and diagnostic controls

These comparisons change a specific input, inference stage or recovery method. Their interpretation follows the intervention: context controls test reference selection and information availability; refinement adds source-conditioned revision; recovery changes request budget or mapping constraints. They are not pooled into the fixed-budget model ranking.

#### 6.4.1 Retrieval selection and source visibility

Figure 11 summarizes the controls. For DeepSeek GEN, approximately length-matched random external context yields 0.4763 step recall versus 0.4047 for relevant external retrieval, a difference of +0.0716 with a descriptive 95% interval [0.0160,0.1352]. Random passages may still provide useful general patterns, and relevant passages may carry unsuitable conditions. The result establishes a counterexample to automatic retrieval benefit within this run, not a general preference for random retrieval.

**Figure 11:**
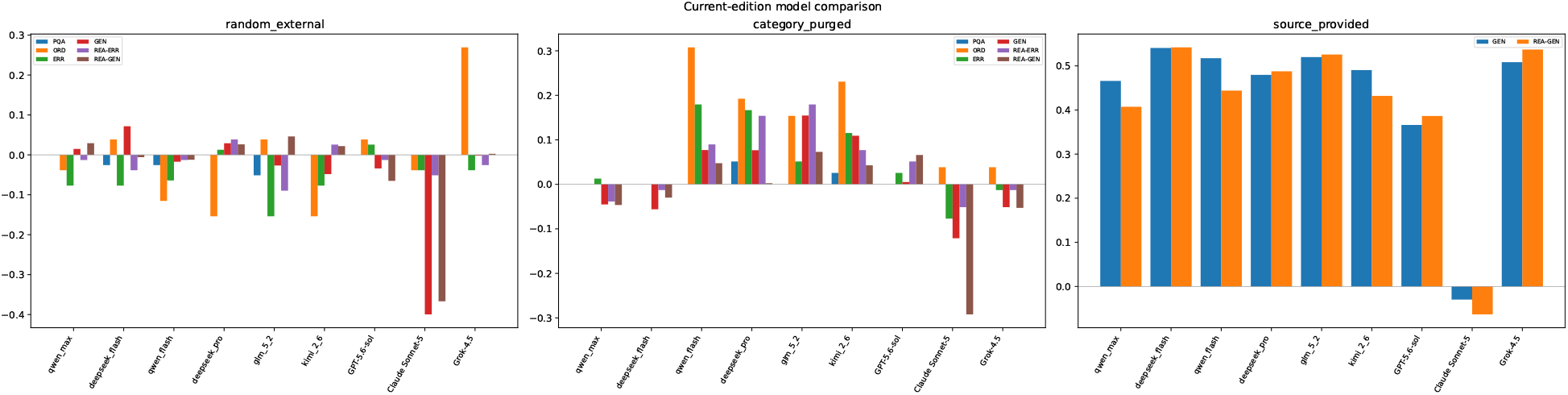
Retrieval and information-availability controls. Random, category-purged and source-provided conditions isolate different changes to reference access. Source-provided GEN is reconstruction. Exact values: Table J1; paired contrasts: Appendix B.

Category-purged retrieval reduces GEN point estimates relative to the internal condition, but the interpretation is limited to removing categories from a fixed reference pool. Source labels mix biological origins rather than defining a validated cell taxonomy. The target cohort remains unchanged, so this is not evidence from a new out-of-distribution test population.

Providing the source produces substantially larger generation coverage than goal-only generation. This is an information-condition effect: the model now reconstructs a visible SOP. It motivates keeping generation and parsing as separate tracks instead of attributing source-provided gains to a better generator. Complete contrasts are reported in Appendix B.

The predefined Track P external-minus-baseline contrast is available for the original Qwen Max and DeepSeek Flash cohort. Initial all-slot action-F1 differences are *−*0.0602 (95% family-cluster interval [*−*0.2231, 0.1007]) and *−*0.0529 ([*−*0.1854, 0.0973]), respectively. These intervals do not establish directional structural improvement. They are not nine-model significance tests.

#### 6.4.2 Refinement effects under matched sources and contexts

The initial and refined outputs provide 27 within-configuration/context contrasts. All-slot action F1 increases in 15 cells, decreases in 10 and is unchanged in 2; the signed differences range from *−*0.1486 to +0.1916. Table E2 retains both scores and both mapping counts for each cell. These descriptive contrasts use the original outputs without additional model calls.

Mapping availability increases in 12 cells, decreases in 7 and is unchanged in 8. A change in all-slot F1 can therefore combine changed interpretation with changed interface availability. Valid-only averages can also compare different successful subsets. Refinement is measured as a bounded intervention with additional inference cost; the study does not contain an equal-budget neutral-revision control. Figure 10 supplies the underlying state-specific measurements, and Appendix E provides the exact paired summaries.

#### 6.4.3 Error-informed recovery in the original two-configuration cohort

Figure 12 separates the original fixed-budget outcomes from recovery-conditioned scoring. Most failed mappings changed or omitted parameter values while adopting canonical conventions. Two residual failures used a monitoring label as an action; two judgments contained unsupported source quotations. Localized feedback resolved these interface violations under unchanged validators. Seventy-nine additional answers recovered 77 failed outputs, resulting in 156 valid mappings and 156 judgments.

**Figure 12:**
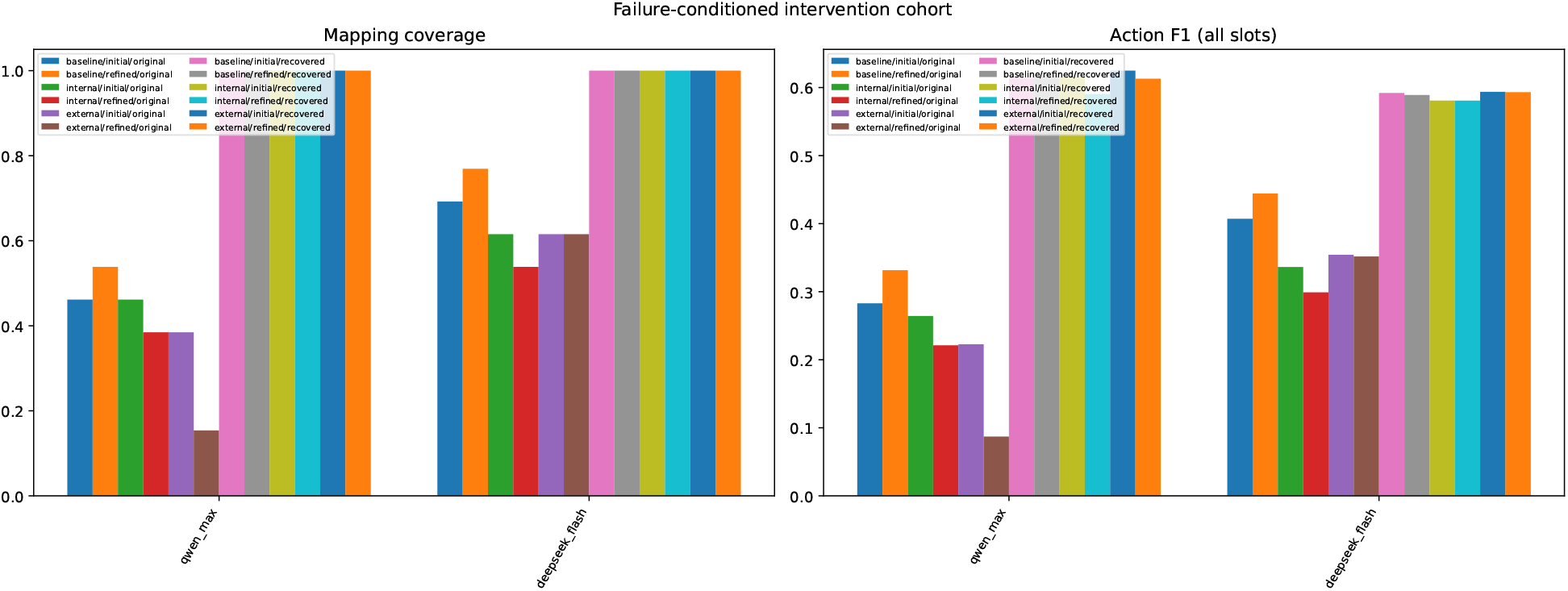
Fixed-budget and recovery-conditioned scoring. Additional error feedback and request budget restore measurable outputs in the original two-model cohort. Recovery results remain separate from fixed-budget rankings. Exact values: Table J5.

The recovered action-F1 range is approximately 0.581–0.625 across groups, while matched field/value scores remain much lower. Recovery thus separates a substantial interface failure burden from remaining structural disagreement. It does not establish that all mappings are biologically correct. The increase in all-item F1 partly reflects replacing failure zeros with measurable outputs; no parser generation was improved by this intervention.

#### 6.4.4 Constrained mapping in the supplemental failure cohort

A separate failure-conditioned study targets the GPT, Claude and Grok mapping failures. It is a three-configuration recovery cohort, not the complete nine-configuration matrix. The original candidates, fixed-budget scores and task answers remain unchanged. The first intervention gives the common DeepSeek mapper one error-informed answer attempt on each failed mapping (with at most one transient transport retry). It is an additional-budget analysis, not an equal-budget model ranking. Of 149 failed mappings, 33 become valid and 116 remain invalid.

The first validation error in 112 of the 116 residual records is failure to preserve exact parameter values and multiplicities; one record fails operation identity/order and three fail the allowed-action vocabulary check. These are first-error categories: an item can contain further errors that the validator has not reached. They do not establish that all parameter differences are biologically substantive, nor that interface failures explain every semantic error.

The second intervention changes the mapping representation. The mapper outputs canonical action/monitor labels and an ordered list of parameter names; deterministic value transfer copies each original parameter value by its fixed position. Unique names, cardinality, operation identity, order, canonical labels and the original complete-output validator remain required. The mapper still has to select appropriate labels and parameter names. Removing value generation prevents a copying failure mode, but does not establish semantic correctness of those choices. This is a constrained mapping method evaluated on prior failures, rather than another unbiased rerun of the original mapper.

Figure 13 tracks availability across the bounded recovery interventions; Appendix G records their failure counts and stopping rules. The constrained intervention validates 58/116 residual mappings. The remaining 58 mappings are retained as failures without further automatic semantic retries. The cumulative column includes only the same original candidates used in the mapping study. Newly repaired parser candidates are reported separately below and are excluded from that denominator. Selecting only failures, varying request budgets and changing the mapping method prevent interpreting these cumulative counts as an unbiased measure of parser improvement. A full paired comparison over all candidates would be required for that claim.

**Figure 13:**
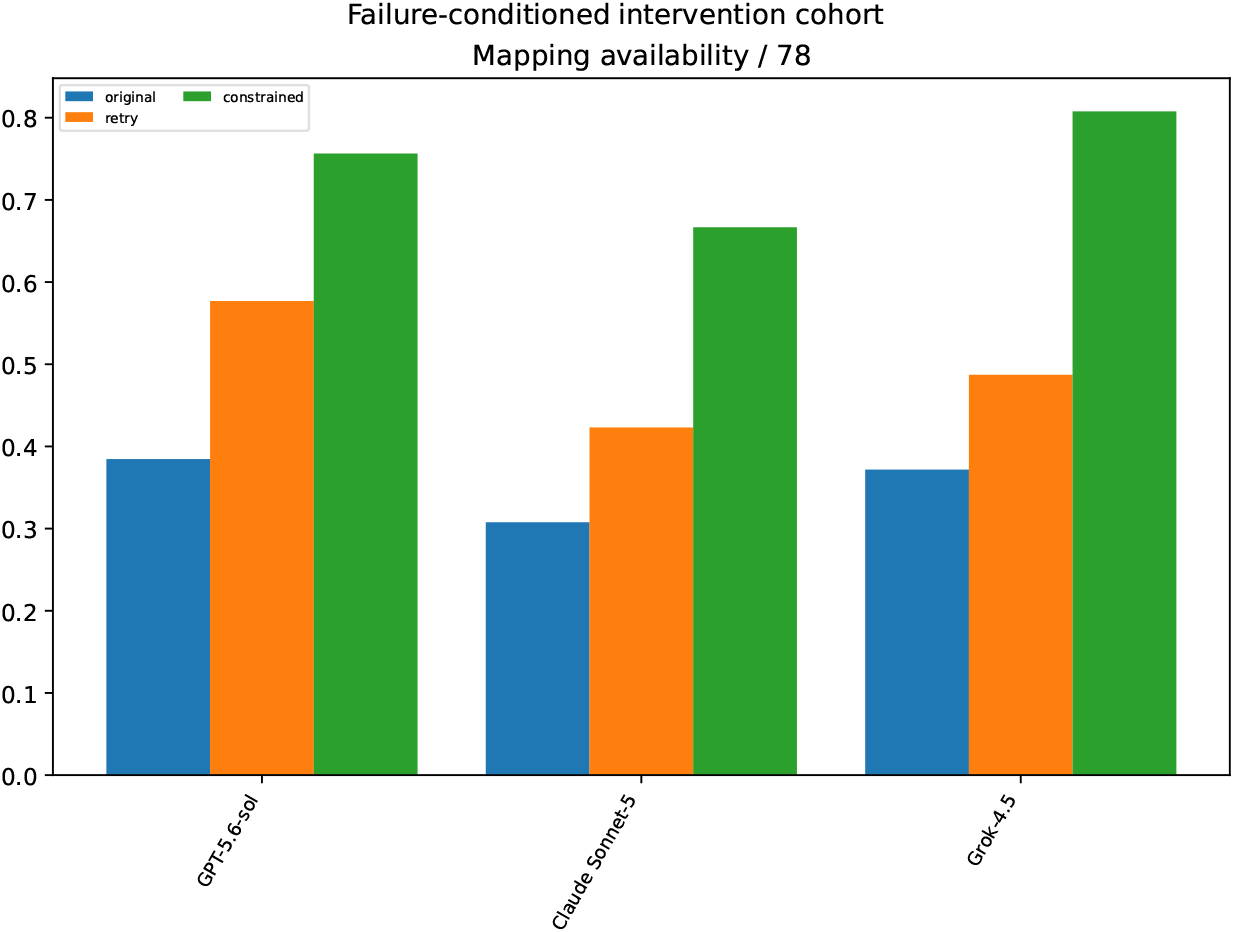
Bounded mapping recovery. Interventions target previously failed mappings. Error-informed retries and constrained value transfer change availability under distinct budgets and methods. Only participating cohorts are shown. Exact values: Table J7.

Grok additionally had six invalid ORD outputs and two unavailable parser candidates. A bounded Grok retry restored three ORD outputs and both parser candidates; each repaired candidate subsequently passed source-only judging and canonical mapping. The other three ORD replies contained complete index sequences but omitted Python-list brackets or used a whitespace-separated representation. Deterministic syntax normalization preserves the index sequence and restores validity for all three, without using the correct reference order. This establishes format validity only; it does not imply that the ordering answer is correct. These transformations are reported separately and do not replace raw-answer task scores. Repaired parser candidates likewise do not replace the original generation-validity counts.

The original Qwen/DeepSeek recovery study remains distinct from these additional-model interventions. Recovery analyses retain the original candidate identities, model outputs, validation errors and reported usage.

#### 6.4.5 Measurement sensitivity to controlled perturbations

The deterministic scorer checks in Table E1 perturb the 13 reviewed structural references rather than testing a new model. Replacing a parameter value leaves action-label F1 at 1.0000 while reducing exact-item F1 to 0.9657 and matched-value BLEU to 0.9812. Reversing within-stage action order leaves action-label F1 unchanged while increasing order distance to 0.6804. These checks show why label, parameter and order measurements are reported together. They do not establish biological severity weighting or judge calibration.

### 6.5 Extended coverage on the complete source collection

Figure 14 extends the baseline/external comparison to the full source collection. Across all nine configurations on the full collection, external retrieval increases ERR F1 for seven, GEN step recall for four and REA-GEN step recall for two. For example, DeepSeek GEN falls from 0.4656 to 0.4149. The cohort extends the descriptive scope of the measurements but does not overcome the small held-out sample or provide a second generalization test. Detailed per-task metrics and denominators are reported in Appendix J.

**Figure 14:**
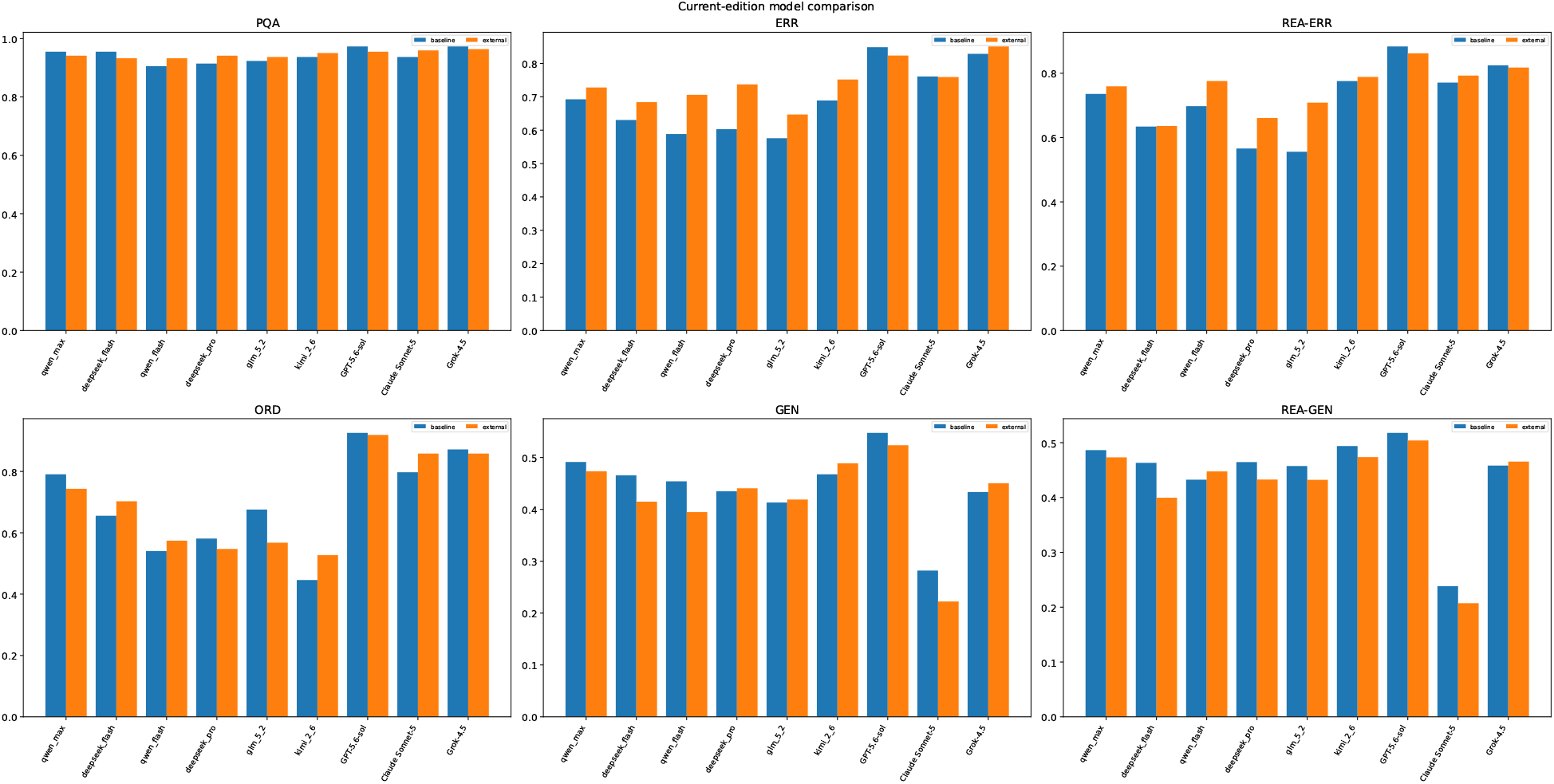
Full-collection coverage. Baseline/external comparisons cover all 74 sources and reuse matching held-out responses. Development sources do not form a new independent test cohort. Exact values: Table J2.

The full-collection comparison reuses matching held-out responses and adds development-source instances. It is therefore reported separately from the held-out main results and controlled interventions.

## 7 Discussion

### 7.1 A benchmark should locate failures, not only rank models

The two-track organization reveals failures that would be hidden by a single score. High local accuracy coexists with incomplete generation. Valid semantic JSON coexists with mapping failures. High source-only ratings coexist with limited canonical parameter agreement. These are distinct observations requiring distinct remedies: better source reasoning, better representation design, better interface constraints, or better evaluation references.

### 7.2 Methodological contribution and reuse

CellProtocolBench contributes a source-linked measurement design and diagnostic evidence. Task families build on BioProBench [3], while checking and canonicalization adapt ProtoAct [4]. Their integration makes understanding, generation, source fidelity and interface availability comparable within one traceable source collection. Future parser improvements can be tested using the same sources, reference conditions and failure budget.

The routing–retrieval–generation decomposition makes reference access explicit. The parser decomposition makes initial interpretation, checking and mapping separately measurable. Source quotations link both to the factual input. Together, these designs enable component-level analysis without treating generated subtasks as independent evidence.

### 7.3 Limitations

The corpus is specialized and small. Thirteen held-out SOPs and twelve detected families limit confidence in population-level or cell-taxonomy claims. The benchmark data and reference annotations were expert-reviewed; model-assisted drafting and shared evaluator roles still introduce representational dependencies. Role overlap can favor particular representational conventions. Exact field/label scoring can penalize acceptable alternatives, while lexical or embedding similarity can miss a decisive parameter error.

Identifier, URL and lexical screening address accessible target/reference overlap; proprietary model pretraining data remain outside that screening. External records vary in scope and quality. Random references may be accidentally relevant, and category exclusion does not isolate biological novelty. Bootstrap intervals are descriptive, with no general multiplicity correction. The main descriptive matrix covers nine configurations. Some uncertainty estimates and diagnostic interventions involve explicitly identified subsets; serving endpoint identities do not independently authenticate upstream checkpoints. Invalid raw answers, unavailable candidates and failed canonical mappings are retained in the relevant original denominators. Subsequent failure-only recovery is reported separately in Section 6.4.4. The benchmark evaluates protocol understanding, generation and structural fidelity rather than experimental outcomes. These limitations should guide interpretation and future extensions.

## 8 Conclusion

CellProtocolBench connects curated cell-culture sources to complementary evaluations of protocol understanding, generation and faithful structured parsing. Across the controlled model comparisons, retrieval gains depend on the model, task and outcome definition: improved lexical agreement need not imply improved step coverage. Random-context controls challenge assumed retrieval benefits, while canonical mapping failures expose a separate bottleneck between a valid parse and a scoreable structured representation. Failure-conditioned recovery additionally distinguishes extra model requests from representation constraints that prevent parameter-value copying errors. These interventions improve interface availability without certifying semantic correctness. By preserving source lineage, information conditions, metric denominators and recovery conditions, the benchmark supports more informative evaluation of future protocol systems.

## **A** Data Provenance and Experimental Reproducibility

Source SOPs were manually curated, standardized and translated into a consistent benchmark representation. Tasks and structured references were constructed with LLM assistance, source-linked checks and expert review. Stable source identifiers connect each task, candidate, reference and evaluation record to the relevant SOP. The source-family split is fixed across the primary comparisons.

The figure reproduction materials include numerical inputs, plotting code and illustration assets. The numerical figures can be regenerated without additional model calls. Figure 5 uses an actual A549 prediction, Appendix H presents the complete HEK-293 source example, and Appendix J reports exact numerical values for the comparison figures.

Experimental records retain configured endpoint identifiers, source and prompt signatures, selected retrieval references, model outputs, validation outcomes, mapper and reviewer identities, and recovery conditions. Model display names identify the evaluated configurations; endpoint access does not independently authenticate upstream checkpoints. The original two-model cohort uses opposite-backbone source-only reviewers, while the supplemental configurations use the common DeepSeek reviewer. Fixed-budget and recovery-conditioned results are reported separately.

The retrieval interface was standardized while preserving selected reference identities and ranks. Parsing inputs follow the benchmark source representation; internal excerpts retain an earlier display heading. These input differences are documented to support reproducibility.

The standardized two-model task evaluation retained previously successful baseline answers and regenerated retrieval-conditioned answers after prompt standardization. The main comparison reuses 2,812 unique baseline responses and includes 3,306 newly obtained retrieval responses. Controls add 1,040 responses, yielding 4,346 new completed task responses, excluding earlier experiments and parsing-related calls. Appendix I summarizes the earlier experimental settings.

## **B** Complete Supplementary Control Contrasts

Table B1 reports the paired control contrasts, with each interval attached to its scored statistic and source cohort.

**Table B1:** Paired control contrasts and family-cluster intervals.

| Model | Contrast | Task | n | Left | Right | Delta | 95% CI |
|---|---|---|---|---|---|---|---|
| Qwen Max | external → random_external | PQA | 39 | 0.9744 | 0.9744 | +0.0000 | [0.0000, 0.0000] |
| Qwen Max | external → random_external | ORD | 26 | 0.6154 | 0.5769 | -0.0385 | [-0.1667, 0.0833] |
| Qwen Max | external → random_external | ERR | 78 | 0.8974 | 0.8205 | -0.0769 | [-0.1667, 0.0000] |
| Qwen Max | external → random_external | GEN | 13 | 0.4527 | 0.4675 | +0.0148 | [-0.0331, 0.0647] |
| Qwen Max | external → random_external | REA-ERR | 78 | 0.8333 | 0.8205 | -0.0128 | [-0.0778, 0.0556] |
| Qwen Max | external → random_external | REA-GEN | 13 | 0.4926 | 0.5217 | +0.0291 | [-0.0287, 0.0924] |
| Qwen Max | internal → category_purged | PQA | 39 | 0.9744 | 0.9744 | +0.0000 | [0.0000, 0.0000] |
| Qwen Max | internal → category_purged | ORD | 26 | 0.8077 | 0.8077 | +0.0000 | [-0.1000, 0.1250] |
| Qwen Max | internal → category_purged | ERR | 78 | 0.8974 | 0.9103 | +0.0128 | [-0.0714, 0.0972] |
| Qwen Max | internal → category_purged | GEN | 13 | 0.5928 | 0.5477 | -0.0452 | [-0.1246, 0.0396] |
| Qwen Max | internal → category_purged | REA-ERR | 78 | 0.9359 | 0.8974 | -0.0385 | [-0.1111, 0.0208] |
| Qwen Max | internal → category_purged | REA-GEN | 13 | 0.5567 | 0.5103 | -0.0464 | [-0.0785, -0.0100] |
| Qwen Max | baseline → source_provided | GEN | 13 | 0.4927 | 0.9586 | +0.4659 | [0.4157, 0.5205] |
| Qwen Max | baseline → source_provided | REA-GEN | 13 | 0.5095 | 0.9167 | +0.4072 | [0.3754, 0.4406] |
| DeepSeek Flash | external → random_external | PQA | 39 | 0.9744 | 0.9487 | -0.0256 | [-0.0833, 0.0000] |
| DeepSeek Flash | external → random_external | ORD | 26 | 0.5769 | 0.6154 | +0.0385 | [-0.1250, 0.2083] |
| DeepSeek Flash | external → random_external | ERR | 78 | 0.8077 | 0.7308 | -0.0769 | [-0.1389, -0.0256] |
| DeepSeek Flash | external → random_external | GEN | 13 | 0.4047 | 0.4763 | +0.0716 | [0.0160, 0.1352] |
| DeepSeek Flash | external → random_external | REA-ERR | 78 | 0.8205 | 0.7821 | -0.0385 | [-0.0952, 0.0139] |
| DeepSeek Flash | external → random_external | REA-GEN | 13 | 0.4097 | 0.4039 | -0.0058 | [-0.0819, 0.0773] |
| DeepSeek Flash | internal → category_purged | PQA | 39 | 0.9744 | 0.9744 | +0.0000 | [0.0000, 0.0000] |
| DeepSeek Flash | internal → category_purged | ORD | 26 | 0.7308 | 0.7308 | +0.0000 | [-0.2083, 0.1667] |
| DeepSeek Flash | internal → category_purged | ERR | 78 | 0.8205 | 0.8205 | +0.0000 | [-0.0595, 0.0641] |
| DeepSeek Flash | internal → category_purged | GEN | 13 | 0.5662 | 0.5102 | -0.0560 | [-0.1510, 0.0132] |
| DeepSeek Flash | internal → category_purged | REA-ERR | 78 | 0.9103 | 0.8974 | -0.0128 | [-0.0694, 0.0417] |
| DeepSeek Flash | internal → category_purged | REA-GEN | 13 | 0.5465 | 0.5168 | -0.0297 | [-0.1195, 0.0512] |
| DeepSeek Flash | baseline → source_provided | GEN | 13 | 0.4549 | 0.9955 | +0.5406 | [0.4613, 0.6136] |
| DeepSeek Flash | baseline → source_provided | REA-GEN | 13 | 0.4383 | 0.9802 | +0.5419 | [0.4549, 0.6231] |

## **C** Metric Definitions and Denominators

### PQA and ORD

PQA accuracy is correct choices divided by all planned items. ORD exact match requires the predicted index sequence to equal the reference sequence. Kendall’s tau summarizes pairwise ordering agreement where available. Invalid raw answers remain failures in all-item accuracy.

### ERR and REA-ERR

Detection precision, recall and F1 are computed for the designated error class on validly parsed responses, with valid/planned counts retained. F1 is 2TP/(2TP + FP + FN). The ERR bootstrap estimates item accuracy rather than F1; its confidence intervals therefore accompany accuracy contrasts only. Explanation-conditioned detection evaluates the answer under an explanation requirement.

### GEN and REA-GEN

Generation metrics include BLEU, METEOR, ROUGE, keyword overlap, semantic step recall and redundancy [6, 7, 8, 3]. Step recall measures the fraction of reference steps matched to at least one generated step under a fixed embedding-similarity rule (threshold 0.7). The all-item mean divides the sum of available item scores by the planned count, assigning invalid outputs zero contribution. Text similarity and keyword overlap describe agreement; they do not establish numerical fidelity or absence of unsupported content.

### Parsing

Action and monitor-label F1 compare canonical labels. Parameter-name agreement, exact-item agreement, matched-value BLEU and order distance measure distinct structural properties. All-slot action F1 assigns zero contribution to unavailable canonical mappings; valid-only means condition on successful mapping. Source-only judge means use available validated judgments with their own denominators. Consequently, judge n, mapped n and planned n can differ for the same condition.

### Reporting convention

Undefined valid-only statistics with zero valid outputs remain undefined, rather than being imputed. Appendix F retains detailed supplemental metrics, and Tables J1–J9 provide exact values for the current comparison panels. Appendix D explains the interpretation of each score; Appendix E tests selected scorer behaviors.

## **D** Measurement Validity and Interpretation

### **D.1** What each score supports

Table D1 summarizes the scope of each measurement.

The task names preserve continuity with BioProBench [3], but shared names do not establish identical construction or scoring. In particular, the present ERR headline evaluates detection rather than the correctness of a repaired protocol. REA scores evaluate the underlying task under an explanation instruction, not the factual validity or causal completeness of the explanation itself. Cross-paper score comparisons require aligned versions, inputs and scorers, and are not made here.

**Table D1:** Interpretation of the benchmark measurements.

| Measurement | Supported interpretation | Not established by this measurement |
|---|---|---|
| PQA accuracy | Selection of a source-derived answer among supplied choices | Whole-workflow reasoning; calibrated confidence |
| ORD exact match | Recovery of the supplied reference sequence | Recognition of every alternative valid partial order |
| ERR precision/recall/F1 | Identification of the designated error class | Correct repair of the procedure or localization of every error |
| GEN step recall | Coverage under the implemented reference matching rule | Absence of unsupported additions; biological feasibility |
| REA task scores | Detection or generation under an explanation request | Explanation correctness or faithful internal reasoning |
| Parse/mapping validity | Compliance with the implemented interface and preservation checks | Semantic fidelity or executable safety |
| Source-only judge score | Model judgment of source fidelity under its rubric | Independent expert certification |
| Structural agreement | Agreement with expert-reviewed labels and fields | Uniqueness of the reference representation or equivalence of alternative valid parses |

A benchmark extension should validate its measurement instruments, not only expand its model roster. Useful checks include testing whether a scorer penalizes an altered numerical value, an omitted action, an unsupported added operation and a reversed dependency, while tolerating a meaning-preserving paraphrase. Appendix E reports completed deterministic deletion, duplication and parameter-sentinel checks. Meaning-preserving paraphrase tests, biological error-severity validation and judge calibration remain future work. For generation, coverage should ultimately be complemented by unsupported-content and parameter-fidelity measurements; a longer answer can improve recall without becoming more faithful.

### **D.2** Interface failure is condition-dependent

#### Where structured evaluation loses coverage

Figure 15 shows the condition-dependent availability of canonical outputs. Mapping availability ranges from 2/13 to 10/13 across the fixed-budget groups. Therefore, missing structural scores cannot safely be treated as a random subset of candidates. All-item scores answer an operational question that includes interface reliability; valid-only scores answer a conditional question about the successfully mapped subset. Both are useful, but neither alone isolates parser fidelity. Keeping these denominators visible is essential when interpreting refinement or retrieval differences.

**Figure 15:**
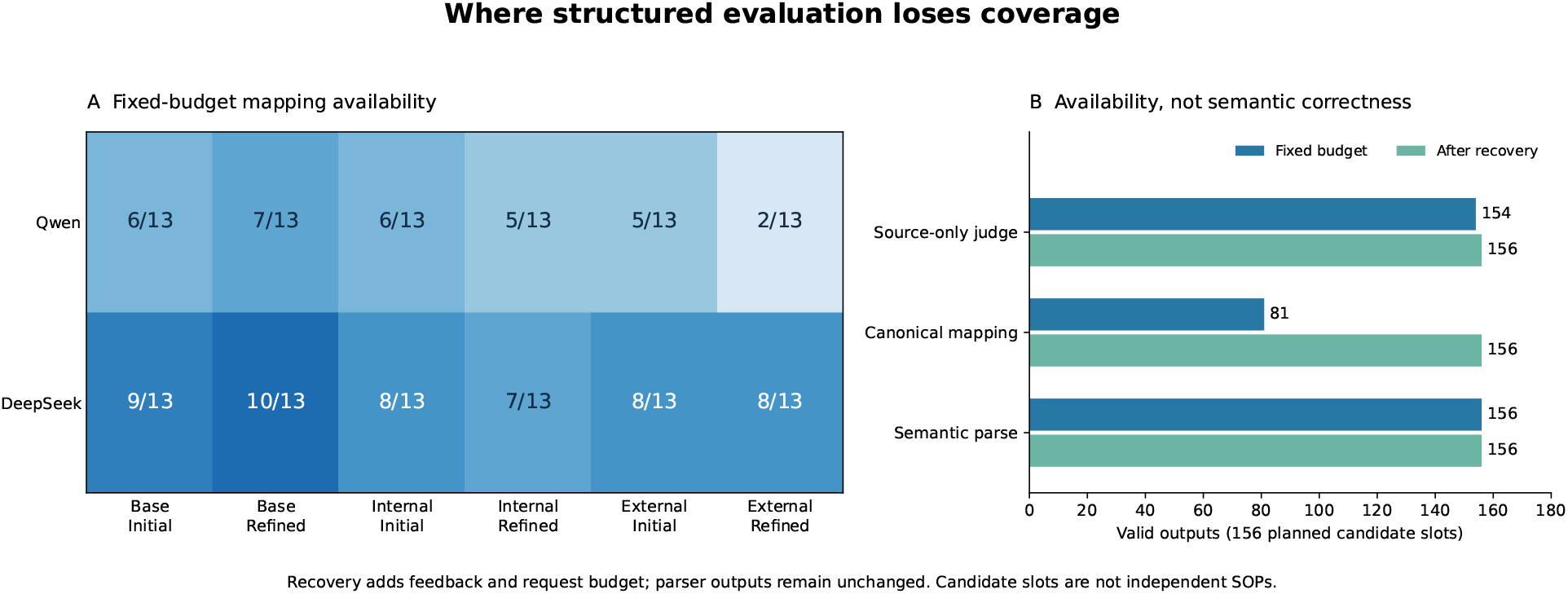
Interface availability across conditions. Panel A counts valid mappings out of 13 planned sources in each original fixed-budget group. Panel B shows the separately budgeted recovery. These 156 slots are dependent outputs, not independent SOPs. Exact values: Table J6.

### **D.3** Distinguishing the interventions already evaluated

Table D2 identifies which input, budget or representation changes in each comparison.

**Table D2:**
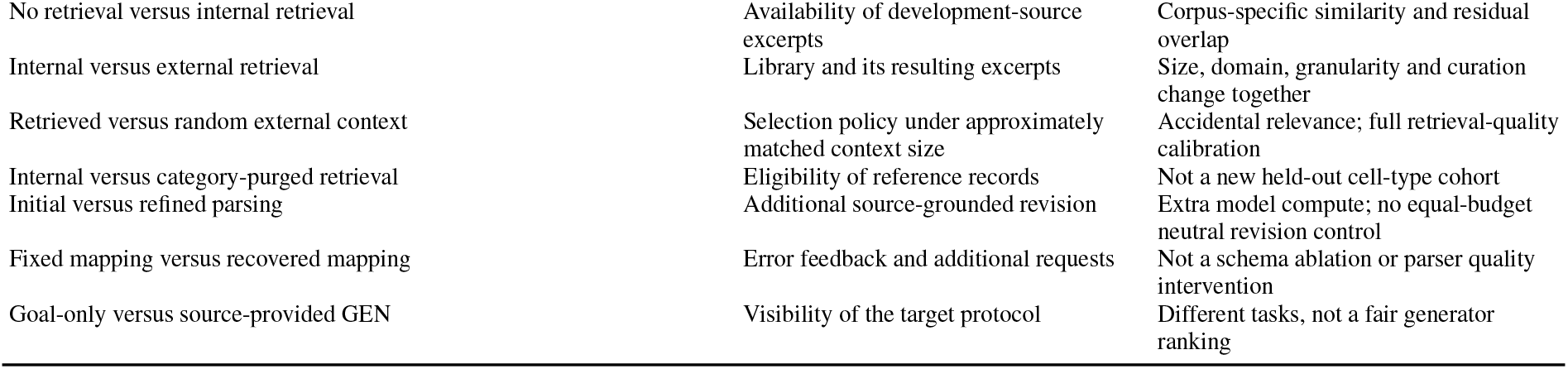
Controlled interventions and their comparison boundaries.

|  |  |  |
|---|---|---|
| No retrieval versus internal retrieval | Availability of development-source excerpts | Corpus-specific similarity and residual overlap |
| Internal versus external retrieval | Library and its resulting excerpts | Size, domain, granularity and curation change together |
| Retrieved versus random external context | Selection policy under approximately matched context size | Accidental relevance; full retrieval-quality calibration |
| Internal versus category-purged retrieval | Eligibility of reference records | Not a new held-out cell-type cohort |
| Initial versus refined parsing | Additional source-grounded revision | Extra model compute; no equal-budget neutral revision control |
| Fixed mapping versus recovered mapping | Error feedback and additional requests | Not a schema ablation or parser quality intervention |
| Goal-only versus source-provided GEN | Visibility of the target protocol | Different tasks, not a fair generator ranking |

### **D.4** Scope of measurement and generalization

Expert review establishes the benchmark’s sources and reference annotations. Model-based judging remains a separate measurement instrument: shared mapper roles and different reviewer regimes can affect its outputs. The concentrated judge scores reported in Section 6.3.2 motivate balanced reviewer-sensitivity and calibration studies.

The fixed 61/13 split supports the reported source-linked comparisons. Category-purged retrieval changes reference eligibility while retaining the test cohort; it does not establish generalization to a newly held-out biological category. A group-held-out experiment would require a separately documented split and rerun. Repeated sampling would also measure serving variability beyond the source-family uncertainty quantified here.

The current perturbation suite tests deletion, duplication, order reversal and parameter replacement. Meaning-preserving paraphrase robustness, biological error-severity weighting, unsupported-generation assessment and dedicated numerical-fidelity evaluation remain useful extensions beyond those implemented tests.

## **E** Supplementary Diagnostic Analyses

Figure 16 describes source extent, and Figure 17 shows the paired retrieval effects for each held-out SOP. These diagnostics retain all source identities and complement aggregate comparisons.

**Figure 17:**
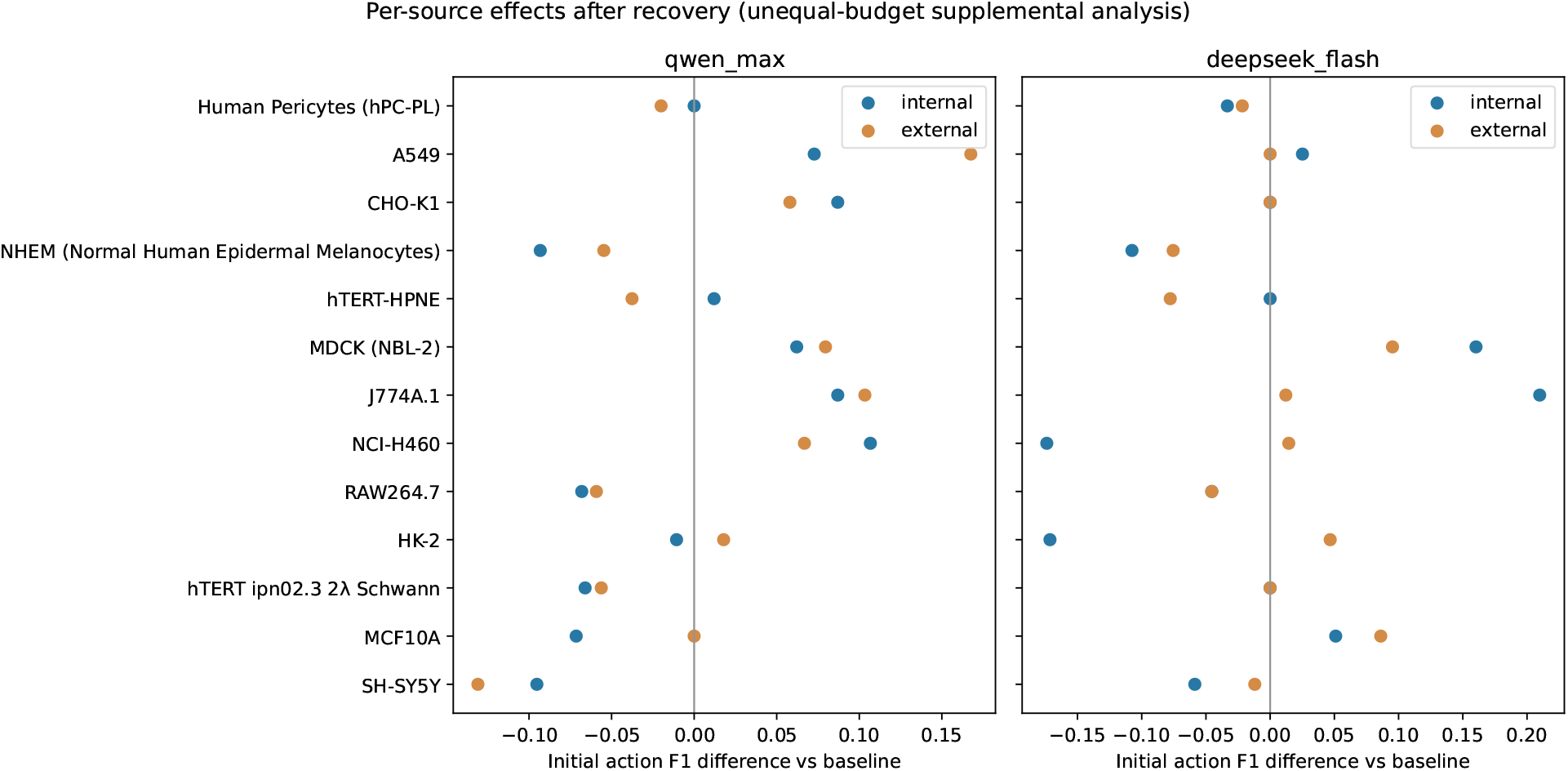
Per-source retrieval effects. All 13 held-out SOPs are displayed. Recovered structural scores use unequal recovery budgets and supplement the fixed-budget comparisons.

**Figure 16:**
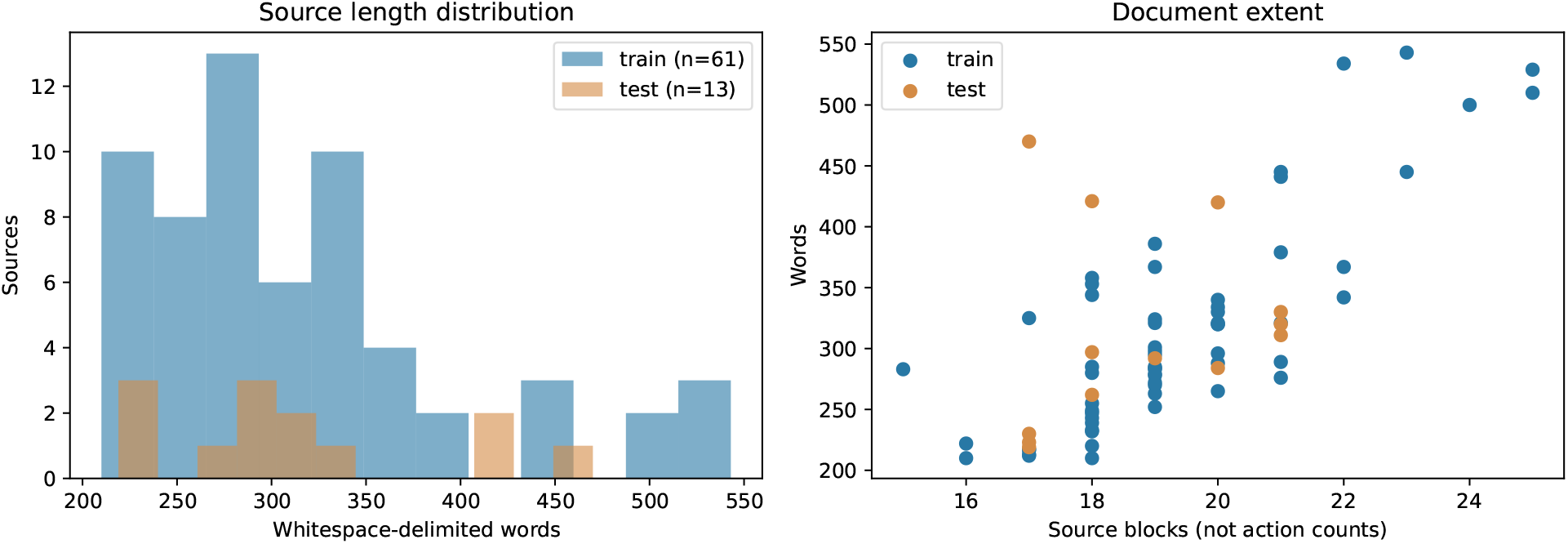
Source extent. Whitespace-delimited word counts and source-block counts describe document extent. Blocks are document segments rather than action counts.

### Structural scorer perturbation checks

Table E1 reports the deterministic perturbation outcomes.

Each of the 13 expert-reviewed references is compared with itself and deterministically altered copies using the fixed scoring procedure. One action is deleted or duplicated, within-stage action order is reversed, or the first available string-valued action parameter is replaced by a sentinel. This checks metric behavior; it is not a model experiment or expert validation of biological error severity.

Action-label F1 is intentionally insensitive to changed parameter values and permutations retaining label counts. Exact-item agreement and order distance measure different aspects. These checks do not establish paraphrase robustness, real numerical-error sensitivity, or source-only judge calibration; those remain separate validation requirements.

**Table E1:** Deterministic structural-scorer perturbations.

| Perturbation | n | Action F1 | Exact-item F1 | Order distance | Value BLEU |
|---|---|---|---|---|---|
| change_value | 13 | 1.0000 | 0.9657 | 0.0000 | 0.9812 |
| delete_action | 13 | 0.9825 | 0.9825 | 0.0343 | 1.0000 |
| duplicate_action | 13 | 0.9831 | 0.9831 | 0.0331 | 1.0000 |
| identity | 13 | 1.0000 | 1.0000 | 0.0000 | 1.0000 |
| reverse_order | 13 | 1.0000 | 1.0000 | 0.6804 | 1.0000 |

### **E.1** Model-wise GEN retrieval contrasts

The following comparisons use all-planned-item GEN step recall on the same 13 held-out sources. These descriptive contrasts cover all nine configurations and do not constitute independent source replications or family-cluster significance tests.

For Qwen Max, internal retrieval changes GEN step recall by +0.1002 and external retrieval by -0.0400 relative to baseline.

For DeepSeek Flash, internal retrieval changes GEN step recall by +0.1112 and external retrieval by -0.0502 relative to baseline.

For Qwen Flash, internal retrieval changes GEN step recall by +0.0011 and external retrieval by -0.0174 relative to baseline.

For DeepSeek Pro, internal retrieval changes GEN step recall by -0.0077 and external retrieval by -0.0049 relative to baseline.

For GLM-5.2, internal retrieval changes GEN step recall by -0.0197 and external retrieval by -0.0162 relative to baseline.

For Kimi K2.6, internal retrieval changes GEN step recall by +0.0135 and external retrieval by +0.0654 relative to baseline.

For GPT-5.6-sol, internal retrieval changes GEN step recall by -0.0124 and external retrieval by +0.0044 relative to baseline.

For Claude Sonnet-5, internal retrieval changes GEN step recall by -0.0542 and external retrieval by +0.0042 relative to baseline.

For Grok-4.5, internal retrieval changes GEN step recall by +0.1446 and external retrieval by -0.0013 relative to baseline.

A context gain can depend on model, task and metric. The signed contrasts should not be pooled with source-provided reconstruction or interpreted as independent SOP replications.

### **E.2** Matched initial–refined summaries

Table E2 reports one contrast per model and context. Each state has 13 planned sources. Positive deltas do not isolate semantic improvement when mapping availability changes.

**Table E2:**
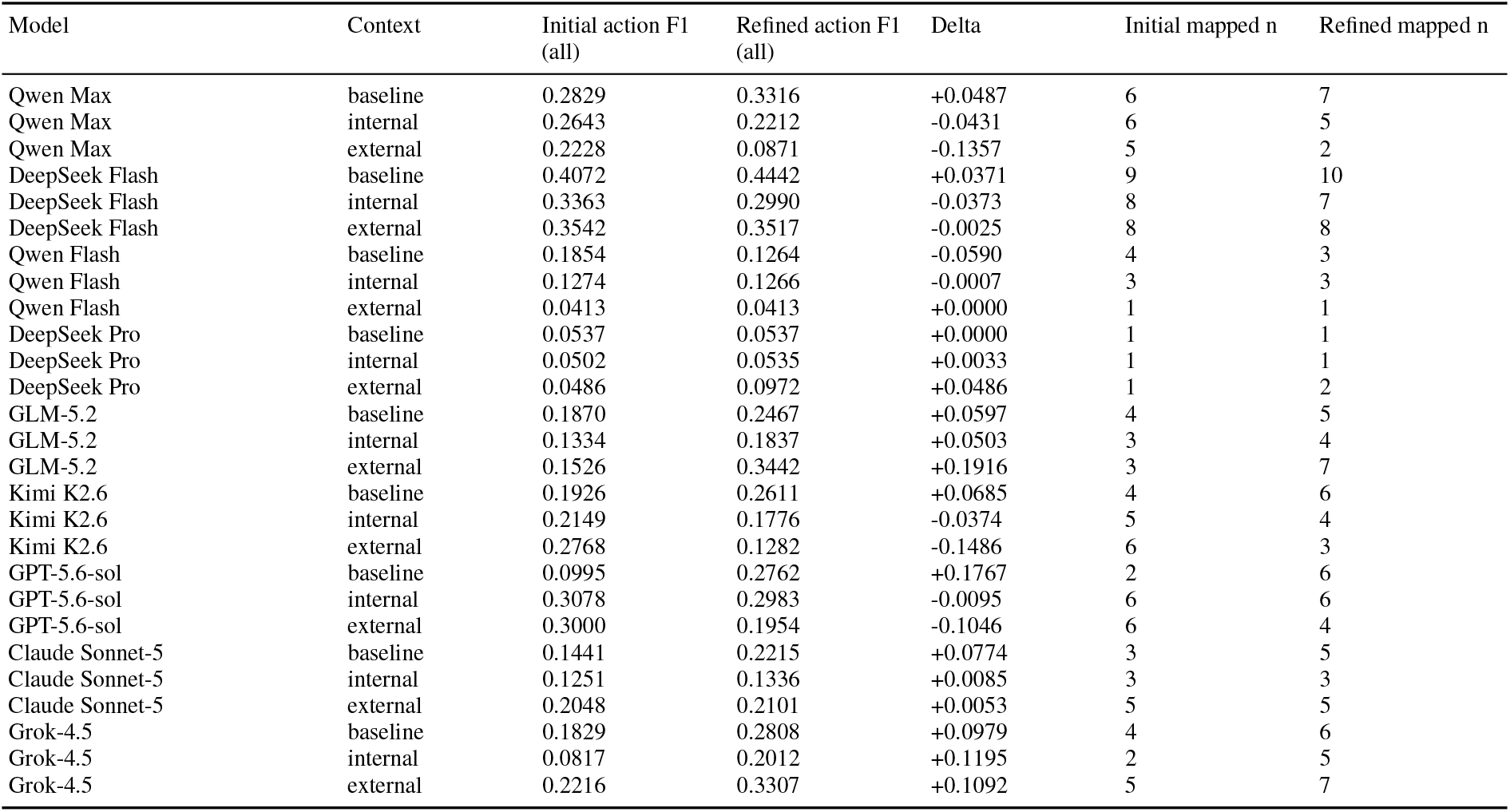
Initial–refined contrasts across the model panel.

## **F** Detailed Supplemental Metrics

Figure 7 reports the matched-source task profiles. Detailed available-case parsing and monitoring measurements follow; all-model numerical comparisons are retained in Appendix J.

Table F1, Table F2 and Table F3 retain detailed parsing, monitoring and task metrics. Scalar fields below preserve evaluator definitions. All-item generation summaries are suffixed _all. The parsing table reports available-case means with denominators, distinct from all-slot action F1. Source-only scores use the common DeepSeek judge; they are not pooled with opposite-backbone scores in the original experiment. Order distance is lower-is-better. Parameter BLEU measures lexical agreement, not numerical correctness.

**Table F1:** Detailed supplemental parsing metrics.

| Model / context / state | Mapped n | Action F1 | Parameter-name F1 | Exact-item F1 | Order distance | Parameter BLEU (n) | Judge mean (n) |
|---|---|---|---|---|---|---|---|
| GPT-5.6-sol / baseline / initial | 2 | 0.6466 | 0.0533 | 0.0000 | 0.4980 | 0.0395 (2) | 4.5000 (13) |
| GPT-5.6-sol / baseline / refined | 6 | 0.5984 | 0.0816 | 0.0000 | 0.5241 | 0.0586 (6) | 4.5000 (13) |
| GPT-5.6-sol / internal / initial | 6 | 0.6669 | 0.1008 | 0.0000 | 0.4869 | 0.0714 (6) | 4.5000 (13) |
| Model / context / state | Mapped n | Action F1 | Parameter-name F1 | Exact-item F1 | Order distance | Parameter BLEU (n) | Judge mean (n) |
| GPT-5.6-sol / internal / refined | 6 | 0.6463 | 0.0877 | 0.0000 | 0.5140 | 0.0498 (6) | 4.5000 (13) |
| GPT-5.6-sol / external / initial | 6 | 0.6499 | 0.0854 | 0.0000 | 0.4891 | 0.0485 (6) | 4.5000 (13) |
| GPT-5.6-sol / external / refined | 4 | 0.6349 | 0.1016 | 0.0000 | 0.5022 | 0.0738 (4) | 4.5000 (13) |
| Claude Sonnet-5 / baseline / initial | 3 | 0.6246 | 0.0439 | 0.0000 | 0.5405 | 0.0344 (3) | 4.5000 (13) |
| Claude Sonnet-5 / baseline / refined | 5 | 0.5760 | 0.1186 | 0.0000 | 0.5639 | 0.0986 (5) | 4.4615 (13) |
| Claude Sonnet-5 / internal / initial | 3 | 0.5421 | 0.0980 | 0.0000 | 0.6419 | 0.0949 (3) | 4.5000 (13) |
| Claude Sonnet-5 / internal / refined | 3 | 0.5791 | 0.0856 | 0.0000 | 0.6073 | 0.0648 (3) | 4.5000 (13) |
| Claude Sonnet-5 / external / initial | 5 | 0.5325 | 0.1040 | 0.0000 | 0.6244 | 0.0942 (5) | 4.4615 (13) |
| Claude Sonnet-5 / external / refined | 5 | 0.5463 | 0.1078 | 0.0000 | 0.6020 | 0.0889 (5) | 4.5000 (13) |
| Grok-4.5 / baseline / initial | 4 | 0.5944 | 0.1600 | 0.0380 | 0.5741 | 0.1461 (4) | 4.4583 (12) |
| Grok-4.5 / baseline / refined | 6 | 0.6084 | 0.1412 | 0.0136 | 0.5565 | 0.1121 (6) | 4.5000 (12) |
| Grok-4.5 / internal / initial | 2 | 0.5313 | 0.1187 | 0.0000 | 0.6160 | 0.1106 (2) | 4.3846 (13) |
| Grok-4.5 / internal / refined | 5 | 0.5232 | 0.0712 | 0.0000 | 0.6451 | 0.0696 (5) | 4.5000 (13) |
| Grok-4.5 / external / initial | 5 | 0.5761 | 0.1033 | 0.0148 | 0.5804 | 0.0800 (5) | 4.5000 (13) |
| Grok-4.5 / external / refined | 7 | 0.6142 | 0.1110 | 0.0146 | 0.5646 | 0.0819 (7) | 4.5000 (13) |

**Table F2:**
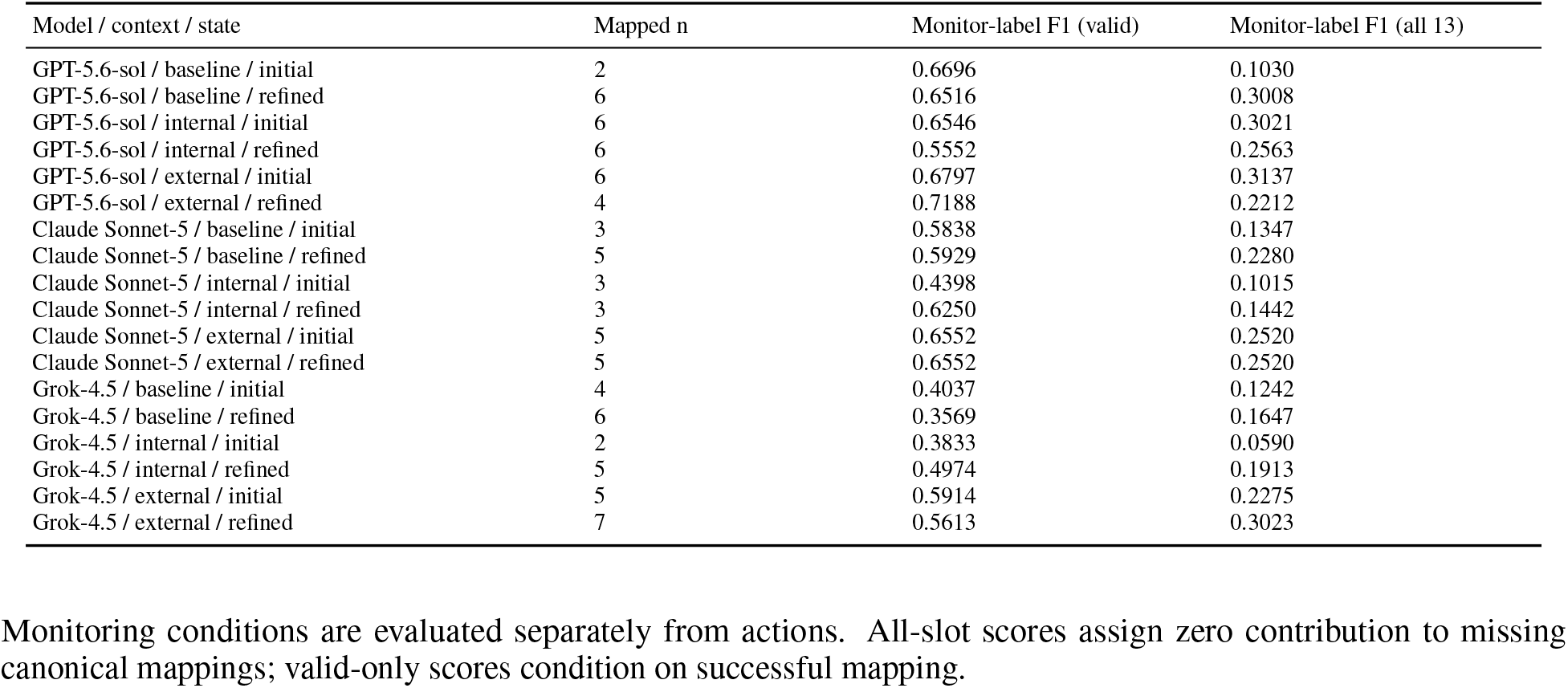
Supplemental monitoring-label agreement.

Monitoring conditions are evaluated separately from actions. All-slot scores assign zero contribution to missing canonical mappings; valid-only scores condition on successful mapping.

**Table F3:** Supplemental task metric inventory.

| Model | Context | Task | Metric | Value |
|---|---|---|---|---|
| GPT-5.6-sol | baseline | PQA | total | 39 |
| GPT-5.6-sol | baseline | PQA | valid | 39 |
| GPT-5.6-sol | baseline | PQA | failed | 0 |
| GPT-5.6-sol | baseline | PQA | failed_rate | 0 |
| GPT-5.6-sol | baseline | PQA | accuracy | 1 |
| GPT-5.6-sol | baseline | PQA | accuracy_all | 1 |
| GPT-5.6-sol | baseline | PQA | brier | 0.000469231 |
| GPT-5.6-sol | baseline | ERR | total | 78 |
| GPT-5.6-sol | baseline | ERR | valid | 78 |
| GPT-5.6-sol | baseline | ERR | failed | 0 |
| GPT-5.6-sol | baseline | ERR | failed_rate | 0 |
| GPT-5.6-sol | baseline | ERR | accuracy | 0.871795 |
| GPT-5.6-sol | baseline | ERR | accuracy_all | 0.871795 |
| GPT-5.6-sol | baseline | ERR | precision | 1 |
| GPT-5.6-sol | baseline | ERR | recall | 0.74359 |
| Model | Context | Task | Metric | Value |
| GPT-5.6-sol | baseline | ERR | f1 | 0.852941 |
| GPT-5.6-sol | baseline | ERR | tp | 29 |
| GPT-5.6-sol | baseline | ERR | fp | 0 |
| GPT-5.6-sol | baseline | ERR | fn | 10 |
| GPT-5.6-sol | baseline | REA-ERR | total | 78 |
| GPT-5.6-sol | baseline | REA-ERR | valid | 78 |
| GPT-5.6-sol | baseline | REA-ERR | failed | 0 |
| GPT-5.6-sol | baseline | REA-ERR | failed_rate | 0 |
| GPT-5.6-sol | baseline | REA-ERR | accuracy | 0.923077 |
| GPT-5.6-sol | baseline | REA-ERR | accuracy_all | 0.923077 |
| GPT-5.6-sol | baseline | REA-ERR | precision | 0.971429 |
| GPT-5.6-sol | baseline | REA-ERR | recall | 0.871795 |
| GPT-5.6-sol | baseline | REA-ERR | f1 | 0.918919 |
| GPT-5.6-sol | baseline | REA-ERR | tp | 34 |
| GPT-5.6-sol | baseline | REA-ERR | fp | 1 |
| GPT-5.6-sol | baseline | REA-ERR | fn | 5 |
| GPT-5.6-sol | baseline | ORD | total | 26 |
| GPT-5.6-sol | baseline | ORD | valid | 26 |
| GPT-5.6-sol | baseline | ORD | failed | 0 |
| GPT-5.6-sol | baseline | ORD | failed_rate | 0 |
| GPT-5.6-sol | baseline | ORD | accuracy | 0.884615 |
| GPT-5.6-sol | baseline | ORD | accuracy_all | 0.884615 |
| GPT-5.6-sol | baseline | ORD | exact_match | 0.884615 |
| GPT-5.6-sol | baseline | ORD | kendall_tau | 0.968254 |
| GPT-5.6-sol | baseline | ORD | pairs | 252 |
| GPT-5.6-sol | baseline | GEN | total | 13 |
| GPT-5.6-sol | baseline | GEN | valid | 13 |
| GPT-5.6-sol | baseline | GEN | failed | 0 |
| GPT-5.6-sol | baseline | GEN | failed_rate | 0 |
| GPT-5.6-sol | baseline | GEN | bleu | 0.234756 |
| GPT-5.6-sol | baseline | GEN | meteor | 0.347756 |
| GPT-5.6-sol | baseline | GEN | rouge1 | 0.477952 |
| GPT-5.6-sol | baseline | GEN | rouge2 | 0.156712 |
| GPT-5.6-sol | baseline | GEN | rougeL | 0.272238 |
| GPT-5.6-sol | baseline | GEN | KW_Precision | 0.346154 |
| GPT-5.6-sol | baseline | GEN | KW_Recall | 0.346154 |
| GPT-5.6-sol | baseline | GEN | KW_F1 | 0.346154 |
| GPT-5.6-sol | baseline | GEN | Step_Recall | 0.551508 |
| GPT-5.6-sol | baseline | GEN | Redundancy_Penalty | 0.454933 |
| GPT-5.6-sol | baseline | GEN | scored_items | 13 |
| GPT-5.6-sol | baseline | GEN | Step_Recall_all | 0.551508 |
| GPT-5.6-sol | baseline | GEN | KW_F1_all | 0.346154 |
| GPT-5.6-sol | baseline | GEN | bleu_all | 0.234756 |
| GPT-5.6-sol | baseline | GEN | meteor_all | 0.347756 |
| GPT-5.6-sol | baseline | GEN | rougeL_all | 0.272238 |
| GPT-5.6-sol | baseline | GEN | Redundancy_Penalty_all | 0.454933 |
| GPT-5.6-sol | baseline | REA-GEN | total | 13 |
| GPT-5.6-sol | baseline | REA-GEN | valid | 13 |
| GPT-5.6-sol | baseline | REA-GEN | failed | 0 |
| GPT-5.6-sol | baseline | REA-GEN | failed_rate | 0 |
| GPT-5.6-sol | baseline | REA-GEN | bleu | 0.205221 |
| GPT-5.6-sol | baseline | REA-GEN | meteor | 0.354998 |
| GPT-5.6-sol | baseline | REA-GEN | rouge1 | 0.451521 |
| GPT-5.6-sol | baseline | REA-GEN | rouge2 | 0.157093 |
| GPT-5.6-sol | baseline | REA-GEN | rougeL | 0.263245 |
| GPT-5.6-sol | baseline | REA-GEN | KW_Precision | 0.317308 |
| GPT-5.6-sol | baseline | REA-GEN | KW_Recall | 0.317308 |
| GPT-5.6-sol | baseline | REA-GEN | KW_F1 | 0.317308 |
| GPT-5.6-sol | baseline | REA-GEN | Step_Recall | 0.521734 |
| GPT-5.6-sol | baseline | REA-GEN | Redundancy_Penalty | 0.359018 |
| GPT-5.6-sol | baseline | REA-GEN | scored_items | 13 |
| GPT-5.6-sol | baseline | REA-GEN | Step_Recall_all | 0.521734 |
| GPT-5.6-sol | baseline | REA-GEN | KW_F1_all | 0.317308 |
| GPT-5.6-sol | baseline | REA-GEN | bleu_all | 0.205221 |
| GPT-5.6-sol | baseline | REA-GEN | meteor_all | 0.354998 |
| GPT-5.6-sol | baseline | REA-GEN | rougeL_all | 0.263245 |
| GPT-5.6-sol | baseline | REA-GEN | Redundancy_Penalty_all | 0.359018 |
| GPT-5.6-sol | internal | PQA | total | 39 |
| GPT-5.6-sol | internal | PQA | valid | 39 |
| GPT-5.6-sol | internal | PQA | failed | 0 |
| GPT-5.6-sol | internal | PQA | failed_rate | 0 |
| GPT-5.6-sol | internal | PQA | accuracy | 0.974359 |
| GPT-5.6-sol | internal | PQA | accuracy_all | 0.974359 |
| GPT-5.6-sol | internal | PQA | brier | 0.0219487 |
| GPT-5.6-sol | internal | ERR | total | 78 |
| GPT-5.6-sol | internal | ERR | valid | 78 |
| GPT-5.6-sol | internal | ERR | failed | 0 |
| GPT-5.6-sol | internal | ERR | failed_rate | 0 |
| GPT-5.6-sol | internal | ERR | accuracy | 0.935897 |
| GPT-5.6-sol | internal | ERR | accuracy_all | 0.935897 |
| GPT-5.6-sol | internal | ERR | precision | 1 |
| GPT-5.6-sol | internal | ERR | recall | 0.871795 |
| GPT-5.6-sol | internal | ERR | f1 | 0.931507 |
| GPT-5.6-sol | internal | ERR | tp | 34 |
| GPT-5.6-sol | internal | ERR | fp | 0 |
| GPT-5.6-sol | internal | ERR | fn | 5 |
| GPT-5.6-sol | internal | REA-ERR | total | 78 |
| GPT-5.6-sol | internal | REA-ERR | valid | 78 |
| GPT-5.6-sol | internal | REA-ERR | failed | 0 |
| GPT-5.6-sol | internal | REA-ERR | failed_rate | 0 |
| GPT-5.6-sol | internal | REA-ERR | accuracy | 0.935897 |
| GPT-5.6-sol | internal | REA-ERR | accuracy_all | 0.935897 |
| GPT-5.6-sol | internal | REA-ERR | precision | 0.972222 |
| GPT-5.6-sol | internal | REA-ERR | recall | 0.897436 |
| GPT-5.6-sol | internal | REA-ERR | f1 | 0.933333 |
| GPT-5.6-sol | internal | REA-ERR | tp | 35 |
| GPT-5.6-sol | internal | REA-ERR | fp | 1 |
| GPT-5.6-sol | internal | REA-ERR | fn | 4 |
| GPT-5.6-sol | internal | ORD | total | 26 |
| GPT-5.6-sol | internal | ORD | valid | 26 |
| GPT-5.6-sol | internal | ORD | failed | 0 |
| GPT-5.6-sol | internal | ORD | failed_rate | 0 |
| GPT-5.6-sol | internal | ORD | accuracy | 0.884615 |
| GPT-5.6-sol | internal | ORD | accuracy_all | 0.884615 |
| GPT-5.6-sol | internal | ORD | exact_match | 0.884615 |
| GPT-5.6-sol | internal | ORD | kendall_tau | 0.928571 |
| GPT-5.6-sol | internal | ORD | pairs | 252 |
| GPT-5.6-sol | internal | GEN | total | 13 |
| GPT-5.6-sol | internal | GEN | valid | 13 |
| GPT-5.6-sol | internal | GEN | failed | 0 |
| GPT-5.6-sol | internal | GEN | failed_rate | 0 |
| GPT-5.6-sol | internal | GEN | bleu | 0.323872 |
| GPT-5.6-sol | internal | GEN | meteor | 0.385137 |
| GPT-5.6-sol | internal | GEN | rouge1 | 0.56042 |
| GPT-5.6-sol | internal | GEN | rouge2 | 0.211977 |
| GPT-5.6-sol | internal | GEN | rougeL | 0.347759 |
| GPT-5.6-sol | internal | GEN | KW_Precision | 0.415865 |
| GPT-5.6-sol | internal | GEN | KW_Recall | 0.415865 |
| GPT-5.6-sol | internal | GEN | KW_F1 | 0.415865 |
| GPT-5.6-sol | internal | GEN | Step_Recall | 0.539147 |
| GPT-5.6-sol | internal | GEN | Redundancy_Penalty | 0.511538 |
| GPT-5.6-sol | internal | GEN | scored_items | 13 |
| GPT-5.6-sol | internal | GEN | Step_Recall_all | 0.539147 |
| GPT-5.6-sol | internal | GEN | KW_F1_all | 0.415865 |
| GPT-5.6-sol | internal | GEN | bleu_all | 0.323872 |
| GPT-5.6-sol | internal | GEN | meteor_all | 0.385137 |
| GPT-5.6-sol | internal | GEN | rougeL_all | 0.347759 |
| GPT-5.6-sol | internal | GEN | Redundancy_Penalty_all | 0.511538 |
| GPT-5.6-sol | internal | REA-GEN | total | 13 |
| GPT-5.6-sol | internal | REA-GEN | valid | 13 |
| GPT-5.6-sol | internal | REA-GEN | failed | 0 |
| GPT-5.6-sol | internal | REA-GEN | failed_rate | 0 |
| GPT-5.6-sol | internal | REA-GEN | bleu | 0.260963 |
| GPT-5.6-sol | internal | REA-GEN | meteor | 0.36031 |
| GPT-5.6-sol | internal | REA-GEN | rouge1 | 0.497647 |
| GPT-5.6-sol | internal | REA-GEN | rouge2 | 0.173646 |
| GPT-5.6-sol | internal | REA-GEN | rougeL | 0.285713 |
| GPT-5.6-sol | internal | REA-GEN | KW_Precision | 0.370192 |
| GPT-5.6-sol | internal | REA-GEN | KW_Recall | 0.370192 |
| GPT-5.6-sol | internal | REA-GEN | KW_F1 | 0.370192 |
| GPT-5.6-sol | internal | REA-GEN | Step_Recall | 0.499966 |
| GPT-5.6-sol | internal | REA-GEN | Redundancy_Penalty | 0.420012 |
| GPT-5.6-sol | internal | REA-GEN | scored_items | 13 |
| GPT-5.6-sol | internal | REA-GEN | Step_Recall_all | 0.499966 |
| GPT-5.6-sol | internal | REA-GEN | KW_F1_all | 0.370192 |
| GPT-5.6-sol | internal | REA-GEN | bleu_all | 0.260963 |
| GPT-5.6-sol | internal | REA-GEN | meteor_all | 0.36031 |
| GPT-5.6-sol | internal | REA-GEN | rougeL_all | 0.285713 |
| GPT-5.6-sol | internal | REA-GEN | Redundancy_Penalty_all | 0.420012 |
| GPT-5.6-sol | external | PQA | total | 39 |
| GPT-5.6-sol | external | PQA | valid | 39 |
| GPT-5.6-sol | external | PQA | failed | 0 |
| GPT-5.6-sol | external | PQA | failed_rate | 0 |
| GPT-5.6-sol | external | PQA | accuracy | 0.974359 |
| GPT-5.6-sol | external | PQA | accuracy_all | 0.974359 |
| GPT-5.6-sol | external | PQA | brier | 0.0150179 |
| GPT-5.6-sol | external | ERR | total | 78 |
| GPT-5.6-sol | external | ERR | valid | 78 |
| GPT-5.6-sol | external | ERR | failed | 0 |
| GPT-5.6-sol | external | ERR | failed_rate | 0 |
| GPT-5.6-sol | external | ERR | accuracy | 0.897436 |
| GPT-5.6-sol | external | ERR | accuracy_all | 0.897436 |
| GPT-5.6-sol | external | ERR | precision | 1 |
| GPT-5.6-sol | external | ERR | recall | 0.794872 |
| GPT-5.6-sol | external | ERR | f1 | 0.885714 |
| GPT-5.6-sol | external | ERR | tp | 31 |
| GPT-5.6-sol | external | ERR | fp | 0 |
| GPT-5.6-sol | external | ERR | fn | 8 |
| GPT-5.6-sol | external | REA-ERR | total | 78 |
| GPT-5.6-sol | external | REA-ERR | valid | 78 |
| GPT-5.6-sol | external | REA-ERR | failed | 0 |
| GPT-5.6-sol | external | REA-ERR | failed_rate | 0 |
| GPT-5.6-sol | external | REA-ERR | accuracy | 0.923077 |
| GPT-5.6-sol | external | REA-ERR | accuracy_all | 0.923077 |
| GPT-5.6-sol | external | REA-ERR | precision | 1 |
| GPT-5.6-sol | external | REA-ERR | recall | 0.846154 |
| GPT-5.6-sol | external | REA-ERR | f1 | 0.916667 |
| GPT-5.6-sol | external | REA-ERR | tp | 33 |
| GPT-5.6-sol | external | REA-ERR | fp | 0 |
| GPT-5.6-sol | external | REA-ERR | fn | 6 |
| GPT-5.6-sol | external | ORD | total | 26 |
| GPT-5.6-sol | external | ORD | valid | 26 |
| GPT-5.6-sol | external | ORD | failed | 0 |
| GPT-5.6-sol | external | ORD | failed_rate | 0 |
| GPT-5.6-sol | external | ORD | accuracy | 0.807692 |
| GPT-5.6-sol | external | ORD | accuracy_all | 0.807692 |
| GPT-5.6-sol | external | ORD | exact_match | 0.807692 |
| GPT-5.6-sol | external | ORD | kendall_tau | 0.888889 |
| GPT-5.6-sol | external | ORD | pairs | 252 |
| GPT-5.6-sol | external | GEN | total | 13 |
| GPT-5.6-sol | external | GEN | valid | 13 |
| GPT-5.6-sol | external | GEN | failed | 0 |
| GPT-5.6-sol | external | GEN | failed_rate | 0 |
| GPT-5.6-sol | external | GEN | bleu | 0.241292 |
| GPT-5.6-sol | external | GEN | meteor | 0.361896 |
| GPT-5.6-sol | external | GEN | rouge1 | 0.488733 |
| GPT-5.6-sol | external | GEN | rouge2 | 0.170372 |
| GPT-5.6-sol | external | GEN | rougeL | 0.294493 |
| GPT-5.6-sol | external | GEN | KW_Precision | 0.355769 |
| GPT-5.6-sol | external | GEN | KW_Recall | 0.355769 |
| GPT-5.6-sol | external | GEN | KW_F1 | 0.355769 |
| GPT-5.6-sol | external | GEN | Step_Recall | 0.555941 |
| GPT-5.6-sol | external | GEN | Redundancy_Penalty | 0.450973 |
| GPT-5.6-sol | external | GEN | scored_items | 13 |
| GPT-5.6-sol | external | GEN | Step_Recall_all | 0.555941 |
| GPT-5.6-sol | external | GEN | KW_F1_all | 0.355769 |
| GPT-5.6-sol | external | GEN | bleu_all | 0.241292 |
| GPT-5.6-sol | external | GEN | meteor_all | 0.361896 |
| GPT-5.6-sol | external | GEN | rougeL_all | 0.294493 |
| GPT-5.6-sol | external | GEN | Redundancy_Penalty_all | 0.450973 |
| GPT-5.6-sol | external | REA-GEN | total | 13 |
| GPT-5.6-sol | external | REA-GEN | valid | 13 |
| GPT-5.6-sol | external | REA-GEN | failed | 0 |
| GPT-5.6-sol | external | REA-GEN | failed_rate | 0 |
| GPT-5.6-sol | external | REA-GEN | bleu | 0.178169 |
| GPT-5.6-sol | external | REA-GEN | meteor | 0.313562 |
| GPT-5.6-sol | external | REA-GEN | rouge1 | 0.41869 |
| GPT-5.6-sol | external | REA-GEN | rouge2 | 0.128769 |
| GPT-5.6-sol | external | REA-GEN | rougeL | 0.234609 |
| GPT-5.6-sol | external | REA-GEN | KW_Precision | 0.31851 |
| GPT-5.6-sol | external | REA-GEN | KW_Recall | 0.31851 |
| GPT-5.6-sol | external | REA-GEN | KW_F1 | 0.31851 |
| GPT-5.6-sol | external | REA-GEN | Step_Recall | 0.489434 |
| GPT-5.6-sol | external | REA-GEN | Redundancy_Penalty | 0.356053 |
| GPT-5.6-sol | external | REA-GEN | scored_items | 13 |
| GPT-5.6-sol | external | REA-GEN | Step_Recall_all | 0.489434 |
| GPT-5.6-sol | external | REA-GEN | KW_F1_all | 0.31851 |
| GPT-5.6-sol | external | REA-GEN | bleu_all | 0.178169 |
| GPT-5.6-sol | external | REA-GEN | meteor_all | 0.313562 |
| GPT-5.6-sol | external | REA-GEN | rougeL_all | 0.234609 |
| GPT-5.6-sol | external | REA-GEN | Redundancy_Penalty_all | 0.356053 |
| Claude Sonnet-5 | baseline | PQA | total | 39 |
| Claude Sonnet-5 | baseline | PQA | valid | 39 |
| Claude Sonnet-5 | baseline | PQA | failed | 0 |
| Claude Sonnet-5 | baseline | PQA | failed_rate | 0 |
| Claude Sonnet-5 | baseline | PQA | accuracy | 0.974359 |
| Claude Sonnet-5 | baseline | PQA | accuracy_all | 0.974359 |
| Claude Sonnet-5 | baseline | PQA | brier | 0.0221179 |
| Claude Sonnet-5 | baseline | ERR | total | 78 |
| Claude Sonnet-5 | baseline | ERR | valid | 78 |
| Claude Sonnet-5 | baseline | ERR | failed | 0 |
| Claude Sonnet-5 | baseline | ERR | failed_rate | 0 |
| Claude Sonnet-5 | baseline | ERR | accuracy | 0.782051 |
| Claude Sonnet-5 | baseline | ERR | accuracy_all | 0.782051 |
| Claude Sonnet-5 | baseline | ERR | precision | 0.789474 |
| Claude Sonnet-5 | baseline | ERR | recall | 0.769231 |
| Claude Sonnet-5 | baseline | ERR | f1 | 0.779221 |
| Claude Sonnet-5 | baseline | ERR | tp | 30 |
| Claude Sonnet-5 | baseline | ERR | fp | 8 |
| Claude Sonnet-5 | baseline | ERR | fn | 9 |
| Claude Sonnet-5 | baseline | REA-ERR | total | 78 |
| Claude Sonnet-5 | baseline | REA-ERR | valid | 78 |
| Claude Sonnet-5 | baseline | REA-ERR | failed | 0 |
| Claude Sonnet-5 | baseline | REA-ERR | failed_rate | 0 |
| Claude Sonnet-5 | baseline | REA-ERR | accuracy | 0.846154 |
| Claude Sonnet-5 | baseline | REA-ERR | accuracy_all | 0.846154 |
| Claude Sonnet-5 | baseline | REA-ERR | precision | 0.935484 |
| Claude Sonnet-5 | baseline | REA-ERR | recall | 0.74359 |
| Claude Sonnet-5 | baseline | REA-ERR | f1 | 0.828571 |
| Claude Sonnet-5 | baseline | REA-ERR | tp | 29 |
| Claude Sonnet-5 | baseline | REA-ERR | fp | 2 |
| Claude Sonnet-5 | baseline | REA-ERR | fn | 10 |
| Claude Sonnet-5 | baseline | ORD | total | 26 |
| Claude Sonnet-5 | baseline | ORD | valid | 26 |
| Claude Sonnet-5 | baseline | ORD | failed | 0 |
| Claude Sonnet-5 | baseline | ORD | failed_rate | 0 |
| Claude Sonnet-5 | baseline | ORD | accuracy | 0.730769 |
| Claude Sonnet-5 | baseline | ORD | accuracy_all | 0.730769 |
| Claude Sonnet-5 | baseline | ORD | exact_match | 0.730769 |
| Claude Sonnet-5 | baseline | ORD | kendall_tau | 0.936508 |
| Claude Sonnet-5 | baseline | ORD | pairs | 252 |
| Claude Sonnet-5 | baseline | GEN | total | 13 |
| Claude Sonnet-5 | baseline | GEN | valid | 13 |
| Claude Sonnet-5 | baseline | GEN | failed | 0 |
| Claude Sonnet-5 | baseline | GEN | failed_rate | 0 |
| Claude Sonnet-5 | baseline | GEN | bleu | 0.208827 |
| Claude Sonnet-5 | baseline | GEN | meteor | 0.307588 |
| Claude Sonnet-5 | baseline | GEN | rouge1 | 0.459355 |
| Claude Sonnet-5 | baseline | GEN | rouge2 | 0.134822 |
| Claude Sonnet-5 | baseline | GEN | rougeL | 0.254241 |
| Claude Sonnet-5 | baseline | GEN | KW_Precision | 0.338942 |
| Claude Sonnet-5 | baseline | GEN | KW_Recall | 0.338942 |
| Claude Sonnet-5 | baseline | GEN | KW_F1 | 0.338942 |
| Claude Sonnet-5 | baseline | GEN | Step_Recall | 0.412278 |
| Claude Sonnet-5 | baseline | GEN | Redundancy_Penalty | 0.299826 |
| Claude Sonnet-5 | baseline | GEN | scored_items | 13 |
| Claude Sonnet-5 | baseline | GEN | Step_Recall_all | 0.412278 |
| Claude Sonnet-5 | baseline | GEN | KW_F1_all | 0.338942 |
| Claude Sonnet-5 | baseline | GEN | bleu_all | 0.208827 |
| Claude Sonnet-5 | baseline | GEN | meteor_all | 0.307588 |
| Claude Sonnet-5 | baseline | GEN | rougeL_all | 0.254241 |
| Claude Sonnet-5 | baseline | GEN | Redundancy_Penalty_all | 0.299826 |
| Claude Sonnet-5 | baseline | REA-GEN | total | 13 |
| Claude Sonnet-5 | baseline | REA-GEN | valid | 13 |
| Claude Sonnet-5 | baseline | REA-GEN | failed | 0 |
| Claude Sonnet-5 | baseline | REA-GEN | failed_rate | 0 |
| Claude Sonnet-5 | baseline | REA-GEN | bleu | 0.210032 |
| Claude Sonnet-5 | baseline | REA-GEN | meteor | 0.318139 |
| Claude Sonnet-5 | baseline | REA-GEN | rouge1 | 0.464915 |
| Claude Sonnet-5 | baseline | REA-GEN | rouge2 | 0.144338 |
| Claude Sonnet-5 | baseline | REA-GEN | rougeL | 0.259752 |
| Claude Sonnet-5 | baseline | REA-GEN | KW_Precision | 0.352163 |
| Claude Sonnet-5 | baseline | REA-GEN | KW_Recall | 0.352163 |
| Claude Sonnet-5 | baseline | REA-GEN | KW_F1 | 0.352163 |
| Claude Sonnet-5 | baseline | REA-GEN | Step_Recall | 0.360887 |
| Claude Sonnet-5 | baseline | REA-GEN | Redundancy_Penalty | 0.347003 |
| Claude Sonnet-5 | baseline | REA-GEN | scored_items | 13 |
| Claude Sonnet-5 | baseline | REA-GEN | Step_Recall_all | 0.360887 |
| Claude Sonnet-5 | baseline | REA-GEN | KW_F1_all | 0.352163 |
| Claude Sonnet-5 | baseline | REA-GEN | bleu_all | 0.210032 |
| Claude Sonnet-5 | baseline | REA-GEN | meteor_all | 0.318139 |
| Claude Sonnet-5 | baseline | REA-GEN | rougeL_all | 0.259752 |
| Claude Sonnet-5 | baseline | REA-GEN | Redundancy_Penalty_all | 0.347003 |
| Claude Sonnet-5 | internal | PQA | total | 39 |
| Claude Sonnet-5 | internal | PQA | valid | 39 |
| Claude Sonnet-5 | internal | PQA | failed | 0 |
| Claude Sonnet-5 | internal | PQA | failed_rate | 0 |
| Claude Sonnet-5 | internal | PQA | accuracy | 0.974359 |
| Claude Sonnet-5 | internal | PQA | accuracy_all | 0.974359 |
| Claude Sonnet-5 | internal | PQA | brier | 0.00963077 |
| Claude Sonnet-5 | internal | ERR | total | 78 |
| Claude Sonnet-5 | internal | ERR | valid | 78 |
| Claude Sonnet-5 | internal | ERR | failed | 0 |
| Claude Sonnet-5 | internal | ERR | failed_rate | 0 |
| Claude Sonnet-5 | internal | ERR | accuracy | 0.884615 |
| Claude Sonnet-5 | internal | ERR | accuracy_all | 0.884615 |
| Claude Sonnet-5 | internal | ERR | precision | 0.840909 |
| Claude Sonnet-5 | internal | ERR | recall | 0.948718 |
| Claude Sonnet-5 | internal | ERR | f1 | 0.891566 |
| Claude Sonnet-5 | internal | ERR | tp | 37 |
| Claude Sonnet-5 | internal | ERR | fp | 7 |
| Claude Sonnet-5 | internal | ERR | fn | 2 |
| Claude Sonnet-5 | internal | REA-ERR | total | 78 |
| Claude Sonnet-5 | internal | REA-ERR | valid | 78 |
| Claude Sonnet-5 | internal | REA-ERR | failed | 0 |
| Claude Sonnet-5 | internal | REA-ERR | failed_rate | 0 |
| Claude Sonnet-5 | internal | REA-ERR | accuracy | 0.910256 |
| Claude Sonnet-5 | internal | REA-ERR | accuracy_all | 0.910256 |
| Claude Sonnet-5 | internal | REA-ERR | precision | 0.921053 |
| Claude Sonnet-5 | internal | REA-ERR | recall | 0.897436 |
| Claude Sonnet-5 | internal | REA-ERR | f1 | 0.909091 |
| Claude Sonnet-5 | internal | REA-ERR | tp | 35 |
| Claude Sonnet-5 | internal | REA-ERR | fp | 3 |
| Claude Sonnet-5 | internal | REA-ERR | fn | 4 |
| Claude Sonnet-5 | internal | ORD | total | 26 |
| Claude Sonnet-5 | internal | ORD | valid | 26 |
| Claude Sonnet-5 | internal | ORD | failed | 0 |
| Claude Sonnet-5 | internal | ORD | failed_rate | 0 |
| Claude Sonnet-5 | internal | ORD | accuracy | 0.807692 |
| Claude Sonnet-5 | internal | ORD | accuracy_all | 0.807692 |
| Claude Sonnet-5 | internal | ORD | exact_match | 0.807692 |
| Claude Sonnet-5 | internal | ORD | kendall_tau | 0.904762 |
| Claude Sonnet-5 | internal | ORD | pairs | 252 |
| Claude Sonnet-5 | internal | GEN | total | 13 |
| Claude Sonnet-5 | internal | GEN | valid | 13 |
| Claude Sonnet-5 | internal | GEN | failed | 0 |
| Claude Sonnet-5 | internal | GEN | failed_rate | 0 |
| Claude Sonnet-5 | internal | GEN | bleu | 0.362839 |
| Claude Sonnet-5 | internal | GEN | meteor | 0.412202 |
| Claude Sonnet-5 | internal | GEN | rouge1 | 0.609555 |
| Claude Sonnet-5 | internal | GEN | rouge2 | 0.26442 |
| Claude Sonnet-5 | internal | GEN | rougeL | 0.381667 |
| Claude Sonnet-5 | internal | GEN | KW_Precision | 0.496394 |
| Claude Sonnet-5 | internal | GEN | KW_Recall | 0.496394 |
| Claude Sonnet-5 | internal | GEN | KW_F1 | 0.496394 |
| Claude Sonnet-5 | internal | GEN | Step_Recall | 0.358061 |
| Claude Sonnet-5 | internal | GEN | Redundancy_Penalty | 0.353012 |
| Claude Sonnet-5 | internal | GEN | scored_items | 13 |
| Claude Sonnet-5 | internal | GEN | Step_Recall_all | 0.358061 |
| Claude Sonnet-5 | internal | GEN | KW_F1_all | 0.496394 |
| Claude Sonnet-5 | internal | GEN | bleu_all | 0.362839 |
| Claude Sonnet-5 | internal | GEN | meteor_all | 0.412202 |
| Claude Sonnet-5 | internal | GEN | rougeL_all | 0.381667 |
| Claude Sonnet-5 | internal | GEN | Redundancy_Penalty_all | 0.353012 |
| Claude Sonnet-5 | internal | REA-GEN | total | 13 |
| Claude Sonnet-5 | internal | REA-GEN | valid | 13 |
| Claude Sonnet-5 | internal | REA-GEN | failed | 0 |
| Claude Sonnet-5 | internal | REA-GEN | failed_rate | 0 |
| Claude Sonnet-5 | internal | REA-GEN | bleu | 0.336179 |
| Claude Sonnet-5 | internal | REA-GEN | meteor | 0.40698 |
| Claude Sonnet-5 | internal | REA-GEN | rouge1 | 0.572661 |
| Claude Sonnet-5 | internal | REA-GEN | rouge2 | 0.236242 |
| Claude Sonnet-5 | internal | REA-GEN | rougeL | 0.362385 |
| Claude Sonnet-5 | internal | REA-GEN | KW_Precision | 0.457933 |
| Claude Sonnet-5 | internal | REA-GEN | KW_Recall | 0.457933 |
| Claude Sonnet-5 | internal | REA-GEN | KW_F1 | 0.457933 |
| Claude Sonnet-5 | internal | REA-GEN | Step_Recall | 0.599844 |
| Claude Sonnet-5 | internal | REA-GEN | Redundancy_Penalty | 0.473548 |
| Claude Sonnet-5 | internal | REA-GEN | scored_items | 13 |
| Claude Sonnet-5 | internal | REA-GEN | Step_Recall_all | 0.599844 |
| Claude Sonnet-5 | internal | REA-GEN | KW_F1_all | 0.457933 |
| Claude Sonnet-5 | internal | REA-GEN | bleu_all | 0.336179 |
| Claude Sonnet-5 | internal | REA-GEN | meteor_all | 0.40698 |
| Claude Sonnet-5 | internal | REA-GEN | rougeL_all | 0.362385 |
| Claude Sonnet-5 | internal | REA-GEN | Redundancy_Penalty_all | 0.473548 |
| Claude Sonnet-5 | external | PQA | total | 39 |
| Claude Sonnet-5 | external | PQA | valid | 39 |
| Claude Sonnet-5 | external | PQA | failed | 0 |
| Claude Sonnet-5 | external | PQA | failed_rate | 0 |
| Claude Sonnet-5 | external | PQA | accuracy | 0.974359 |
| Claude Sonnet-5 | external | PQA | accuracy_all | 0.974359 |
| Claude Sonnet-5 | external | PQA | brier | 0.0214359 |
| Claude Sonnet-5 | external | ERR | total | 78 |
| Claude Sonnet-5 | external | ERR | valid | 78 |
| Claude Sonnet-5 | external | ERR | failed | 0 |
| Claude Sonnet-5 | external | ERR | failed_rate | 0 |
| Claude Sonnet-5 | external | ERR | accuracy | 0.846154 |
| Claude Sonnet-5 | external | ERR | accuracy_all | 0.846154 |
| Claude Sonnet-5 | external | ERR | precision | 0.864865 |
| Claude Sonnet-5 | external | ERR | recall | 0.820513 |
| Claude Sonnet-5 | external | ERR | f1 | 0.842105 |
| Claude Sonnet-5 | external | ERR | tp | 32 |
| Claude Sonnet-5 | external | ERR | fp | 5 |
| Claude Sonnet-5 | external | ERR | fn | 7 |
| Claude Sonnet-5 | external | REA-ERR | total | 78 |
| Claude Sonnet-5 | external | REA-ERR | valid | 78 |
| Claude Sonnet-5 | external | REA-ERR | failed | 0 |
| Claude Sonnet-5 | external | REA-ERR | failed_rate | 0 |
| Claude Sonnet-5 | external | REA-ERR | accuracy | 0.910256 |
| Claude Sonnet-5 | external | REA-ERR | accuracy_all | 0.910256 |
| Claude Sonnet-5 | external | REA-ERR | precision | 0.944444 |
| Claude Sonnet-5 | external | REA-ERR | recall | 0.871795 |
| Claude Sonnet-5 | external | REA-ERR | f1 | 0.906667 |
| Claude Sonnet-5 | external | REA-ERR | tp | 34 |
| Claude Sonnet-5 | external | REA-ERR | fp | 2 |
| Claude Sonnet-5 | external | REA-ERR | fn | 5 |
| Claude Sonnet-5 | external | ORD | total | 26 |
| Claude Sonnet-5 | external | ORD | valid | 26 |
| Claude Sonnet-5 | external | ORD | failed | 0 |
| Claude Sonnet-5 | external | ORD | failed_rate | 0 |
| Claude Sonnet-5 | external | ORD | accuracy | 0.807692 |
| Claude Sonnet-5 | external | ORD | accuracy_all | 0.807692 |
| Claude Sonnet-5 | external | ORD | exact_match | 0.807692 |
| Claude Sonnet-5 | external | ORD | kendall_tau | 0.944444 |
| Claude Sonnet-5 | external | ORD | pairs | 252 |
| Claude Sonnet-5 | external | GEN | total | 13 |
| Claude Sonnet-5 | external | GEN | valid | 13 |
| Claude Sonnet-5 | external | GEN | failed | 0 |
| Claude Sonnet-5 | external | GEN | failed_rate | 0 |
| Claude Sonnet-5 | external | GEN | bleu | 0.242813 |
| Claude Sonnet-5 | external | GEN | meteor | 0.341499 |
| Claude Sonnet-5 | external | GEN | rouge1 | 0.496498 |
| Claude Sonnet-5 | external | GEN | rouge2 | 0.166973 |
| Claude Sonnet-5 | external | GEN | rougeL | 0.283642 |
| Claude Sonnet-5 | external | GEN | KW_Precision | 0.372596 |
| Claude Sonnet-5 | external | GEN | KW_Recall | 0.372596 |
| Claude Sonnet-5 | external | GEN | KW_F1 | 0.372596 |
| Claude Sonnet-5 | external | GEN | Step_Recall | 0.416499 |
| Claude Sonnet-5 | external | GEN | Redundancy_Penalty | 0.421598 |
| Claude Sonnet-5 | external | GEN | scored_items | 13 |
| Claude Sonnet-5 | external | GEN | Step_Recall_all | 0.416499 |
| Claude Sonnet-5 | external | GEN | KW_F1_all | 0.372596 |
| Claude Sonnet-5 | external | GEN | bleu_all | 0.242813 |
| Claude Sonnet-5 | external | GEN | meteor_all | 0.341499 |
| Claude Sonnet-5 | external | GEN | rougeL_all | 0.283642 |
| Claude Sonnet-5 | external | GEN | Redundancy_Penalty_all | 0.421598 |
| Claude Sonnet-5 | external | REA-GEN | total | 13 |
| Claude Sonnet-5 | external | REA-GEN | valid | 13 |
| Claude Sonnet-5 | external | REA-GEN | failed | 0 |
| Claude Sonnet-5 | external | REA-GEN | failed_rate | 0 |
| Claude Sonnet-5 | external | REA-GEN | bleu | 0.209231 |
| Claude Sonnet-5 | external | REA-GEN | meteor | 0.330024 |
| Claude Sonnet-5 | external | REA-GEN | rouge1 | 0.459894 |
| Claude Sonnet-5 | external | REA-GEN | rouge2 | 0.145179 |
| Claude Sonnet-5 | external | REA-GEN | rougeL | 0.255508 |
| Claude Sonnet-5 | external | REA-GEN | KW_Precision | 0.334135 |
| Claude Sonnet-5 | external | REA-GEN | KW_Recall | 0.334135 |
| Claude Sonnet-5 | external | REA-GEN | KW_F1 | 0.334135 |
| Claude Sonnet-5 | external | REA-GEN | Step_Recall | 0.383023 |
| Claude Sonnet-5 | external | REA-GEN | Redundancy_Penalty | 0.31001 |
| Claude Sonnet-5 | external | REA-GEN | scored_items | 13 |
| Claude Sonnet-5 | external | REA-GEN | Step_Recall_all | 0.383023 |
| Claude Sonnet-5 | external | REA-GEN | KW_F1_all | 0.334135 |
| Claude Sonnet-5 | external | REA-GEN | bleu_all | 0.209231 |
| Claude Sonnet-5 | external | REA-GEN | meteor_all | 0.330024 |
| Claude Sonnet-5 | external | REA-GEN | rougeL_all | 0.255508 |
| Claude Sonnet-5 | external | REA-GEN | Redundancy_Penalty_all | 0.31001 |
| Grok-4.5 | baseline | PQA | total | 39 |
| Grok-4.5 | baseline | PQA | valid | 39 |
| Grok-4.5 | baseline | PQA | failed | 0 |
| Grok-4.5 | baseline | PQA | failed_rate | 0 |
| Grok-4.5 | baseline | PQA | accuracy | 0.974359 |
| Grok-4.5 | baseline | PQA | accuracy_all | 0.974359 |
| Grok-4.5 | baseline | PQA | brier | 0.0284615 |
| Grok-4.5 | baseline | ERR | total | 78 |
| Grok-4.5 | baseline | ERR | valid | 78 |
| Grok-4.5 | baseline | ERR | failed | 0 |
| Grok-4.5 | baseline | ERR | failed_rate | 0 |
| Grok-4.5 | baseline | ERR | accuracy | 0.910256 |
| Grok-4.5 | baseline | ERR | accuracy_all | 0.910256 |
| Grok-4.5 | baseline | ERR | precision | 0.921053 |
| Grok-4.5 | baseline | ERR | recall | 0.897436 |
| Grok-4.5 | baseline | ERR | f1 | 0.909091 |
| Grok-4.5 | baseline | ERR | tp | 35 |
| Grok-4.5 | baseline | ERR | fp | 3 |
| Grok-4.5 | baseline | ERR | fn | 4 |
| Grok-4.5 | baseline | REA-ERR | total | 78 |
| Grok-4.5 | baseline | REA-ERR | valid | 78 |
| Grok-4.5 | baseline | REA-ERR | failed | 0 |
| Grok-4.5 | baseline | REA-ERR | failed_rate | 0 |
| Grok-4.5 | baseline | REA-ERR | accuracy | 0.923077 |
| Grok-4.5 | baseline | REA-ERR | accuracy_all | 0.923077 |
| Grok-4.5 | baseline | REA-ERR | precision | 1 |
| Grok-4.5 | baseline | REA-ERR | recall | 0.846154 |
| Grok-4.5 | baseline | REA-ERR | f1 | 0.916667 |
| Grok-4.5 | baseline | REA-ERR | tp | 33 |
| Grok-4.5 | baseline | REA-ERR | fp | 0 |
| Grok-4.5 | baseline | REA-ERR | fn | 6 |
| Grok-4.5 | baseline | ORD | total | 26 |
| Grok-4.5 | baseline | ORD | valid | 26 |
| Grok-4.5 | baseline | ORD | failed | 0 |
| Grok-4.5 | baseline | ORD | failed_rate | 0 |
| Grok-4.5 | baseline | ORD | accuracy | 0.923077 |
| Grok-4.5 | baseline | ORD | accuracy_all | 0.923077 |
| Grok-4.5 | baseline | ORD | exact_match | 0.923077 |
| Grok-4.5 | baseline | ORD | kendall_tau | 0.960317 |
| Grok-4.5 | baseline | ORD | pairs | 252 |
| Grok-4.5 | baseline | GEN | total | 13 |
| Grok-4.5 | baseline | GEN | valid | 13 |
| Grok-4.5 | baseline | GEN | failed | 0 |
| Grok-4.5 | baseline | GEN | failed_rate | 0 |
| Grok-4.5 | baseline | GEN | bleu | 0.277418 |
| Grok-4.5 | baseline | GEN | meteor | 0.328974 |
| Grok-4.5 | baseline | GEN | rouge1 | 0.523168 |
| Grok-4.5 | baseline | GEN | rouge2 | 0.162694 |
| Grok-4.5 | baseline | GEN | rougeL | 0.291379 |
| Grok-4.5 | baseline | GEN | KW_Precision | 0.390625 |
| Grok-4.5 | baseline | GEN | KW_Recall | 0.390625 |
| Grok-4.5 | baseline | GEN | KW_F1 | 0.390625 |
| Grok-4.5 | baseline | GEN | Step_Recall | 0.467193 |
| Grok-4.5 | baseline | GEN | Redundancy_Penalty | 0.440373 |
| Grok-4.5 | baseline | GEN | scored_items | 13 |
| Grok-4.5 | baseline | GEN | Step_Recall_all | 0.467193 |
| Grok-4.5 | baseline | GEN | KW_F1_all | 0.390625 |
| Grok-4.5 | baseline | GEN | bleu_all | 0.277418 |
| Grok-4.5 | baseline | GEN | meteor_all | 0.328974 |
| Grok-4.5 | baseline | GEN | rougeL_all | 0.291379 |
| Grok-4.5 | baseline | GEN | Redundancy_Penalty_all | 0.440373 |
| Grok-4.5 | baseline | REA-GEN | total | 13 |
| Grok-4.5 | baseline | REA-GEN | valid | 13 |
| Grok-4.5 | baseline | REA-GEN | failed | 0 |
| Grok-4.5 | baseline | REA-GEN | failed_rate | 0 |
| Grok-4.5 | baseline | REA-GEN | bleu | 0.242324 |
| Grok-4.5 | baseline | REA-GEN | meteor | 0.32399 |
| Grok-4.5 | baseline | REA-GEN | rouge1 | 0.501347 |
| Grok-4.5 | baseline | REA-GEN | rouge2 | 0.159542 |
| Grok-4.5 | baseline | REA-GEN | rougeL | 0.277919 |
| Grok-4.5 | baseline | REA-GEN | KW_Precision | 0.370192 |
| Grok-4.5 | baseline | REA-GEN | KW_Recall | 0.370192 |
| Grok-4.5 | baseline | REA-GEN | KW_F1 | 0.370192 |
| Grok-4.5 | baseline | REA-GEN | Step_Recall | 0.449954 |
| Grok-4.5 | baseline | REA-GEN | Redundancy_Penalty | 0.403344 |
| Grok-4.5 | baseline | REA-GEN | scored_items | 13 |
| Grok-4.5 | baseline | REA-GEN | Step_Recall_all | 0.449954 |
| Grok-4.5 | baseline | REA-GEN | KW_F1_all | 0.370192 |
| Grok-4.5 | baseline | REA-GEN | bleu_all | 0.242324 |
| Grok-4.5 | baseline | REA-GEN | meteor_all | 0.32399 |
| Grok-4.5 | baseline | REA-GEN | rougeL_all | 0.277919 |
| Grok-4.5 | baseline | REA-GEN | Redundancy_Penalty_all | 0.403344 |
| Grok-4.5 | internal | PQA | total | 39 |
| Grok-4.5 | internal | PQA | valid | 39 |
| Grok-4.5 | internal | PQA | failed | 0 |
| Grok-4.5 | internal | PQA | failed_rate | 0 |
| Grok-4.5 | internal | PQA | accuracy | 0.974359 |
| Grok-4.5 | internal | PQA | accuracy_all | 0.974359 |
| Grok-4.5 | internal | PQA | brier | 0.0116667 |
| Grok-4.5 | internal | ERR | total | 78 |
| Grok-4.5 | internal | ERR | valid | 78 |
| Grok-4.5 | internal | ERR | failed | 0 |
| Grok-4.5 | internal | ERR | failed_rate | 0 |
| Grok-4.5 | internal | ERR | accuracy | 0.935897 |
| Grok-4.5 | internal | ERR | accuracy_all | 0.935897 |
| Grok-4.5 | internal | ERR | precision | 0.904762 |
| Grok-4.5 | internal | ERR | recall | 0.974359 |
| Grok-4.5 | internal | ERR | f1 | 0.938272 |
| Grok-4.5 | internal | ERR | tp | 38 |
| Grok-4.5 | internal | ERR | fp | 4 |
| Grok-4.5 | internal | ERR | fn | 1 |
| Grok-4.5 | internal | REA-ERR | total | 78 |
| Grok-4.5 | internal | REA-ERR | valid | 78 |
| Grok-4.5 | internal | REA-ERR | failed | 0 |
| Grok-4.5 | internal | REA-ERR | failed_rate | 0 |
| Grok-4.5 | internal | REA-ERR | accuracy | 0.935897 |
| Grok-4.5 | internal | REA-ERR | accuracy_all | 0.935897 |
| Grok-4.5 | internal | REA-ERR | precision | 0.972222 |
| Grok-4.5 | internal | REA-ERR | recall | 0.897436 |
| Grok-4.5 | internal | REA-ERR | f1 | 0.933333 |
| Grok-4.5 | internal | REA-ERR | tp | 35 |
| Grok-4.5 | internal | REA-ERR | fp | 1 |
| Grok-4.5 | internal | REA-ERR | fn | 4 |
| Grok-4.5 | internal | ORD | total | 26 |
| Grok-4.5 | internal | ORD | valid | 26 |
| Grok-4.5 | internal | ORD | failed | 0 |
| Grok-4.5 | internal | ORD | failed_rate | 0 |
| Grok-4.5 | internal | ORD | accuracy | 0.884615 |
| Grok-4.5 | internal | ORD | accuracy_all | 0.884615 |
| Grok-4.5 | internal | ORD | exact_match | 0.884615 |
| Grok-4.5 | internal | ORD | kendall_tau | 0.928571 |
| Grok-4.5 | internal | ORD | pairs | 252 |
| Grok-4.5 | internal | GEN | total | 13 |
| Grok-4.5 | internal | GEN | valid | 13 |
| Grok-4.5 | internal | GEN | failed | 0 |
| Grok-4.5 | internal | GEN | failed_rate | 0 |
| Grok-4.5 | internal | GEN | bleu | 0.39706 |
| Grok-4.5 | internal | GEN | meteor | 0.406777 |
| Grok-4.5 | internal | GEN | rouge1 | 0.622379 |
| Grok-4.5 | internal | GEN | rouge2 | 0.315963 |
| Grok-4.5 | internal | GEN | rougeL | 0.444244 |
| Grok-4.5 | internal | GEN | KW_Precision | 0.50601 |
| Grok-4.5 | internal | GEN | KW_Recall | 0.50601 |
| Grok-4.5 | internal | GEN | KW_F1 | 0.50601 |
| Grok-4.5 | internal | GEN | Step_Recall | 0.611771 |
| Grok-4.5 | internal | GEN | Redundancy_Penalty | 0.631633 |
| Grok-4.5 | internal | GEN | scored_items | 13 |
| Grok-4.5 | internal | GEN | Step_Recall_all | 0.611771 |
| Grok-4.5 | internal | GEN | KW_F1_all | 0.50601 |
| Grok-4.5 | internal | GEN | bleu_all | 0.39706 |
| Grok-4.5 | internal | GEN | meteor_all | 0.406777 |
| Grok-4.5 | internal | GEN | rougeL_all | 0.444244 |
| Grok-4.5 | internal | GEN | Redundancy_Penalty_all | 0.631633 |
| Grok-4.5 | internal | REA-GEN | total | 13 |
| Grok-4.5 | internal | REA-GEN | valid | 13 |
| Grok-4.5 | internal | REA-GEN | failed | 0 |
| Grok-4.5 | internal | REA-GEN | failed_rate | 0 |
| Grok-4.5 | internal | REA-GEN | bleu | 0.40421 |
| Grok-4.5 | internal | REA-GEN | meteor | 0.414841 |
| Grok-4.5 | internal | REA-GEN | rouge1 | 0.621211 |
| Grok-4.5 | internal | REA-GEN | rouge2 | 0.308675 |
| Grok-4.5 | internal | REA-GEN | rougeL | 0.432305 |
| Grok-4.5 | internal | REA-GEN | KW_Precision | 0.497596 |
| Grok-4.5 | internal | REA-GEN | KW_Recall | 0.497596 |
| Grok-4.5 | internal | REA-GEN | KW_F1 | 0.497596 |
| Grok-4.5 | internal | REA-GEN | Step_Recall | 0.607322 |
| Grok-4.5 | internal | REA-GEN | Redundancy_Penalty | 0.629937 |
| Grok-4.5 | internal | REA-GEN | scored_items | 13 |
| Grok-4.5 | internal | REA-GEN | Step_Recall_all | 0.607322 |
| Grok-4.5 | internal | REA-GEN | KW_F1_all | 0.497596 |
| Grok-4.5 | internal | REA-GEN | bleu_all | 0.40421 |
| Grok-4.5 | internal | REA-GEN | meteor_all | 0.414841 |
| Grok-4.5 | internal | REA-GEN | rougeL_all | 0.432305 |
| Grok-4.5 | internal | REA-GEN | Redundancy_Penalty_all | 0.629937 |
| Grok-4.5 | external | PQA | total | 39 |
| Grok-4.5 | external | PQA | valid | 39 |
| Grok-4.5 | external | PQA | failed | 0 |
| Grok-4.5 | external | PQA | failed_rate | 0 |
| Grok-4.5 | external | PQA | accuracy | 0.974359 |
| Grok-4.5 | external | PQA | accuracy_all | 0.974359 |
| Grok-4.5 | external | PQA | brier | 0.0251923 |
| Grok-4.5 | external | ERR | total | 78 |
| Grok-4.5 | external | ERR | valid | 78 |
| Grok-4.5 | external | ERR | failed | 0 |
| Grok-4.5 | external | ERR | failed_rate | 0 |
| Grok-4.5 | external | ERR | accuracy | 0.961538 |
| Grok-4.5 | external | ERR | accuracy_all | 0.961538 |
| Grok-4.5 | external | ERR | precision | 0.973684 |
| Grok-4.5 | external | ERR | recall | 0.948718 |
| Grok-4.5 | external | ERR | f1 | 0.961039 |
| Grok-4.5 | external | ERR | tp | 37 |
| Grok-4.5 | external | ERR | fp | 1 |
| Grok-4.5 | external | ERR | fn | 2 |
| Grok-4.5 | external | REA-ERR | total | 78 |
| Grok-4.5 | external | REA-ERR | valid | 78 |
| Grok-4.5 | external | REA-ERR | failed | 0 |
| Grok-4.5 | external | REA-ERR | failed_rate | 0 |
| Grok-4.5 | external | REA-ERR | accuracy | 0.935897 |
| Grok-4.5 | external | REA-ERR | accuracy_all | 0.935897 |
| Grok-4.5 | external | REA-ERR | precision | 0.972222 |
| Grok-4.5 | external | REA-ERR | recall | 0.897436 |
| Grok-4.5 | external | REA-ERR | f1 | 0.933333 |
| Grok-4.5 | external | REA-ERR | tp | 35 |
| Grok-4.5 | external | REA-ERR | fp | 1 |
| Grok-4.5 | external | REA-ERR | fn | 4 |
| Grok-4.5 | external | ORD | total | 26 |
| Grok-4.5 | external | ORD | valid | 20 |
| Grok-4.5 | external | ORD | failed | 6 |
| Grok-4.5 | external | ORD | failed_rate | 0.230769 |
| Grok-4.5 | external | ORD | accuracy | 0.85 |
| Grok-4.5 | external | ORD | accuracy_all | 0.653846 |
| Grok-4.5 | external | ORD | exact_match | 0.85 |
| Grok-4.5 | external | ORD | kendall_tau | 0.928934 |
| Grok-4.5 | external | ORD | pairs | 197 |
| Grok-4.5 | external | GEN | total | 13 |
| Grok-4.5 | external | GEN | valid | 13 |
| Grok-4.5 | external | GEN | failed | 0 |
| Grok-4.5 | external | GEN | failed_rate | 0 |
| Grok-4.5 | external | GEN | bleu | 0.2574 |
| Grok-4.5 | external | GEN | meteor | 0.320144 |
| Grok-4.5 | external | GEN | rouge1 | 0.50693 |
| Grok-4.5 | external | GEN | rouge2 | 0.153403 |
| Grok-4.5 | external | GEN | rougeL | 0.28104 |
| Grok-4.5 | external | GEN | KW_Precision | 0.382212 |
| Grok-4.5 | external | GEN | KW_Recall | 0.382212 |
| Grok-4.5 | external | GEN | KW_F1 | 0.382212 |
| Grok-4.5 | external | GEN | Step_Recall | 0.465865 |
| Grok-4.5 | external | GEN | Redundancy_Penalty | 0.40537 |
| Grok-4.5 | external | GEN | scored_items | 13 |
| Grok-4.5 | external | GEN | Step_Recall_all | 0.465865 |
| Grok-4.5 | external | GEN | KW_F1_all | 0.382212 |
| Grok-4.5 | external | GEN | bleu_all | 0.2574 |
| Grok-4.5 | external | GEN | meteor_all | 0.320144 |
| Grok-4.5 | external | GEN | rougeL_all | 0.28104 |
| Grok-4.5 | external | GEN | Redundancy_Penalty_all | 0.40537 |
| Grok-4.5 | external | REA-GEN | total | 13 |
| Grok-4.5 | external | REA-GEN | valid | 13 |
| Grok-4.5 | external | REA-GEN | failed | 0 |
| Grok-4.5 | external | REA-GEN | failed_rate | 0 |
| Grok-4.5 | external | REA-GEN | bleu | 0.251821 |
| Grok-4.5 | external | REA-GEN | meteor | 0.30282 |
| Grok-4.5 | external | REA-GEN | rouge1 | 0.497589 |
| Grok-4.5 | external | REA-GEN | rouge2 | 0.145198 |
| Grok-4.5 | external | REA-GEN | rougeL | 0.276299 |
| Grok-4.5 | external | REA-GEN | KW_Precision | 0.372596 |
| Grok-4.5 | external | REA-GEN | KW_Recall | 0.372596 |
| Grok-4.5 | external | REA-GEN | KW_F1 | 0.372596 |
| Grok-4.5 | external | REA-GEN | Step_Recall | 0.480917 |
| Grok-4.5 | external | REA-GEN | Redundancy_Penalty | 0.435865 |
| Grok-4.5 | external | REA-GEN | scored_items | 13 |
| Grok-4.5 | external | REA-GEN | Step_Recall_all | 0.480917 |
| Grok-4.5 | external | REA-GEN | KW_F1_all | 0.372596 |
| Grok-4.5 | external | REA-GEN | bleu_all | 0.251821 |
| Grok-4.5 | external | REA-GEN | meteor_all | 0.30282 |
| Grok-4.5 | external | REA-GEN | rougeL_all | 0.276299 |
| Grok-4.5 | external | REA-GEN | Redundancy_Penalty_all | 0.435865 |

## Additional-model metric inventory

### **G** Supplementary Recovery Analysis

Table G1 classifies residual first-validation errors. First retry: 149 selected, 33 recovered. Constrained representation: 116 selected, 58 recovered, 58 still invalid. These are interface outcomes under strict original validation.

The recovery protocol allows one additional semantic answer per selected item in each intervention and at most one transient transport retry. Successful original answers are never resampled for score improvement. Account/permission or exhausted transport failures stop new requests. There is no repeat-until-success policy. The 2 repaired Grok parser candidates and 6 ORD format recoveries are reported separately and do not enter the original fixed-budget tables.

## **H** HEK-293 Source Example

The following text reproduces the benchmark’s HEK-293 source record verbatim.

### **H.1** HEK-293

Source ID: sop_cc1222225d16828b. Original split: train.

1. Prepare complete medium: EMEM + 10% FBS; culture conditions 37°C, 5% CO_2_.
2. Before thawing, add complete medium to the T25/T75 flask to be used and pre-equilibrate in the *↪→* incubator for at least 15 min.
3. Remove the HEK-293 cryovial from liquid nitrogen, immediately place it in a 37°C water bath with *↪→* gentle agitation, and rapidly thaw for approximately 2 min.
4. After removal, disinfect the outer wall of the cryovial with 70% ethanol and transfer it into *↪→* the biosafety cabinet.
5. Slowly add the entire contents of the cryovial to a 15 mL centrifuge tube containing 9.0 mL of *↪→* complete medium.
6. Centrifuge at 150–400×g for 8–12 min and discard the supernatant.
7. Gently resuspend in fresh complete medium.
8. Seed at 1×10^4–4×10^4 viable cells/cm^2^; for a T75 this corresponds to approximately *↪→* 7.5×10^5–3.0×10^6 viable cells.
9. Gently move the culture flask back and forth and side to side to distribute the cells evenly, *↪→* and culture at 37°C, 5% CO2.
10. Observe daily for attachment, epithelial-like morphology, cell density, medium color, and *↪→* contamination.
11. Replace the complete medium once every 2–3 d.
12. Proceed to passaging when the cell density reaches approximately 6–7×10^4 cells/cm^2^.
13. Aspirate the old medium, wash 1 time with D-PBS without Ca^2+^/Mg^2+^, and aspirate as completely

*↪→* as possible.

1. Add 2–3 mL of 0.25% Trypsin / 0.53 mM EDTA to the T75 and evenly cover the culture surface.
2. Treat at 37°C with continuous microscopic observation; [Xinhua suggestion · to be verified] use *↪→* 1–5 min as the first-round microscopic observation window, and terminate immediately once the *↪→* cells have rounded up and begun to detach; the range commonly stated in the original ATCC text *↪→* is 5–15 min, and if detachment has not occurred in the first round, continue to judge based on *↪→* the microscopic state rather than forcibly setting a 5 min biological upper limit.
3. Add 6–8 mL of complete medium to terminate/dilute the Trypsin, and gently pipette to form a *↪→* uniform cell suspension.
4. Centrifugation is not mandatory for routine passaging; proceed directly to viable cell counting *↪→* or aliquot according to the split ratio.
5. Reseed at 1×10^4–4×10^4 viable cells/cm^2^; the alternative split ratio is 1:6–1:10.
6. Gently move the new culture flask back and forth and side to side, then return it to 37°C, 5% *↪→* CO2 for culture.
7. After passaging, observe reattachment and morphological recovery; if there are large numbers of *↪→* floating cells, prioritize checking for over-digestion, excessively sparse seeding, and culture *↪→* conditions.
8. Freezing medium: 95% complete medium + 5% DMSO; the number of cells per vial and the *↪→* controlled-rate cooling program shall be performed according to the laboratory’s unified *↪→* cryopreservation SOP.

## **I** Additional Experimental Settings

Earlier experiments used different source or task versions and included configurations of DeepSeek Flash, DeepSeek Pro, GLM-5.2, Kimi K2.6, Qwen Flash and two Qwen Max configurations. Additional evaluations covered source-category holdout, whole-document relation questions, schema and mapper controls, retrieval-representation comparisons, and error-explanation consistency. Because these settings differ from the primary matched-source evaluation, their results are not combined with the main comparison or used to impute missing scores.

## **J** Detailed Experimental Results

The following tables preserve the numerical values used in the comparison figures. Valid-only metrics condition on successful mappings; all-slot scores retain failures in the denominator.

**Table G1:** Residual validation errors after bounded recovery.

| Residual first validation error | Count |
|---|---|
| Parameter keys must be unique and match original value positions | 50 |
| Action label outside the allowed action vocabulary | 8 |

The recovery protocol allows one additional semantic answer per selected item in each intervention and at most one transient transport retry. Successful original answers are never resampled for score improvement. Account/permission or exhausted transport failures stop new requests. There is no repeat-until-success policy. The 2 repaired Grok parser candidates and 6 ORD format recoveries are reported separately and do not enter the original fixed-budget tables.

**Table J1:** Retrieval and source-availability controls.

| Metric | Model | Condition | Score | Scored/planned n (see metric) |
|---|---|---|---|---|
| random_external | Qwen Max | PQA | 0.0000 | None |
| random_external | Qwen Max | ORD | -0.0385 | None |
| random_external | Qwen Max | ERR | -0.0769 | None |
| random_external | Qwen Max | GEN | 0.0148 | None |
| random_external | Qwen Max | REA-ERR | -0.0128 | None |
| random_external | Qwen Max | REA-GEN | 0.0291 | None |
| random_external | DeepSeek Flash | PQA | -0.0256 | None |
| random_external | DeepSeek Flash | ORD | 0.0385 | None |
| random_external | DeepSeek Flash | ERR | -0.0769 | None |
| random_external | DeepSeek Flash | GEN | 0.0716 | None |
| random_external | DeepSeek Flash | REA-ERR | -0.0385 | None |
| random_external | DeepSeek Flash | REA-GEN | -0.0058 | None |
| random_external | Qwen Flash | PQA | -0.0256 | 39 |
| random_external | Qwen Flash | ORD | -0.1154 | 26 |
| random_external | Qwen Flash | ERR | -0.0641 | 78 |
| random_external | Qwen Flash | GEN | -0.0171 | 13 |
| random_external | Qwen Flash | REA-ERR | -0.0128 | 78 |
| random_external | Qwen Flash | REA-GEN | -0.0122 | 13 |
| random_external | DeepSeek Pro | PQA | 0.0000 | 39 |
| random_external | DeepSeek Pro | ORD | -0.1538 | 26 |
| random_external | DeepSeek Pro | ERR | 0.0128 | 78 |
| random_external | DeepSeek Pro | GEN | 0.0290 | 13 |
| random_external | DeepSeek Pro | REA-ERR | 0.0385 | 78 |
| random_external | DeepSeek Pro | REA-GEN | 0.0263 | 13 |
| random_external | GLM-5.2 | PQA | -0.0513 | 39 |
| random_external | GLM-5.2 | ORD | 0.0385 | 26 |
| random_external | GLM-5.2 | ERR | -0.1538 | 78 |
| random_external | GLM-5.2 | GEN | -0.0266 | 13 |
| random_external | GLM-5.2 | REA-ERR | -0.0897 | 78 |
| random_external | GLM-5.2 | REA-GEN | 0.0461 | 13 |
| random_external | Kimi K2.6 | PQA | 0.0000 | 39 |
| random_external | Kimi K2.6 | ORD | -0.1538 | 26 |
| random_external | Kimi K2.6 | ERR | -0.0769 | 78 |
| random_external | Kimi K2.6 | GEN | -0.0482 | 13 |
| random_external | Kimi K2.6 | REA-ERR | 0.0256 | 78 |
| random_external | Kimi K2.6 | REA-GEN | 0.0218 | 13 |
| random_external | GPT-5.6-sol | PQA | 0.0000 | 39 |
| random_external | GPT-5.6-sol | ORD | 0.0385 | 26 |
| random_external | GPT-5.6-sol | ERR | 0.0256 | 78 |
| random_external | GPT-5.6-sol | GEN | -0.0339 | 13 |
| random_external | GPT-5.6-sol | REA-ERR | -0.0128 | 78 |
| random_external | GPT-5.6-sol | REA-GEN | -0.0651 | 13 |
| random_external | Claude Sonnet-5 | PQA | 0.0000 | 39 |
| random_external | Claude Sonnet-5 | ORD | -0.0385 | 26 |
| random_external | Claude Sonnet-5 | ERR | -0.0385 | 78 |
| random_external | Claude Sonnet-5 | GEN | -0.3996 | 13 |
| random_external | Claude Sonnet-5 | REA-ERR | -0.0513 | 78 |
| random_external | Claude Sonnet-5 | REA-GEN | -0.3667 | 13 |
| random_external | Grok-4.5 | PQA | 0.0000 | 39 |
| random_external | Grok-4.5 | ORD | 0.2692 | 26 |
| random_external | Grok-4.5 | ERR | -0.0385 | 78 |
| random_external | Grok-4.5 | GEN | -0.0018 | 13 |
| random_external | Grok-4.5 | REA-ERR | -0.0256 | 78 |
| random_external | Grok-4.5 | REA-GEN | 0.0026 | 13 |
| category_purged | Qwen Max | PQA | 0.0000 | None |
| category_purged | Qwen Max | ORD | 0.0000 | None |
| category_purged | Qwen Max | ERR | 0.0128 | None |
| category_purged | Qwen Max | GEN | -0.0452 | None |
| category_purged | Qwen Max | REA-ERR | -0.0385 | None |
| category_purged | Qwen Max | REA-GEN | -0.0464 | None |
| category_purged | DeepSeek Flash | PQA | 0.0000 | None |
| category_purged | DeepSeek Flash | ORD | 0.0000 | None |
| category_purged | DeepSeek Flash | ERR | 0.0000 | None |
| category_purged | DeepSeek Flash | GEN | -0.0560 | None |
| category_purged | DeepSeek Flash | REA-ERR | -0.0128 | None |
| category_purged | DeepSeek Flash | REA-GEN | -0.0297 | None |
| category_purged | Qwen Flash | PQA | 0.0000 | 39 |
| category_purged | Qwen Flash | ORD | 0.3077 | 26 |
| category_purged | Qwen Flash | ERR | 0.1795 | 78 |
| category_purged | Qwen Flash | GEN | 0.0770 | 13 |
| category_purged | Qwen Flash | REA-ERR | 0.0897 | 78 |
| category_purged | Qwen Flash | REA-GEN | 0.0474 | 13 |
| category_purged | DeepSeek Pro | PQA | 0.0513 | 39 |
| category_purged | DeepSeek Pro | ORD | 0.1923 | 26 |
| category_purged | DeepSeek Pro | ERR | 0.1667 | 78 |
| category_purged | DeepSeek Pro | GEN | 0.0766 | 13 |
| category_purged | DeepSeek Pro | REA-ERR | 0.1538 | 78 |
| category_purged | DeepSeek Pro | REA-GEN | 0.0024 | 13 |
| category_purged | GLM-5.2 | PQA | 0.0000 | 39 |
| category_purged | GLM-5.2 | ORD | 0.1538 | 26 |
| category_purged | GLM-5.2 | ERR | 0.0513 | 78 |
| category_purged | GLM-5.2 | GEN | 0.1546 | 13 |
| category_purged | GLM-5.2 | REA-ERR | 0.1795 | 78 |
| category_purged | GLM-5.2 | REA-GEN | 0.0729 | 13 |
| category_purged | Kimi K2.6 | PQA | 0.0256 | 39 |
| category_purged | Kimi K2.6 | ORD | 0.2308 | 26 |
| category_purged | Kimi K2.6 | ERR | 0.1154 | 78 |
| category_purged | Kimi K2.6 | GEN | 0.1091 | 13 |
| category_purged | Kimi K2.6 | REA-ERR | 0.0769 | 78 |
| category_purged | Kimi K2.6 | REA-GEN | 0.0427 | 13 |
| category_purged | GPT-5.6-sol | PQA | 0.0000 | 39 |
| category_purged | GPT-5.6-sol | ORD | 0.0000 | 26 |
| category_purged | GPT-5.6-sol | ERR | 0.0256 | 78 |
| category_purged | GPT-5.6-sol | GEN | 0.0052 | 13 |
| category_purged | GPT-5.6-sol | REA-ERR | 0.0513 | 78 |
| category_purged | GPT-5.6-sol | REA-GEN | 0.0659 | 13 |
| category_purged | Claude Sonnet-5 | PQA | 0.0000 | 39 |
| category_purged | Claude Sonnet-5 | ORD | 0.0385 | 26 |
| category_purged | Claude Sonnet-5 | ERR | -0.0769 | 78 |
| category_purged | Claude Sonnet-5 | GEN | -0.1211 | 13 |
| category_purged | Claude Sonnet-5 | REA-ERR | -0.0513 | 78 |
| category_purged | Claude Sonnet-5 | REA-GEN | -0.2921 | 13 |
| category_purged | Grok-4.5 | PQA | 0.0000 | 39 |
| category_purged | Grok-4.5 | ORD | 0.0385 | 26 |
| category_purged | Grok-4.5 | ERR | -0.0128 | 78 |
| category_purged | Grok-4.5 | GEN | -0.0512 | 13 |
| category_purged | Grok-4.5 | REA-ERR | -0.0128 | 78 |
| category_purged | Grok-4.5 | REA-GEN | -0.0528 | 13 |
| source_provided | Qwen Max | GEN | 0.4659 | None |
| source_provided | Qwen Max | REA-GEN | 0.4072 | None |
| source_provided | DeepSeek Flash | GEN | 0.5406 | None |
| source_provided | DeepSeek Flash | REA-GEN | 0.5419 | None |
| source_provided | Qwen Flash | GEN | 0.5174 | 13 |
| source_provided | Qwen Flash | REA-GEN | 0.4439 | 13 |
| source_provided | DeepSeek Pro | GEN | 0.4796 | 13 |
| source_provided | DeepSeek Pro | REA-GEN | 0.4876 | 13 |
| source_provided | GLM-5.2 | GEN | 0.5199 | 13 |
| source_provided | GLM-5.2 | REA-GEN | 0.5257 | 13 |
| source_provided | Kimi K2.6 | GEN | 0.4904 | 13 |
| source_provided | Kimi K2.6 | REA-GEN | 0.4320 | 13 |
| source_provided | GPT-5.6-sol | GEN | 0.3660 | 13 |
| source_provided | GPT-5.6-sol | REA-GEN | 0.3863 | 13 |
| source_provided | Claude Sonnet-5 | GEN | -0.0298 | 13 |
| source_provided | Claude Sonnet-5 | REA-GEN | -0.0633 | 13 |
| source_provided | Grok-4.5 | GEN | 0.5084 | 13 |
| source_provided | Grok-4.5 | REA-GEN | 0.5370 | 13 |

**Table J2:** Full-collection baseline and external-context task scores.

| Metric | Model | Condition | Score | Scored/planned n (see metric) |
|---|---|---|---|---|
| PQA | Qwen Max | baseline | 0.9550 | 222 |
| PQA | Qwen Max | external | 0.9414 | 222 |
| PQA | DeepSeek Flash | baseline | 0.9550 | 222 |
| PQA | DeepSeek Flash | external | 0.9324 | 222 |
| PQA | Qwen Flash | baseline | 0.9054 | 222 |
| PQA | Qwen Flash | external | 0.9324 | 222 |
| PQA | DeepSeek Pro | baseline | 0.9144 | 222 |
| PQA | DeepSeek Pro | external | 0.9414 | 222 |
| PQA | GLM-5.2 | baseline | 0.9234 | 222 |
| PQA | GLM-5.2 | external | 0.9369 | 222 |
| PQA | Kimi K2.6 | baseline | 0.9369 | 222 |
| PQA | Kimi K2.6 | external | 0.9505 | 222 |
| PQA | GPT-5.6-sol | baseline | 0.9730 | 222 |
| PQA | GPT-5.6-sol | external | 0.9550 | 222 |
| PQA | Claude Sonnet-5 | baseline | 0.9369 | 222 |
| PQA | Claude Sonnet-5 | external | 0.9595 | 222 |
| PQA | Grok-4.5 | baseline | 0.9730 | 222 |
| PQA | Grok-4.5 | external | 0.9640 | 222 |
| ERR | Qwen Max | baseline | 0.6923 | 444 |
| ERR | Qwen Max | external | 0.7277 | 444 |
| ERR | DeepSeek Flash | baseline | 0.6304 | 444 |
| ERR | DeepSeek Flash | external | 0.6838 | 444 |
| ERR | Qwen Flash | baseline | 0.5882 | 444 |
| ERR | Qwen Flash | external | 0.7059 | 444 |
| ERR | DeepSeek Pro | baseline | 0.6030 | 444 |
| ERR | DeepSeek Pro | external | 0.7371 | 444 |
| ERR | GLM-5.2 | baseline | 0.5758 | 444 |
| ERR | GLM-5.2 | external | 0.6469 | 444 |
| ERR | Kimi K2.6 | baseline | 0.6888 | 444 |
| ERR | Kimi K2.6 | external | 0.7517 | 444 |
| ERR | GPT-5.6-sol | baseline | 0.8485 | 444 |
| ERR | GPT-5.6-sol | external | 0.8235 | 444 |
| ERR | Claude Sonnet-5 | baseline | 0.7608 | 444 |
| ERR | Claude Sonnet-5 | external | 0.7591 | 444 |
| ERR | Grok-4.5 | baseline | 0.8286 | 444 |
| ERR | Grok-4.5 | external | 0.8507 | 444 |
| REA-ERR | Qwen Max | baseline | 0.7357 | 444 |
| REA-ERR | Qwen Max | external | 0.7593 | 444 |
| REA-ERR | DeepSeek Flash | baseline | 0.6341 | 444 |
| REA-ERR | DeepSeek Flash | external | 0.6358 | 444 |
| REA-ERR | Qwen Flash | baseline | 0.6975 | 444 |
| REA-ERR | Qwen Flash | external | 0.7759 | 444 |
| REA-ERR | DeepSeek Pro | baseline | 0.5659 | 444 |
| REA-ERR | DeepSeek Pro | external | 0.6608 | 444 |
| REA-ERR | GLM-5.2 | baseline | 0.5559 | 444 |
| REA-ERR | GLM-5.2 | external | 0.7087 | 444 |
| REA-ERR | Kimi K2.6 | baseline | 0.7758 | 444 |
| REA-ERR | Kimi K2.6 | external | 0.7886 | 444 |
| REA-ERR | GPT-5.6-sol | baseline | 0.8834 | 444 |
| REA-ERR | GPT-5.6-sol | external | 0.8621 | 444 |
| REA-ERR | Claude Sonnet-5 | baseline | 0.7709 | 444 |
| REA-ERR | Claude Sonnet-5 | external | 0.7927 | 444 |
| REA-ERR | Grok-4.5 | baseline | 0.8247 | 444 |
| REA-ERR | Grok-4.5 | external | 0.8177 | 444 |
| ORD | Qwen Max | baseline | 0.7905 | 148 |
| ORD | Qwen Max | external | 0.7432 | 148 |
| ORD | DeepSeek Flash | baseline | 0.6554 | 148 |
| ORD | DeepSeek Flash | external | 0.7027 | 148 |
| ORD | Qwen Flash | baseline | 0.5405 | 148 |
| ORD | Qwen Flash | external | 0.5743 | 148 |
| ORD | DeepSeek Pro | baseline | 0.5811 | 148 |
| ORD | DeepSeek Pro | external | 0.5473 | 148 |
| ORD | GLM-5.2 | baseline | 0.6757 | 148 |
| ORD | GLM-5.2 | external | 0.5676 | 148 |
| ORD | Kimi K2.6 | baseline | 0.4459 | 148 |
| ORD | Kimi K2.6 | external | 0.5270 | 148 |
| ORD | GPT-5.6-sol | baseline | 0.9257 | 148 |
| ORD | GPT-5.6-sol | external | 0.9189 | 148 |
| ORD | Claude Sonnet-5 | baseline | 0.7973 | 148 |
| ORD | Claude Sonnet-5 | external | 0.8581 | 148 |
| ORD | Grok-4.5 | baseline | 0.8716 | 148 |
| ORD | Grok-4.5 | external | 0.8581 | 148 |
| GEN | Qwen Max | baseline | 0.4913 | 74 |
| GEN | Qwen Max | external | 0.4735 | 74 |
| GEN | DeepSeek Flash | baseline | 0.4656 | 74 |
| GEN | DeepSeek Flash | external | 0.4149 | 74 |
| GEN | Qwen Flash | baseline | 0.4540 | 74 |
| GEN | Qwen Flash | external | 0.3947 | 74 |
| GEN | DeepSeek Pro | baseline | 0.4349 | 74 |
| GEN | DeepSeek Pro | external | 0.4406 | 74 |
| GEN | GLM-5.2 | baseline | 0.4132 | 74 |
| GEN | GLM-5.2 | external | 0.4190 | 74 |
| GEN | Kimi K2.6 | baseline | 0.4676 | 74 |
| GEN | Kimi K2.6 | external | 0.4889 | 74 |
| GEN | GPT-5.6-sol | baseline | 0.5475 | 74 |
| GEN | GPT-5.6-sol | external | 0.5237 | 74 |
| GEN | Claude Sonnet-5 | baseline | 0.2820 | 74 |
| GEN | Claude Sonnet-5 | external | 0.2224 | 74 |
| GEN | Grok-4.5 | baseline | 0.4335 | 74 |
| GEN | Grok-4.5 | external | 0.4504 | 74 |
| REA-GEN | Qwen Max | baseline | 0.4863 | 74 |
| REA-GEN | Qwen Max | external | 0.4732 | 74 |
| REA-GEN | DeepSeek Flash | baseline | 0.4632 | 74 |
| REA-GEN | DeepSeek Flash | external | 0.3996 | 74 |
| REA-GEN | Qwen Flash | baseline | 0.4325 | 74 |
| REA-GEN | Qwen Flash | external | 0.4476 | 74 |
| REA-GEN | DeepSeek Pro | baseline | 0.4646 | 74 |
| REA-GEN | DeepSeek Pro | external | 0.4327 | 74 |
| REA-GEN | GLM-5.2 | baseline | 0.4574 | 74 |
| REA-GEN | GLM-5.2 | external | 0.4322 | 74 |
| REA-GEN | Kimi K2.6 | baseline | 0.4938 | 74 |
| REA-GEN | Kimi K2.6 | external | 0.4736 | 74 |
| REA-GEN | GPT-5.6-sol | baseline | 0.5179 | 74 |
| REA-GEN | GPT-5.6-sol | external | 0.5040 | 74 |
| REA-GEN | Claude Sonnet-5 | baseline | 0.2383 | 74 |
| REA-GEN | Claude Sonnet-5 | external | 0.2072 | 74 |
| REA-GEN | Grok-4.5 | baseline | 0.4582 | 74 |
| REA-GEN | Grok-4.5 | external | 0.4655 | 74 |

**Table J3:**
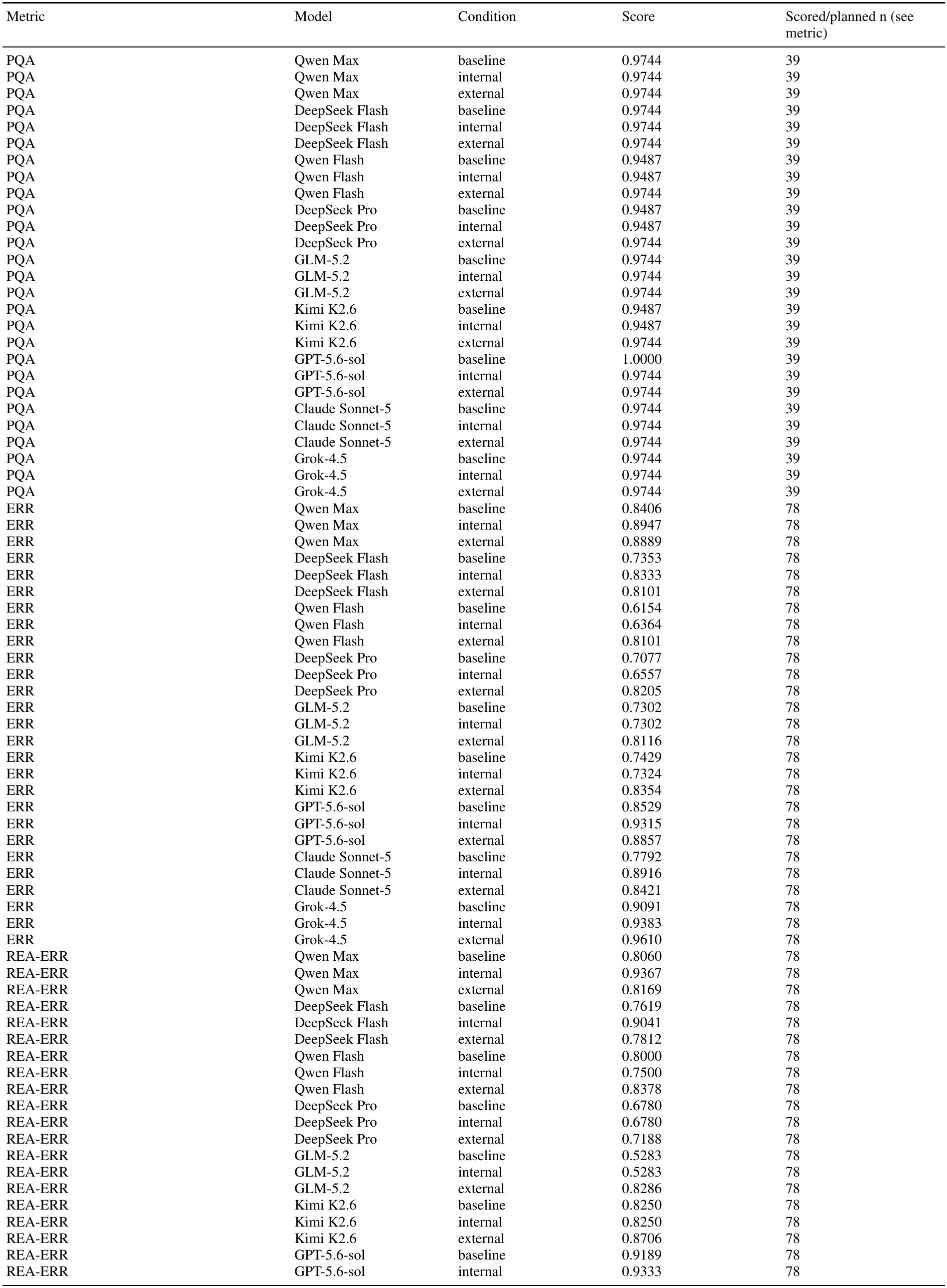
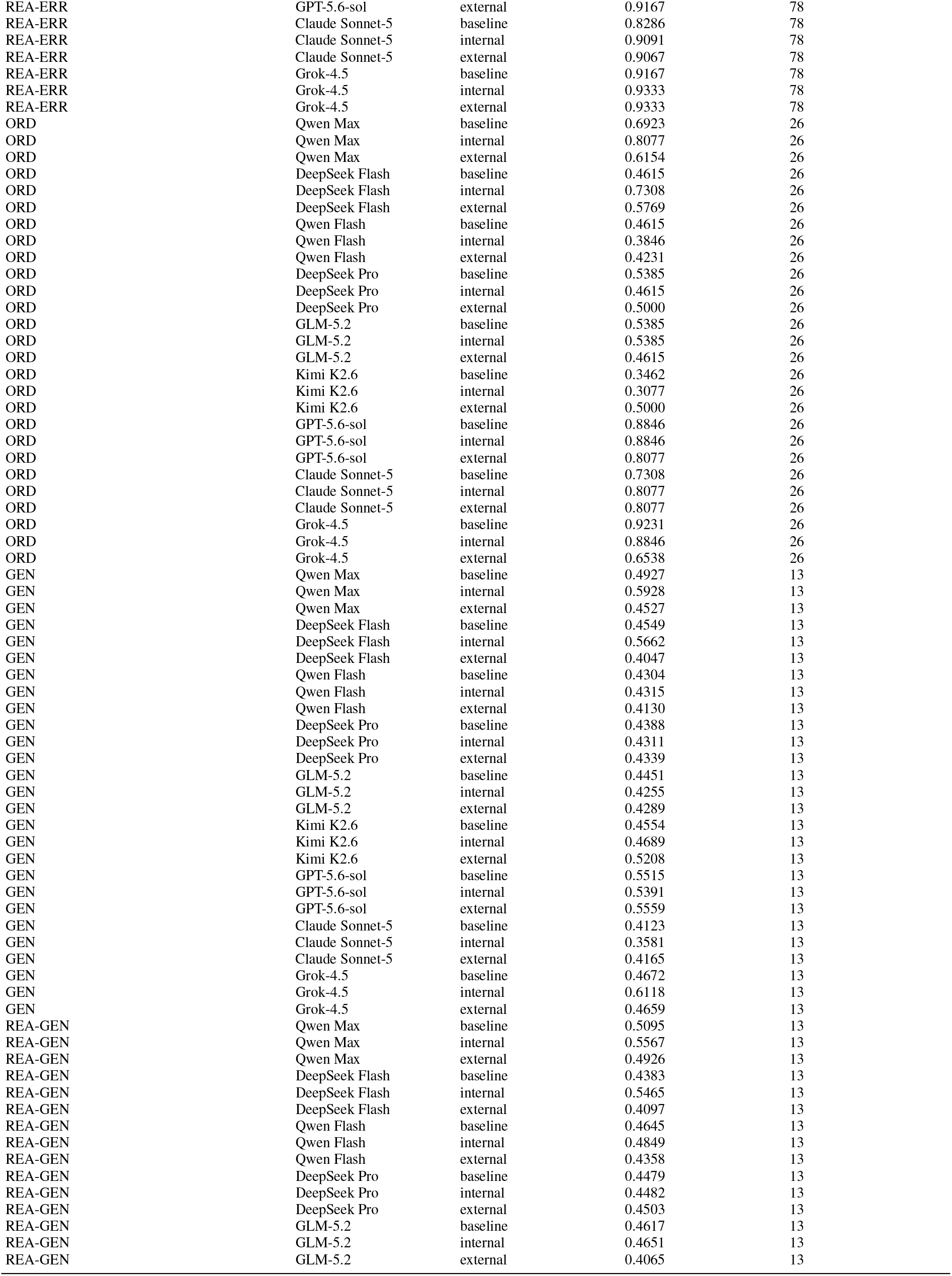
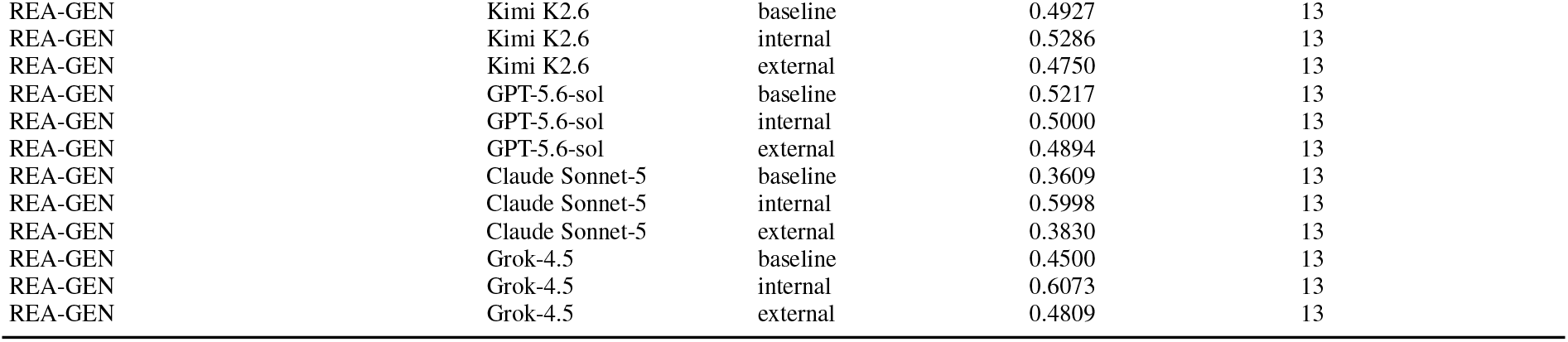
Held-out task profiles for the complete model panel.

**Table J4:** Whole-source parsing measurements.

| Metric | Model | Condition | Score | Scored/planned n (see metric) |
|---|---|---|---|---|
| Action F1 (all slots) | Qwen Max | baseline/initial | 0.2829 | 13 |
| Action F1 (all slots) | Qwen Max | baseline/refined | 0.3316 | 13 |
| Action F1 (all slots) | Qwen Max | internal/initial | 0.2643 | 13 |
| Action F1 (all slots) | Qwen Max | internal/refined | 0.2212 | 13 |
| Action F1 (all slots) | Qwen Max | external/initial | 0.2228 | 13 |
| Action F1 (all slots) | Qwen Max | external/refined | 0.0871 | 13 |
| Action F1 (all slots) | DeepSeek Flash | baseline/initial | 0.4072 | 13 |
| Action F1 (all slots) | DeepSeek Flash | baseline/refined | 0.4442 | 13 |
| Action F1 (all slots) | DeepSeek Flash | internal/initial | 0.3363 | 13 |
| Action F1 (all slots) | DeepSeek Flash | internal/refined | 0.2990 | 13 |
| Action F1 (all slots) | DeepSeek Flash | external/initial | 0.3542 | 13 |
| Action F1 (all slots) | DeepSeek Flash | external/refined | 0.3517 | 13 |
| Action F1 (all slots) | Qwen Flash | baseline/initial | 0.1854 | 13 |
| Action F1 (all slots) | Qwen Flash | baseline/refined | 0.1264 | 13 |
| Action F1 (all slots) | Qwen Flash | internal/initial | 0.1274 | 13 |
| Action F1 (all slots) | Qwen Flash | internal/refined | 0.1266 | 13 |
| Action F1 (all slots) | Qwen Flash | external/initial | 0.0413 | 13 |
| Action F1 (all slots) | Qwen Flash | external/refined | 0.0413 | 13 |
| Action F1 (all slots) | DeepSeek Pro | baseline/initial | 0.0537 | 13 |
| Action F1 (all slots) | DeepSeek Pro | baseline/refined | 0.0537 | 13 |
| Action F1 (all slots) | DeepSeek Pro | internal/initial | 0.0502 | 13 |
| Action F1 (all slots) | DeepSeek Pro | internal/refined | 0.0535 | 13 |
| Action F1 (all slots) | DeepSeek Pro | external/initial | 0.0486 | 13 |
| Action F1 (all slots) | DeepSeek Pro | external/refined | 0.0972 | 13 |
| Action F1 (all slots) | GLM-5.2 | baseline/initial | 0.1870 | 13 |
| Action F1 (all slots) | GLM-5.2 | baseline/refined | 0.2467 | 13 |
| Action F1 (all slots) | GLM-5.2 | internal/initial | 0.1334 | 13 |
| Action F1 (all slots) | GLM-5.2 | internal/refined | 0.1837 | 13 |
| Action F1 (all slots) | GLM-5.2 | external/initial | 0.1526 | 13 |
| Action F1 (all slots) | GLM-5.2 | external/refined | 0.3442 | 13 |
| Action F1 (all slots) | Kimi K2.6 | baseline/initial | 0.1926 | 13 |
| Action F1 (all slots) | Kimi K2.6 | baseline/refined | 0.2611 | 13 |
| Action F1 (all slots) | Kimi K2.6 | internal/initial | 0.2149 | 13 |
| Action F1 (all slots) | Kimi K2.6 | internal/refined | 0.1776 | 13 |
| Action F1 (all slots) | Kimi K2.6 | external/initial | 0.2768 | 13 |
| Action F1 (all slots) | Kimi K2.6 | external/refined | 0.1282 | 13 |
| Action F1 (all slots) | GPT-5.6-sol | baseline/initial | 0.0995 | None |
| Action F1 (all slots) | GPT-5.6-sol | baseline/refined | 0.2762 | None |
| Action F1 (all slots) | GPT-5.6-sol | internal/initial | 0.3078 | None |
| Action F1 (all slots) | GPT-5.6-sol | internal/refined | 0.2983 | None |
| Action F1 (all slots) | GPT-5.6-sol | external/initial | 0.3000 | None |
| Action F1 (all slots) | GPT-5.6-sol | external/refined | 0.1954 | None |
| Action F1 (all slots) | Claude Sonnet-5 | baseline/initial | 0.1441 | None |
| Action F1 (all slots) | Claude Sonnet-5 | baseline/refined | 0.2215 | None |
| Action F1 (all slots) | Claude Sonnet-5 | internal/initial | 0.1251 | None |
| Action F1 (all slots) | Claude Sonnet-5 | internal/refined | 0.1336 | None |
| Action F1 (all slots) | Claude Sonnet-5 | external/initial | 0.2048 | None |
| Action F1 (all slots) | Claude Sonnet-5 | external/refined | 0.2101 | None |
| Action F1 (all slots) | Grok-4.5 | baseline/initial | 0.1829 | None |
| Action F1 (all slots) | Grok-4.5 | baseline/refined | 0.2808 | None |
| Action F1 (all slots) | Grok-4.5 | internal/initial | 0.0817 | None |
| Action F1 (all slots) | Grok-4.5 | internal/refined | 0.2012 | None |
| Action F1 (all slots) | Grok-4.5 | external/initial | 0.2216 | None |
| Action F1 (all slots) | Grok-4.5 | external/refined | 0.3307 | None |
| Source-only judge | Qwen Max | baseline/initial | 4.5000 | None |
| Source-only judge | Qwen Max | baseline/refined | 4.4615 | None |
| Source-only judge | Qwen Max | internal/initial | 4.5000 | None |
| Source-only judge | Qwen Max | internal/refined | 4.5000 | None |
| Source-only judge | Qwen Max | external/initial | 4.5000 | None |
| Source-only judge | Qwen Max | external/refined | 4.5000 | None |
| Source-only judge | DeepSeek Flash | baseline/initial | 4.3846 | None |
| Source-only judge | DeepSeek Flash | baseline/refined | 4.5000 | None |
| Source-only judge | DeepSeek Flash | internal/initial | 4.6538 | None |
| Source-only judge | DeepSeek Flash | internal/refined | 4.5385 | None |
| Source-only judge | DeepSeek Flash | external/initial | 4.3750 | None |
| Source-only judge | DeepSeek Flash | external/refined | 4.3333 | None |
| Source-only judge | Qwen Flash | baseline/initial | 4.4583 | 12 |
| Source-only judge | Qwen Flash | baseline/refined | 4.4583 | 12 |
| Source-only judge | Qwen Flash | internal/initial | 4.4167 | 12 |
| Source-only judge | Qwen Flash | internal/refined | 4.4583 | 12 |
| Source-only judge | Qwen Flash | external/initial | 4.3846 | 13 |
| Source-only judge | Qwen Flash | external/refined | 4.4231 | 13 |
| Source-only judge | DeepSeek Pro | baseline/initial | 4.4615 | 13 |
| Source-only judge | DeepSeek Pro | baseline/refined | 4.4615 | 13 |
| Source-only judge | DeepSeek Pro | internal/initial | 4.5000 | 13 |
| Source-only judge | DeepSeek Pro | internal/refined | 4.5000 | 13 |
| Source-only judge | DeepSeek Pro | external/initial | 4.5000 | 13 |
| Source-only judge | DeepSeek Pro | external/refined | 4.5000 | 13 |
| Source-only judge | GLM-5.2 | baseline/initial | 4.5000 | 13 |
| Source-only judge | GLM-5.2 | baseline/refined | 4.5000 | 13 |
| Source-only judge | GLM-5.2 | internal/initial | 4.5000 | 13 |
| Source-only judge | GLM-5.2 | internal/refined | 4.5000 | 13 |
| Source-only judge | GLM-5.2 | external/initial | 4.5000 | 13 |
| Source-only judge | GLM-5.2 | external/refined | 4.5000 | 13 |
| Source-only judge | Kimi K2.6 | baseline/initial | 4.5000 | 13 |
| Source-only judge | Kimi K2.6 | baseline/refined | 4.4615 | 13 |
| Source-only judge | Kimi K2.6 | internal/initial | 4.5000 | 13 |
| Source-only judge | Kimi K2.6 | internal/refined | 4.5000 | 13 |
| Source-only judge | Kimi K2.6 | external/initial | 4.5000 | 13 |
| Source-only judge | Kimi K2.6 | external/refined | 4.5000 | 13 |
| Source-only judge | GPT-5.6-sol | baseline/initial | 4.5000 | None |
| Source-only judge | GPT-5.6-sol | baseline/refined | 4.5000 | None |
| Source-only judge | GPT-5.6-sol | internal/initial | 4.5000 | None |
| Source-only judge | GPT-5.6-sol | internal/refined | 4.5000 | None |
| Source-only judge | GPT-5.6-sol | external/initial | 4.5000 | None |
| Source-only judge | GPT-5.6-sol | external/refined | 4.5000 | None |
| Source-only judge | Claude Sonnet-5 | baseline/initial | 4.5000 | None |
| Source-only judge | Claude Sonnet-5 | baseline/refined | 4.4615 | None |
| Source-only judge | Claude Sonnet-5 | internal/initial | 4.5000 | None |
| Source-only judge | Claude Sonnet-5 | internal/refined | 4.5000 | None |
| Source-only judge | Claude Sonnet-5 | external/initial | 4.4615 | None |
| Source-only judge | Claude Sonnet-5 | external/refined | 4.5000 | None |
| Source-only judge | Grok-4.5 | baseline/initial | 4.4583 | None |
| Source-only judge | Grok-4.5 | baseline/refined | 4.5000 | None |
| Source-only judge | Grok-4.5 | internal/initial | 4.3846 | None |
| Source-only judge | Grok-4.5 | internal/refined | 4.5000 | None |
| Source-only judge | Grok-4.5 | external/initial | 4.5000 | None |
| Source-only judge | Grok-4.5 | external/refined | 4.5000 | None |
| Action F1 (valid cohort) | Qwen Max | baseline/initial | 0.6130 | None |
| Action F1 (valid cohort) | Qwen Max | baseline/refined | 0.6158 | None |
| Action F1 (valid cohort) | Qwen Max | internal/initial | 0.5726 | None |
| Action F1 (valid cohort) | Qwen Max | internal/refined | 0.5752 | None |
| Action F1 (valid cohort) | Qwen Max | external/initial | 0.5792 | None |
| Action F1 (valid cohort) | Qwen Max | external/refined | 0.5660 | None |
| Action F1 (valid cohort) | DeepSeek Flash | baseline/initial | 0.5881 | None |
| Action F1 (valid cohort) | DeepSeek Flash | baseline/refined | 0.5775 | None |
| Action F1 (valid cohort) | DeepSeek Flash | internal/initial | 0.5465 | None |
| Action F1 (valid cohort) | DeepSeek Flash | internal/refined | 0.5553 | None |
| Action F1 (valid cohort) | DeepSeek Flash | external/initial | 0.5756 | None |
| Action F1 (valid cohort) | DeepSeek Flash | external/refined | 0.5716 | None |
| Action F1 (valid cohort) | Qwen Flash | baseline/initial | 0.6025 | 4 |
| Action F1 (valid cohort) | Qwen Flash | baseline/refined | 0.5478 | 3 |
| Action F1 (valid cohort) | Qwen Flash | internal/initial | 0.5519 | 3 |
| Action F1 (valid cohort) | Qwen Flash | internal/refined | 0.5487 | 3 |
| Action F1 (valid cohort) | Qwen Flash | external/initial | 0.5366 | 1 |
| Action F1 (valid cohort) | Qwen Flash | external/refined | 0.5366 | 1 |
| Action F1 (valid cohort) | DeepSeek Pro | baseline/initial | 0.6984 | 1 |
| Action F1 (valid cohort) | DeepSeek Pro | baseline/refined | 0.6984 | 1 |
| Action F1 (valid cohort) | DeepSeek Pro | internal/initial | 0.6522 | 1 |
| Action F1 (valid cohort) | DeepSeek Pro | internal/refined | 0.6957 | 1 |
| Action F1 (valid cohort) | DeepSeek Pro | external/initial | 0.6316 | 1 |
| Action F1 (valid cohort) | DeepSeek Pro | external/refined | 0.6316 | 2 |
| Action F1 (valid cohort) | GLM-5.2 | baseline/initial | 0.6076 | 4 |
| Action F1 (valid cohort) | GLM-5.2 | baseline/refined | 0.6413 | 5 |
| Action F1 (valid cohort) | GLM-5.2 | internal/initial | 0.5780 | 3 |
| Action F1 (valid cohort) | GLM-5.2 | internal/refined | 0.5969 | 4 |
| Action F1 (valid cohort) | GLM-5.2 | external/initial | 0.6612 | 3 |
| Action F1 (valid cohort) | GLM-5.2 | external/refined | 0.6393 | 7 |
| Action F1 (valid cohort) | Kimi K2.6 | baseline/initial | 0.6258 | 4 |
| Action F1 (valid cohort) | Kimi K2.6 | baseline/refined | 0.5657 | 6 |
| Action F1 (valid cohort) | Kimi K2.6 | internal/initial | 0.5589 | 5 |
| Action F1 (valid cohort) | Kimi K2.6 | internal/refined | 0.5772 | 4 |
| Action F1 (valid cohort) | Kimi K2.6 | external/initial | 0.5997 | 6 |
| Action F1 (valid cohort) | Kimi K2.6 | external/refined | 0.5556 | 3 |
| Action F1 (valid cohort) | GPT-5.6-sol | baseline/initial | 0.6466 | None |
| Action F1 (valid cohort) | GPT-5.6-sol | baseline/refined | 0.5984 | None |
| Action F1 (valid cohort) | GPT-5.6-sol | internal/initial | 0.6669 | None |
| Action F1 (valid cohort) | GPT-5.6-sol | internal/refined | 0.6463 | None |
| Action F1 (valid cohort) | GPT-5.6-sol | external/initial | 0.6499 | None |
| Action F1 (valid cohort) | GPT-5.6-sol | external/refined | 0.6349 | None |
| Action F1 (valid cohort) | Claude Sonnet-5 | baseline/initial | 0.6246 | None |
| Action F1 (valid cohort) | Claude Sonnet-5 | baseline/refined | 0.5760 | None |
| Action F1 (valid cohort) | Claude Sonnet-5 | internal/initial | 0.5421 | None |
| Action F1 (valid cohort) | Claude Sonnet-5 | internal/refined | 0.5791 | None |
| Action F1 (valid cohort) | Claude Sonnet-5 | external/initial | 0.5325 | None |
| Action F1 (valid cohort) | Claude Sonnet-5 | external/refined | 0.5463 | None |
| Action F1 (valid cohort) | Grok-4.5 | baseline/initial | 0.5944 | None |
| Action F1 (valid cohort) | Grok-4.5 | baseline/refined | 0.6084 | None |
| Action F1 (valid cohort) | Grok-4.5 | internal/initial | 0.5313 | None |
| Action F1 (valid cohort) | Grok-4.5 | internal/refined | 0.5232 | None |
| Action F1 (valid cohort) | Grok-4.5 | external/initial | 0.5761 | None |
| Action F1 (valid cohort) | Grok-4.5 | external/refined | 0.6142 | None |
| Parameter-name F1 (valid) | Qwen Max | baseline/initial | 0.1192 | None |
| Parameter-name F1 (valid) | Qwen Max | baseline/refined | 0.1322 | None |
| Parameter-name F1 (valid) | Qwen Max | internal/initial | 0.0936 | None |
| Parameter-name F1 (valid) | Qwen Max | internal/refined | 0.1101 | None |
| Parameter-name F1 (valid) | Qwen Max | external/initial | 0.1152 | None |
| Parameter-name F1 (valid) | Qwen Max | external/refined | 0.1764 | None |
| Parameter-name F1 (valid) | DeepSeek Flash | baseline/initial | 0.0782 | None |
| Parameter-name F1 (valid) | DeepSeek Flash | baseline/refined | 0.0774 | None |
| Parameter-name F1 (valid) | DeepSeek Flash | internal/initial | 0.0733 | None |
| Parameter-name F1 (valid) | DeepSeek Flash | internal/refined | 0.0634 | None |
| Parameter-name F1 (valid) | DeepSeek Flash | external/initial | 0.0935 | None |
| Parameter-name F1 (valid) | DeepSeek Flash | external/refined | 0.0954 | None |
| Parameter-name F1 (valid) | Qwen Flash | baseline/initial | 0.0947 | 4 |
| Parameter-name F1 (valid) | Qwen Flash | baseline/refined | 0.0713 | 3 |
| Parameter-name F1 (valid) | Qwen Flash | internal/initial | 0.0640 | 3 |
| Parameter-name F1 (valid) | Qwen Flash | internal/refined | 0.0628 | 3 |
| Parameter-name F1 (valid) | Qwen Flash | external/initial | 0.0476 | 1 |
| Parameter-name F1 (valid) | Qwen Flash | external/refined | 0.0476 | 1 |
| Parameter-name F1 (valid) | DeepSeek Pro | baseline/initial | 0.1864 | 1 |
| Parameter-name F1 (valid) | DeepSeek Pro | baseline/refined | 0.1864 | 1 |
| Parameter-name F1 (valid) | DeepSeek Pro | internal/initial | 0.0920 | 1 |
| Parameter-name F1 (valid) | DeepSeek Pro | internal/refined | 0.0920 | 1 |
| Parameter-name F1 (valid) | DeepSeek Pro | external/initial | 0.1368 | 1 |
| Parameter-name F1 (valid) | DeepSeek Pro | external/refined | 0.1532 | 2 |
| Parameter-name F1 (valid) | GLM-5.2 | baseline/initial | 0.1336 | 4 |
| Parameter-name F1 (valid) | GLM-5.2 | baseline/refined | 0.1315 | 5 |
| Parameter-name F1 (valid) | GLM-5.2 | internal/initial | 0.0949 | 3 |
| Parameter-name F1 (valid) | GLM-5.2 | internal/refined | 0.1002 | 4 |
| Parameter-name F1 (valid) | GLM-5.2 | external/initial | 0.1199 | 3 |
| Parameter-name F1 (valid) | GLM-5.2 | external/refined | 0.1235 | 7 |
| Parameter-name F1 (valid) | Kimi K2.6 | baseline/initial | 0.0738 | 4 |
| Parameter-name F1 (valid) | Kimi K2.6 | baseline/refined | 0.0725 | 6 |
| Parameter-name F1 (valid) | Kimi K2.6 | internal/initial | 0.0577 | 5 |
| Parameter-name F1 (valid) | Kimi K2.6 | internal/refined | 0.0586 | 4 |
| Parameter-name F1 (valid) | Kimi K2.6 | external/initial | 0.0873 | 6 |
| Parameter-name F1 (valid) | Kimi K2.6 | external/refined | 0.0609 | 3 |
| Parameter-name F1 (valid) | GPT-5.6-sol | baseline/initial | 0.0533 | None |
| Parameter-name F1 (valid) | GPT-5.6-sol | baseline/refined | 0.0816 | None |
| Parameter-name F1 (valid) | GPT-5.6-sol | internal/initial | 0.1008 | None |
| Parameter-name F1 (valid) | GPT-5.6-sol | internal/refined | 0.0877 | None |
| Parameter-name F1 (valid) | GPT-5.6-sol | external/initial | 0.0854 | None |
| Parameter-name F1 (valid) | GPT-5.6-sol | external/refined | 0.1016 | None |
| Parameter-name F1 (valid) | Claude Sonnet-5 | baseline/initial | 0.0439 | None |
| Parameter-name F1 (valid) | Claude Sonnet-5 | baseline/refined | 0.1186 | None |
| Parameter-name F1 (valid) | Claude Sonnet-5 | internal/initial | 0.0980 | None |
| Parameter-name F1 (valid) | Claude Sonnet-5 | internal/refined | 0.0856 | None |
| Parameter-name F1 (valid) | Claude Sonnet-5 | external/initial | 0.1040 | None |
| Parameter-name F1 (valid) | Claude Sonnet-5 | external/refined | 0.1078 | None |
| Parameter-name F1 (valid) | Grok-4.5 | baseline/initial | 0.1600 | None |
| Parameter-name F1 (valid) | Grok-4.5 | baseline/refined | 0.1412 | None |
| Parameter-name F1 (valid) | Grok-4.5 | internal/initial | 0.1187 | None |
| Parameter-name F1 (valid) | Grok-4.5 | internal/refined | 0.0712 | None |
| Parameter-name F1 (valid) | Grok-4.5 | external/initial | 0.1033 | None |
| Parameter-name F1 (valid) | Grok-4.5 | external/refined | 0.1110 | None |
| Parameter BLEU (valid) | Qwen Max | baseline/initial | 0.1039 | None |
| Parameter BLEU (valid) | Qwen Max | baseline/refined | 0.0994 | None |
| Parameter BLEU (valid) | Qwen Max | internal/initial | 0.0790 | None |
| Parameter BLEU (valid) | Qwen Max | internal/refined | 0.0996 | None |
| Parameter BLEU (valid) | Qwen Max | external/initial | 0.0976 | None |
| Parameter BLEU (valid) | Qwen Max | external/refined | 0.1798 | None |
| Parameter BLEU (valid) | DeepSeek Flash | baseline/initial | 0.0544 | None |
| Parameter BLEU (valid) | DeepSeek Flash | baseline/refined | 0.0510 | None |
| Parameter BLEU (valid) | DeepSeek Flash | internal/initial | 0.0550 | None |
| Parameter BLEU (valid) | DeepSeek Flash | internal/refined | 0.0475 | None |
| Parameter BLEU (valid) | DeepSeek Flash | external/initial | 0.0724 | None |
| Parameter BLEU (valid) | DeepSeek Flash | external/refined | 0.0689 | None |
| Parameter BLEU (valid) | Qwen Flash | baseline/initial | 0.0777 | 4 |
| Parameter BLEU (valid) | Qwen Flash | baseline/refined | 0.0609 | 3 |
| Parameter BLEU (valid) | Qwen Flash | internal/initial | 0.0651 | 3 |
| Parameter BLEU (valid) | Qwen Flash | internal/refined | 0.0587 | 3 |
| Parameter BLEU (valid) | Qwen Flash | external/initial | 0.0444 | 1 |
| Parameter BLEU (valid) | Qwen Flash | external/refined | 0.0444 | 1 |
| Parameter BLEU (valid) | DeepSeek Pro | baseline/initial | 0.1111 | 1 |
| Parameter BLEU (valid) | DeepSeek Pro | baseline/refined | 0.1111 | 1 |
| Parameter BLEU (valid) | DeepSeek Pro | internal/initial | 0.0566 | 1 |
| Parameter BLEU (valid) | DeepSeek Pro | internal/refined | 0.0517 | 1 |
| Parameter BLEU (valid) | DeepSeek Pro | external/initial | 0.0833 | 1 |
| Parameter BLEU (valid) | DeepSeek Pro | external/refined | 0.1151 | 2 |
| Parameter BLEU (valid) | GLM-5.2 | baseline/initial | 0.0989 | 4 |
| Parameter BLEU (valid) | GLM-5.2 | baseline/refined | 0.0892 | 5 |
| Parameter BLEU (valid) | GLM-5.2 | internal/initial | 0.0663 | 3 |
| Parameter BLEU (valid) | GLM-5.2 | internal/refined | 0.0683 | 4 |
| Parameter BLEU (valid) | GLM-5.2 | external/initial | 0.0697 | 3 |
| Parameter BLEU (valid) | GLM-5.2 | external/refined | 0.0854 | 7 |
| Parameter BLEU (valid) | Kimi K2.6 | baseline/initial | 0.0563 | 4 |
| Parameter BLEU (valid) | Kimi K2.6 | baseline/refined | 0.0578 | 6 |
| Parameter BLEU (valid) | Kimi K2.6 | internal/initial | 0.0464 | 5 |
| Parameter BLEU (valid) | Kimi K2.6 | internal/refined | 0.0419 | 4 |
| Parameter BLEU (valid) | Kimi K2.6 | external/initial | 0.0667 | 6 |
| Parameter BLEU (valid) | Kimi K2.6 | external/refined | 0.0586 | 3 |
| Parameter BLEU (valid) | GPT-5.6-sol | baseline/initial | 0.0395 | None |
| Parameter BLEU (valid) | GPT-5.6-sol | baseline/refined | 0.0586 | None |
| Parameter BLEU (valid) | GPT-5.6-sol | internal/initial | 0.0714 | None |
| Parameter BLEU (valid) | GPT-5.6-sol | internal/refined | 0.0498 | None |
| Parameter BLEU (valid) | GPT-5.6-sol | external/initial | 0.0485 | None |
| Parameter BLEU (valid) | GPT-5.6-sol | external/refined | 0.0738 | None |
| Parameter BLEU (valid) | Claude Sonnet-5 | baseline/initial | 0.0344 | None |
| Parameter BLEU (valid) | Claude Sonnet-5 | baseline/refined | 0.0986 | None |
| Parameter BLEU (valid) | Claude Sonnet-5 | internal/initial | 0.0949 | None |
| Parameter BLEU (valid) | Claude Sonnet-5 | internal/refined | 0.0648 | None |
| Parameter BLEU (valid) | Claude Sonnet-5 | external/initial | 0.0942 | None |
| Parameter BLEU (valid) | Claude Sonnet-5 | external/refined | 0.0889 | None |
| Parameter BLEU (valid) | Grok-4.5 | baseline/initial | 0.1461 | None |
| Parameter BLEU (valid) | Grok-4.5 | baseline/refined | 0.1121 | None |
| Parameter BLEU (valid) | Grok-4.5 | internal/initial | 0.1106 | None |
| Parameter BLEU (valid) | Grok-4.5 | internal/refined | 0.0696 | None |
| Parameter BLEU (valid) | Grok-4.5 | external/initial | 0.0800 | None |
| Parameter BLEU (valid) | Grok-4.5 | external/refined | 0.0819 | None |
| Order distance (valid; lower better) | Qwen Max | baseline/initial | 0.5526 | None |
| Order distance (valid; lower better) | Qwen Max | baseline/refined | 0.5501 | None |
| Order distance (valid; lower better) | Qwen Max | internal/initial | 0.6224 | None |
| Order distance (valid; lower better) | Qwen Max | internal/refined | 0.5806 | None |
| Order distance (valid; lower better) | Qwen Max | external/initial | 0.6154 | None |
| Order distance (valid; lower better) | Qwen Max | external/refined | 0.6505 | None |
| Order distance (valid; lower better) | DeepSeek Flash | baseline/initial | 0.5937 | None |
| Order distance (valid; lower better) | DeepSeek Flash | baseline/refined | 0.5989 | None |
| Order distance (valid; lower better) | DeepSeek Flash | internal/initial | 0.6222 | None |
| Order distance (valid; lower better) | DeepSeek Flash | internal/refined | 0.6192 | None |
| Order distance (valid; lower better) | DeepSeek Flash | external/initial | 0.5795 | None |
| Order distance (valid; lower better) | DeepSeek Flash | external/refined | 0.5805 | None |
| Order distance (valid; lower better) | Qwen Flash | baseline/initial | 0.5332 | 4 |
| Order distance (valid; lower better) | Qwen Flash | baseline/refined | 0.5794 | 3 |
| Order distance (valid; lower better) | Qwen Flash | internal/initial | 0.6591 | 3 |
| Order distance (valid; lower better) | Qwen Flash | internal/refined | 0.6406 | 3 |
| Order distance (valid; lower better) | Qwen Flash | external/initial | 0.5926 | 1 |
| Order distance (valid; lower better) | Qwen Flash | external/refined | 0.5926 | 1 |
| Order distance (valid; lower better) | DeepSeek Pro | baseline/initial | 0.4167 | 1 |
| Order distance (valid; lower better) | DeepSeek Pro | baseline/refined | 0.4167 | 1 |
| Order distance (valid; lower better) | DeepSeek Pro | internal/initial | 0.5200 | 1 |
| Order distance (valid; lower better) | DeepSeek Pro | internal/refined | 0.4800 | 1 |
| Order distance (valid; lower better) | DeepSeek Pro | external/initial | 0.5278 | 1 |
| Order distance (valid; lower better) | DeepSeek Pro | external/refined | 0.6325 | 2 |
| Order distance (valid; lower better) | GLM-5.2 | baseline/initial | 0.5369 | 4 |
| Order distance (valid; lower better) | GLM-5.2 | baseline/refined | 0.5071 | 5 |
| Order distance (valid; lower better) | GLM-5.2 | internal/initial | 0.5990 | 3 |
| Order distance (valid; lower better) | GLM-5.2 | internal/refined | 0.6114 | 4 |
| Order distance (valid; lower better) | GLM-5.2 | external/initial | 0.4771 | 3 |
| Order distance (valid; lower better) | GLM-5.2 | external/refined | 0.4986 | 7 |
| Order distance (valid; lower better) | Kimi K2.6 | baseline/initial | 0.5658 | 4 |
| Order distance (valid; lower better) | Kimi K2.6 | baseline/refined | 0.6156 | 6 |
| Order distance (valid; lower better) | Kimi K2.6 | internal/initial | 0.6177 | 5 |
| Order distance (valid; lower better) | Kimi K2.6 | internal/refined | 0.6048 | 4 |
| Order distance (valid; lower better) | Kimi K2.6 | external/initial | 0.5530 | 6 |
| Order distance (valid; lower better) | Kimi K2.6 | external/refined | 0.6064 | 3 |
| Order distance (valid; lower better) | GPT-5.6-sol | baseline/initial | 0.4980 | None |
| Order distance (valid; lower better) | GPT-5.6-sol | baseline/refined | 0.5241 | None |
| Order distance (valid; lower better) | GPT-5.6-sol | internal/initial | 0.4869 | None |
| Order distance (valid; lower better) | GPT-5.6-sol | internal/refined | 0.5140 | None |
| Order distance (valid; lower better) | GPT-5.6-sol | external/initial | 0.4891 | None |
| Order distance (valid; lower better) | GPT-5.6-sol | external/refined | 0.5022 | None |
| Order distance (valid; lower better) | Claude Sonnet-5 | baseline/initial | 0.5405 | None |
| Order distance (valid; lower better) | Claude Sonnet-5 | baseline/refined | 0.5639 | None |
| Order distance (valid; lower better) | Claude Sonnet-5 | internal/initial | 0.6419 | None |
| Order distance (valid; lower better) | Claude Sonnet-5 | internal/refined | 0.6073 | None |
| Order distance (valid; lower better) | Claude Sonnet-5 | external/initial | 0.6244 | None |
| Order distance (valid; lower better) | Claude Sonnet-5 | external/refined | 0.6020 | None |
| Order distance (valid; lower better) | Grok-4.5 | baseline/initial | 0.5741 | None |
| Order distance (valid; lower better) | Grok-4.5 | baseline/refined | 0.5565 | None |
| Order distance (valid; lower better) | Grok-4.5 | internal/initial | 0.6160 | None |
| Order distance (valid; lower better) | Grok-4.5 | internal/refined | 0.6451 | None |
| Order distance (valid; lower better) | Grok-4.5 | external/initial | 0.5804 | None |
| Order distance (valid; lower better) | Grok-4.5 | external/refined | 0.5646 | None |
| Monitor F1 (valid) | Qwen Max | baseline/initial | 0.6162 | None |
| Monitor F1 (valid) | Qwen Max | baseline/refined | 0.6526 | None |
| Monitor F1 (valid) | Qwen Max | internal/initial | 0.4468 | None |
| Monitor F1 (valid) | Qwen Max | internal/refined | 0.5323 | None |
| Monitor F1 (valid) | Qwen Max | external/initial | 0.4924 | None |
| Monitor F1 (valid) | Qwen Max | external/refined | 0.6364 | None |
| Monitor F1 (valid) | DeepSeek Flash | baseline/initial | 0.3884 | None |
| Monitor F1 (valid) | DeepSeek Flash | baseline/refined | 0.4296 | None |
| Monitor F1 (valid) | DeepSeek Flash | internal/initial | 0.4031 | None |
| Monitor F1 (valid) | DeepSeek Flash | internal/refined | 0.4035 | None |
| Monitor F1 (valid) | DeepSeek Flash | external/initial | 0.4730 | None |
| Monitor F1 (valid) | DeepSeek Flash | external/refined | 0.5067 | None |
| Monitor F1 (valid) | Qwen Flash | baseline/initial | 0.3433 | 4 |
| Monitor F1 (valid) | Qwen Flash | baseline/refined | 0.2910 | 3 |
| Monitor F1 (valid) | Qwen Flash | internal/initial | 0.5630 | 3 |
| Monitor F1 (valid) | Qwen Flash | internal/refined | 0.5630 | 3 |
| Monitor F1 (valid) | Qwen Flash | external/initial | 0.4615 | 1 |
| Monitor F1 (valid) | Qwen Flash | external/refined | 0.4615 | 1 |
| Monitor F1 (valid) | DeepSeek Pro | baseline/initial | 0.4615 | 1 |
| Monitor F1 (valid) | DeepSeek Pro | baseline/refined | 0.4615 | 1 |
| Monitor F1 (valid) | DeepSeek Pro | internal/initial | 0.8889 | 1 |
| Monitor F1 (valid) | DeepSeek Pro | internal/refined | 0.8889 | 1 |
| Monitor F1 (valid) | DeepSeek Pro | external/initial | 0.5000 | 1 |
| Monitor F1 (valid) | DeepSeek Pro | external/refined | 0.6500 | 2 |
| Monitor F1 (valid) | GLM-5.2 | baseline/initial | 0.5115 | 4 |
| Monitor F1 (valid) | GLM-5.2 | baseline/refined | 0.5728 | 5 |
| Monitor F1 (valid) | GLM-5.2 | internal/initial | 0.4276 | 3 |
| Monitor F1 (valid) | GLM-5.2 | internal/refined | 0.4457 | 4 |
| Monitor F1 (valid) | GLM-5.2 | external/initial | 0.4805 | 3 |
| Monitor F1 (valid) | GLM-5.2 | external/refined | 0.5298 | 7 |
| Monitor F1 (valid) | Kimi K2.6 | baseline/initial | 0.4893 | 4 |
| Monitor F1 (valid) | Kimi K2.6 | baseline/refined | 0.4851 | 6 |
| Monitor F1 (valid) | Kimi K2.6 | internal/initial | 0.3151 | 5 |
| Monitor F1 (valid) | Kimi K2.6 | internal/refined | 0.3264 | 4 |
| Monitor F1 (valid) | Kimi K2.6 | external/initial | 0.5033 | 6 |
| Monitor F1 (valid) | Kimi K2.6 | external/refined | 0.3889 | 3 |
| Monitor F1 (valid) | GPT-5.6-sol | baseline/initial | 0.6696 | None |
| Monitor F1 (valid) | GPT-5.6-sol | baseline/refined | 0.6516 | None |
| Monitor F1 (valid) | GPT-5.6-sol | internal/initial | 0.6546 | None |
| Monitor F1 (valid) | GPT-5.6-sol | internal/refined | 0.5552 | None |
| Monitor F1 (valid) | GPT-5.6-sol | external/initial | 0.6797 | None |
| Monitor F1 (valid) | GPT-5.6-sol | external/refined | 0.7188 | None |
| Monitor F1 (valid) | Claude Sonnet-5 | baseline/initial | 0.5838 | None |
| Monitor F1 (valid) | Claude Sonnet-5 | baseline/refined | 0.5929 | None |
| Monitor F1 (valid) | Claude Sonnet-5 | internal/initial | 0.4398 | None |
| Monitor F1 (valid) | Claude Sonnet-5 | internal/refined | 0.6250 | None |
| Monitor F1 (valid) | Claude Sonnet-5 | external/initial | 0.6552 | None |
| Monitor F1 (valid) | Claude Sonnet-5 | external/refined | 0.6552 | None |
| Monitor F1 (valid) | Grok-4.5 | baseline/initial | 0.4037 | None |
| Monitor F1 (valid) | Grok-4.5 | baseline/refined | 0.3569 | None |
| Monitor F1 (valid) | Grok-4.5 | internal/initial | 0.3833 | None |
| Monitor F1 (valid) | Grok-4.5 | internal/refined | 0.4974 | None |
| Monitor F1 (valid) | Grok-4.5 | external/initial | 0.5914 | None |
| Monitor F1 (valid) | Grok-4.5 | external/refined | 0.5613 | None |

**Table J5:**
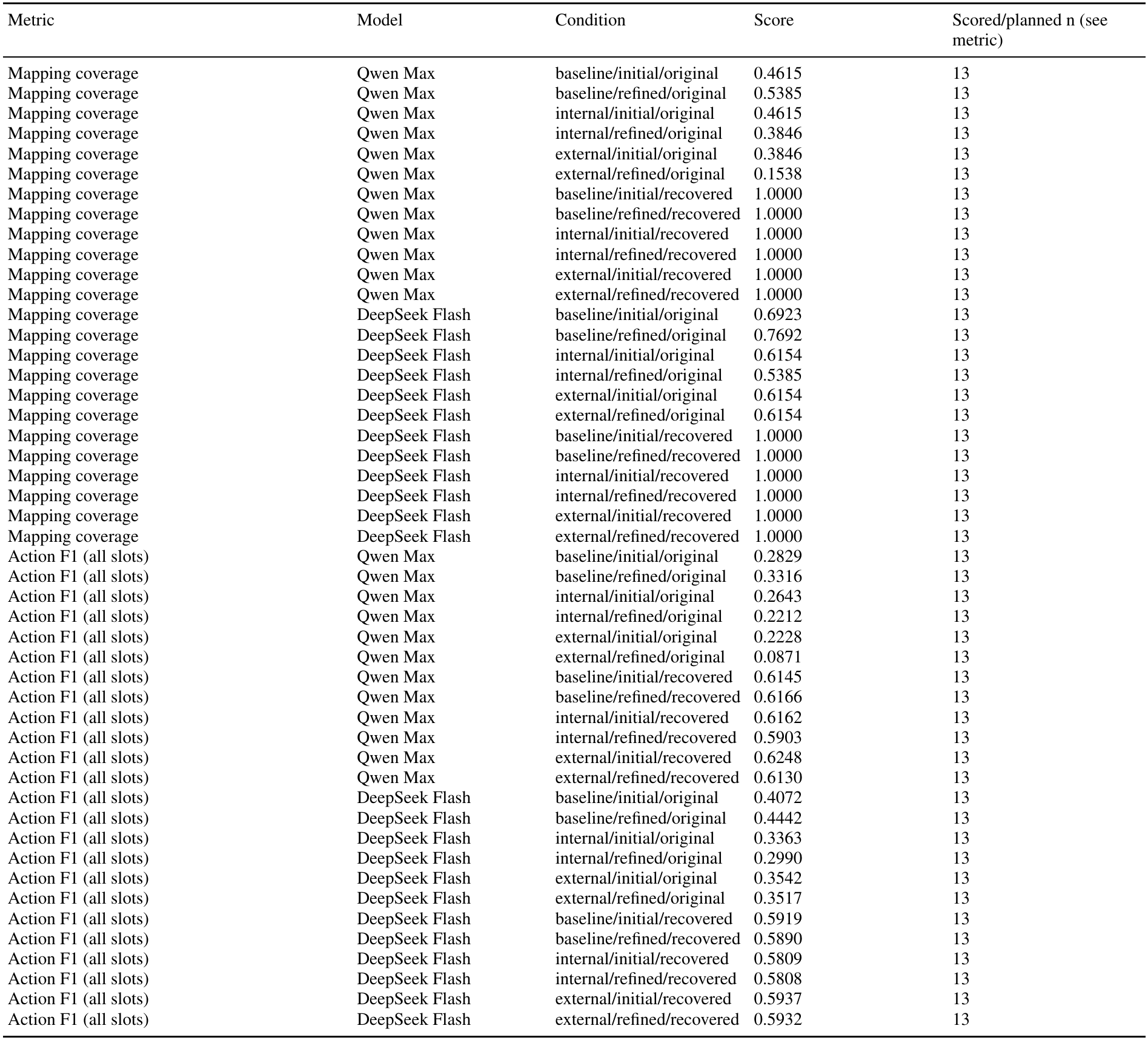
Fixed-budget and original recovery-conditioned parsing.

**Table J6:** Interface availability and original recovery diagnostics.

| Metric | Model | Condition | Score | Scored/planned n (see metric) |
|---|---|---|---|---|
| Mapping coverage | Qwen Max | baseline/initial | 0.4615 | 13 |
| Mapping coverage | Qwen Max | baseline/refined | 0.5385 | 13 |
| Mapping coverage | Qwen Max | internal/initial | 0.4615 | 13 |
| Mapping coverage | Qwen Max | internal/refined | 0.3846 | 13 |
| Mapping coverage | Qwen Max | external/initial | 0.3846 | 13 |
| Mapping coverage | Qwen Max | external/refined | 0.1538 | 13 |
| Mapping coverage | DeepSeek Flash | baseline/initial | 0.6923 | 13 |
| Mapping coverage | DeepSeek Flash | baseline/refined | 0.7692 | 13 |
| Mapping coverage | DeepSeek Flash | internal/initial | 0.6154 | 13 |
| Mapping coverage | DeepSeek Flash | internal/refined | 0.5385 | 13 |
| Mapping coverage | DeepSeek Flash | external/initial | 0.6154 | 13 |
| Mapping coverage | DeepSeek Flash | external/refined | 0.6154 | 13 |
| Mapping coverage | Qwen Flash | baseline/initial | 0.3077 | 13 |
| Mapping coverage | Qwen Flash | baseline/refined | 0.2308 | 13 |
| Mapping coverage | Qwen Flash | internal/initial | 0.2308 | 13 |
| Mapping coverage | Qwen Flash | internal/refined | 0.2308 | 13 |
| Mapping coverage | Qwen Flash | external/initial | 0.0769 | 13 |
| Mapping coverage | Qwen Flash | external/refined | 0.0769 | 13 |
| Mapping coverage | DeepSeek Pro | baseline/initial | 0.0769 | 13 |
| Mapping coverage | DeepSeek Pro | baseline/refined | 0.0769 | 13 |
| Mapping coverage | DeepSeek Pro | internal/initial | 0.0769 | 13 |
| Mapping coverage | DeepSeek Pro | internal/refined | 0.0769 | 13 |
| Mapping coverage | DeepSeek Pro | external/initial | 0.0769 | 13 |
| Mapping coverage | DeepSeek Pro | external/refined | 0.1538 | 13 |
| Mapping coverage | GLM-5.2 | baseline/initial | 0.3077 | 13 |
| Mapping coverage | GLM-5.2 | baseline/refined | 0.3846 | 13 |
| Mapping coverage | GLM-5.2 | internal/initial | 0.2308 | 13 |
| Mapping coverage | GLM-5.2 | internal/refined | 0.3077 | 13 |
| Mapping coverage | GLM-5.2 | external/initial | 0.2308 | 13 |
| Mapping coverage | GLM-5.2 | external/refined | 0.5385 | 13 |
| Mapping coverage | Kimi K2.6 | baseline/initial | 0.3077 | 13 |
| Mapping coverage | Kimi K2.6 | baseline/refined | 0.4615 | 13 |
| Mapping coverage | Kimi K2.6 | internal/initial | 0.3846 | 13 |
| Mapping coverage | Kimi K2.6 | internal/refined | 0.3077 | 13 |
| Mapping coverage | Kimi K2.6 | external/initial | 0.4615 | 13 |
| Mapping coverage | Kimi K2.6 | external/refined | 0.2308 | 13 |
| Mapping coverage | GPT-5.6-sol | baseline/initial | 0.1538 | 13 |
| Mapping coverage | GPT-5.6-sol | baseline/refined | 0.4615 | 13 |
| Mapping coverage | GPT-5.6-sol | internal/initial | 0.4615 | 13 |
| Mapping coverage | GPT-5.6-sol | internal/refined | 0.4615 | 13 |
| Mapping coverage | GPT-5.6-sol | external/initial | 0.4615 | 13 |
| Mapping coverage | GPT-5.6-sol | external/refined | 0.3077 | 13 |
| Mapping coverage | Claude Sonnet-5 | baseline/initial | 0.2308 | 13 |
| Mapping coverage | Claude Sonnet-5 | baseline/refined | 0.3846 | 13 |
| Mapping coverage | Claude Sonnet-5 | internal/initial | 0.2308 | 13 |
| Mapping coverage | Claude Sonnet-5 | internal/refined | 0.2308 | 13 |
| Mapping coverage | Claude Sonnet-5 | external/initial | 0.3846 | 13 |
| Mapping coverage | Claude Sonnet-5 | external/refined | 0.3846 | 13 |
| Mapping coverage | Grok-4.5 | baseline/initial | 0.3077 | 13 |
| Mapping coverage | Grok-4.5 | baseline/refined | 0.4615 | 13 |
| Mapping coverage | Grok-4.5 | internal/initial | 0.1538 | 13 |
| Mapping coverage | Grok-4.5 | internal/refined | 0.3846 | 13 |
| Mapping coverage | Grok-4.5 | external/initial | 0.3846 | 13 |
| Mapping coverage | Grok-4.5 | external/refined | 0.5385 | 13 |

**Table J7:** Bounded mapping-recovery stages.

| Metric | Model | Condition | Score | Scored/planned n (see metric) |
|---|---|---|---|---|
| Mapping availability / 78 | GPT-5.6-sol | original | 0.3846 | 78 |
| Mapping availability / 78 | GPT-5.6-sol | retry | 0.5769 | 78 |
| Mapping availability / 78 | GPT-5.6-sol | constrained | 0.7564 | 78 |
| Mapping availability / 78 | Claude Sonnet-5 | original | 0.3077 | 78 |
| Mapping availability / 78 | Claude Sonnet-5 | retry | 0.4231 | 78 |
| Mapping availability / 78 | Claude Sonnet-5 | constrained | 0.6667 | 78 |
| Mapping availability / 78 | Grok-4.5 | original | 0.3718 | 78 |
| Mapping availability / 78 | Grok-4.5 | retry | 0.4872 | 78 |
| Mapping availability / 78 | Grok-4.5 | constrained | 0.8077 | 78 |

**Table J8:**
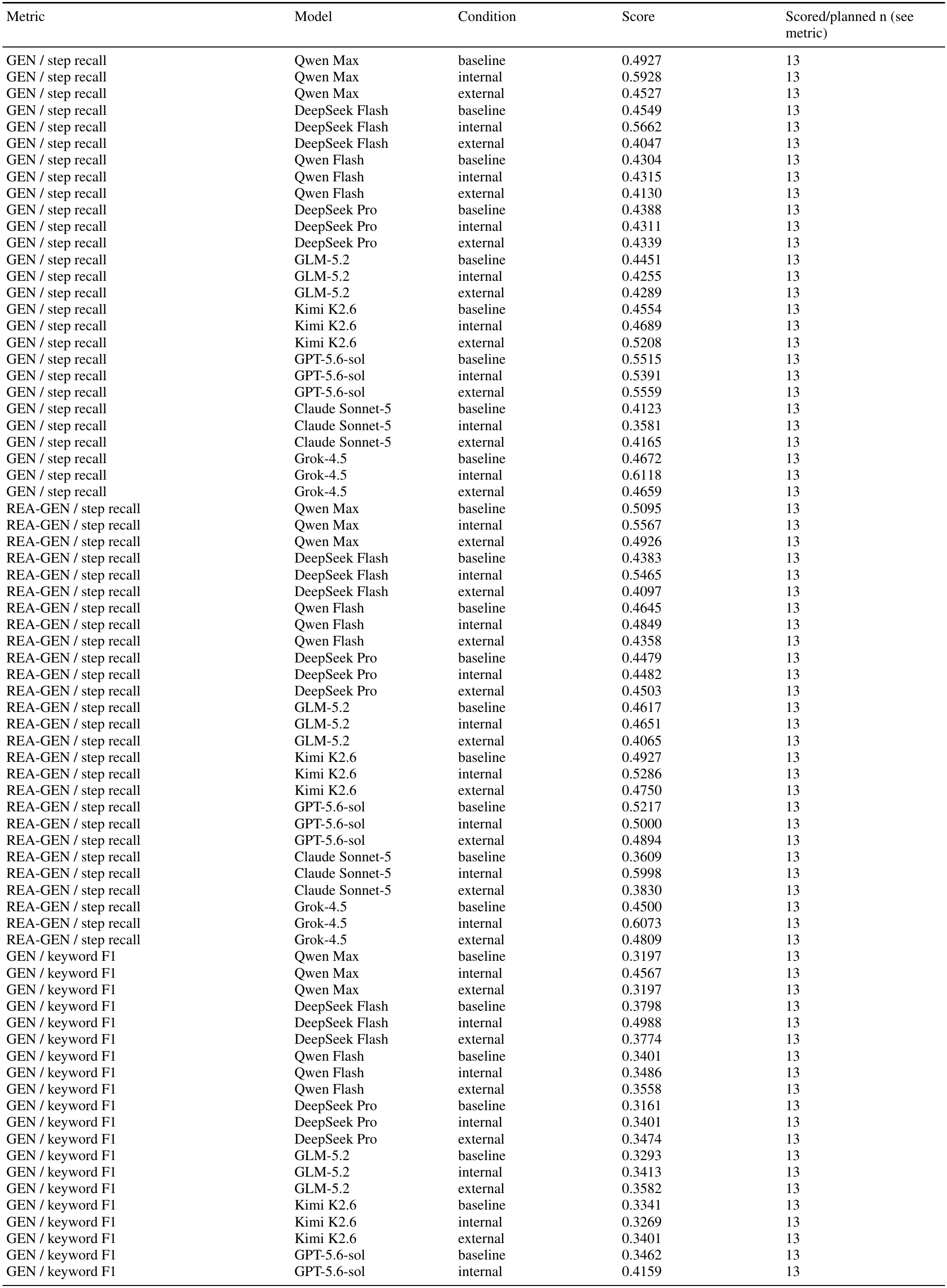
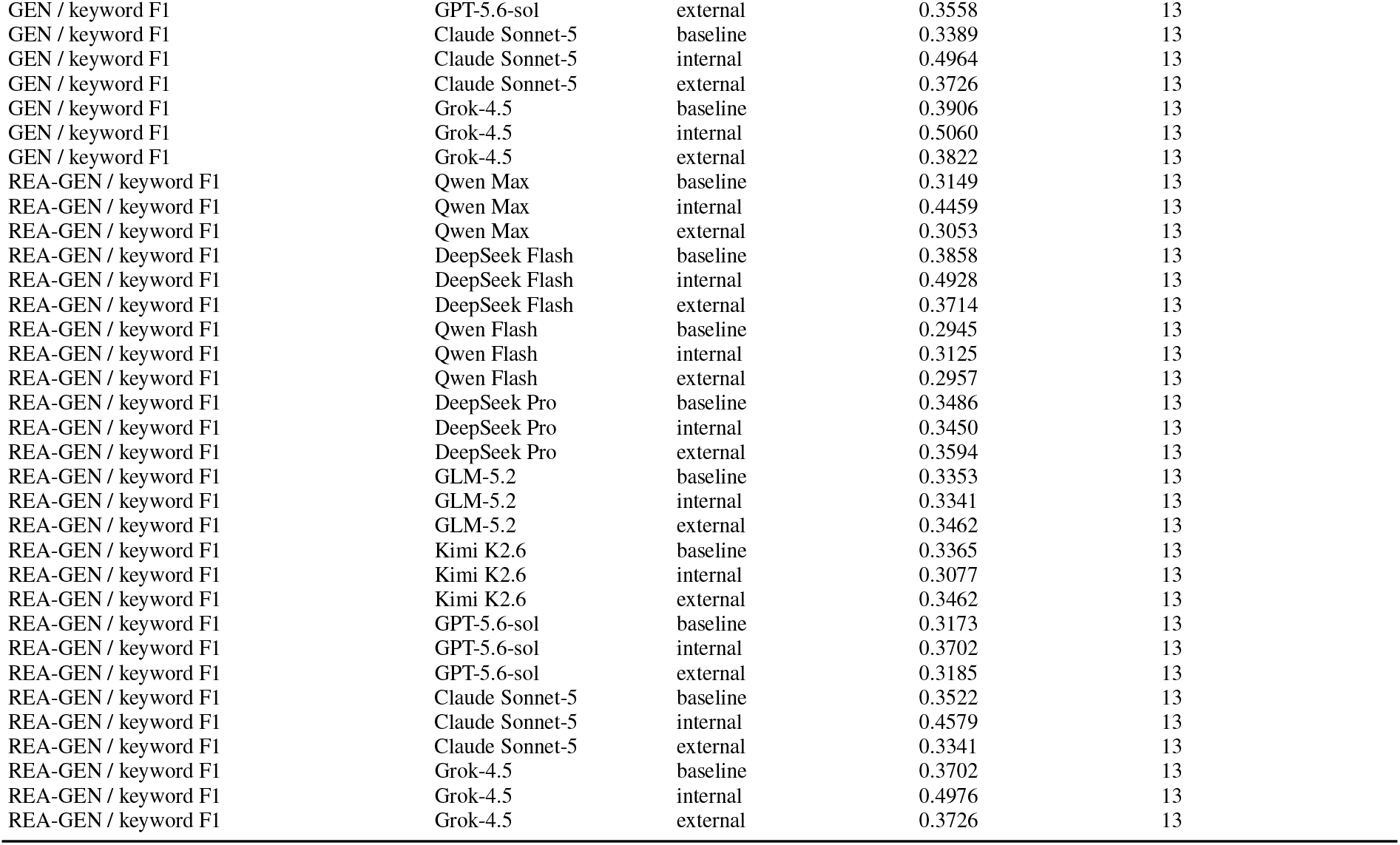
Generation metric profiles.

**Table J9:** Canonical mapping availability.

| Metric | Model | Condition | Score | Scored/planned n (see metric) |
|---|---|---|---|---|
| Mapping coverage | Qwen Max | baseline/initial | 0.4615 | 13 |
| Mapping coverage | Qwen Max | baseline/refined | 0.5385 | 13 |
| Mapping coverage | Qwen Max | internal/initial | 0.4615 | 13 |
| Mapping coverage | Qwen Max | internal/refined | 0.3846 | 13 |
| Mapping coverage | Qwen Max | external/initial | 0.3846 | 13 |
| Mapping coverage | Qwen Max | external/refined | 0.1538 | 13 |
| Mapping coverage | DeepSeek Flash | baseline/initial | 0.6923 | 13 |
| Mapping coverage | DeepSeek Flash | baseline/refined | 0.7692 | 13 |
| Mapping coverage | DeepSeek Flash | internal/initial | 0.6154 | 13 |
| Mapping coverage | DeepSeek Flash | internal/refined | 0.5385 | 13 |
| Mapping coverage | DeepSeek Flash | external/initial | 0.6154 | 13 |
| Mapping coverage | DeepSeek Flash | external/refined | 0.6154 | 13 |
| Mapping coverage | Qwen Flash | baseline/initial | 0.3077 | 13 |
| Mapping coverage | Qwen Flash | baseline/refined | 0.2308 | 13 |
| Mapping coverage | Qwen Flash | internal/initial | 0.2308 | 13 |
| Mapping coverage | Qwen Flash | internal/refined | 0.2308 | 13 |
| Mapping coverage | Qwen Flash | external/initial | 0.0769 | 13 |
| Mapping coverage | Qwen Flash | external/refined | 0.0769 | 13 |
| Mapping coverage | DeepSeek Pro | baseline/initial | 0.0769 | 13 |
| Mapping coverage | DeepSeek Pro | baseline/refined | 0.0769 | 13 |
| Mapping coverage | DeepSeek Pro | internal/initial | 0.0769 | 13 |
| Mapping coverage | DeepSeek Pro | internal/refined | 0.0769 | 13 |
| Mapping coverage | DeepSeek Pro | external/initial | 0.0769 | 13 |
| Mapping coverage | DeepSeek Pro | external/refined | 0.1538 | 13 |
| Mapping coverage | GLM-5.2 | baseline/initial | 0.3077 | 13 |
| Mapping coverage | GLM-5.2 | baseline/refined | 0.3846 | 13 |
| Mapping coverage | GLM-5.2 | internal/initial | 0.2308 | 13 |
| Mapping coverage | GLM-5.2 | internal/refined | 0.3077 | 13 |
| Mapping coverage | GLM-5.2 | external/initial | 0.2308 | 13 |
| Mapping coverage | GLM-5.2 | external/refined | 0.5385 | 13 |
| Mapping coverage | Kimi K2.6 | baseline/initial | 0.3077 | 13 |
| Mapping coverage | Kimi K2.6 | baseline/refined | 0.4615 | 13 |
| Mapping coverage | Kimi K2.6 | internal/initial | 0.3846 | 13 |
| Mapping coverage | Kimi K2.6 | internal/refined | 0.3077 | 13 |
| Mapping coverage | Kimi K2.6 | external/initial | 0.4615 | 13 |
| Mapping coverage | Kimi K2.6 | external/refined | 0.2308 | 13 |
| Mapping coverage | GPT-5.6-sol | baseline/initial | 0.1538 | 13 |
| Mapping coverage | GPT-5.6-sol | baseline/refined | 0.4615 | 13 |
| Mapping coverage | GPT-5.6-sol | internal/initial | 0.4615 | 13 |
| Mapping coverage | GPT-5.6-sol | internal/refined | 0.4615 | 13 |
| Mapping coverage | GPT-5.6-sol | external/initial | 0.4615 | 13 |
| Mapping coverage | GPT-5.6-sol | external/refined | 0.3077 | 13 |
| Mapping coverage | Claude Sonnet-5 | baseline/initial | 0.2308 | 13 |
| Mapping coverage | Claude Sonnet-5 | baseline/refined | 0.3846 | 13 |
| Mapping coverage | Claude Sonnet-5 | internal/initial | 0.2308 | 13 |
| Mapping coverage | Claude Sonnet-5 | internal/refined | 0.2308 | 13 |
| Mapping coverage | Claude Sonnet-5 | external/initial | 0.3846 | 13 |
| Mapping coverage | Claude Sonnet-5 | external/refined | 0.3846 | 13 |
| Mapping coverage | Grok-4.5 | baseline/initial | 0.3077 | 13 |
| Mapping coverage | Grok-4.5 | baseline/refined | 0.4615 | 13 |
| Mapping coverage | Grok-4.5 | internal/initial | 0.1538 | 13 |
| Mapping coverage | Grok-4.5 | internal/refined | 0.3846 | 13 |
| Mapping coverage | Grok-4.5 | external/initial | 0.3846 | 13 |
| Mapping coverage | Grok-4.5 | external/refined | 0.5385 | 13 |

